# Stable polymorphism for haploids under constant selection with recombination

**DOI:** 10.64898/2026.12.12.773564

**Authors:** Hao Shen, Marcus W. Feldman

## Abstract

It is generally believed that in haploid populations selection with constant fitnesses and recombination, cannot maintain genetic variation. This has been shown theoretically under a range of simplifying assumptions. Here the question is addressed for the standard discrete-generation model, with any number of loci and alleles, arbitrary epistasis, and an arbitrary recombination distribution, including crossover interference. It is shown that the ultimate maintenance of polymorphism depends on the number of loci and on the strength of linkage disequilibrium. For two loci, with any numbers of alleles, no polymorphic equilibrium is stable, and, when all equilibria are hyperbolic, almost every population eventually fixes a single haplotype. With three loci, we exhibit fitness regimes with realistic recombination fractions for which a stable polymorphic equilibrium exists. We also show that each of the simplifying assumptions used in earlier work—linkage equilibrium, weak selection, and, at the locus concerned, a dominating allele—guarantees the loss of variation for any number of loci. A stable polymorphism for haploids therefore requires at least three loci in strong linkage disequilibrium, with no dominating allele at the polymorphic loci.

## 1 Introduction

Genetic variation is ubiquitous in natural populations. Why it exists is one of the classical questions of population genetics (Lewontin, 1974; Bürger, 2000). Selection is generally expected to erode variation, and the usual explanations for its persistence invoke something beyond selection itself: mutation or migration to resupply variation, fitnesses that change in time or space, or selection that depends on the frequencies of the types themselves. In diploids none of these is required, and heterozygote advantage maintains variation at a single locus even when genotype fitnesses are constant; the random union of gametes makes selection on alleles effectively frequency dependent. Haploid selection excludes this mechanism, and the question of whether selection and recombination alone can maintain variation remains to be resolved (Novak and Barton, 2017). The prevailing expectation is that they cannot, and that variation in haploids must be preserved by other mechanisms (Mehta et al., 2015).

With a single locus, the expectation is easily confirmed: evolution takes the fittest allele present initially to fixation. With several loci the outcome is less clear, because recombination reshuffles alleles in every generation: a favored haplotype can be broken apart, and a disfavored one can be rebuilt from more common ones (Bürger, 2000). When the fitness effects of alleles depend on the alleles at other loci (epistasis), selection builds up statistical associations between loci (linkage disequilibrium), while recombination breaks them down. If selection is weak relative to recombination, these associations stay weak, and the population may remain close to quasi-linkage equilibrium (Kimura, 1965; Nagylaki, 1993; Neher and Shraiman, 2009). Under strong selection or tight linkage these associations may be large, and it is not obvious what the balance between selection and recombination then entails.

Variation could persist in more than one way, which raises three questions. Can a polymorphic equilibrium be locally stable, so that variation recovers after a small perturbation? Do all populations approach an equilibrium, or can they cycle, maintaining variation without settling down? Does almost every population end with a single haplotype? The answers need not be mutually exclusive. In diploid two-locus models with constant fitnesses, for example, stable cycles do occur (Akin, 1979; Hastings, 1981).

For two loci, the problem has been studied in increasing generality. Feldman (1971) characterized the equilibria of the diallelic haploid model and their stability, Rutschman (1994) analyzed its dynamics in discrete generations, while for the migration-free limit of a continent-island model in continuous time, Bank et al. (2012) noted that the internal equilibrium of this diallelic model, if it exists, is unstable. Pontz and Feldman (2020) took up the multiallelic case: they showed that an allele that is inferior on every background is lost, that unequal numbers of alleles preclude isolated internal equilibria. For more loci, results have been obtained under additional structure. Kirzhner and Lyubich (1997) proved two separate results: with additive fitnesses, variation is lost for any amount of recombination; and with pairwise distinct haplotype fitnesses and a sufficiently small total probability of recombination, almost every population fixes the fittest haplotype. Nagylaki et al. (1999) proved that populations converge to equilibria when selection is weak relative to recombination. Novak and Barton (2017) showed that for arbitrary epistasis, polymorphic equilibria are unstable if linkage equilibrium is maintained, and concluded that variation is then lost; Mehta et al. (2015) proved fixation from almost every initial state for two loci under linkage equilibrium.

In this article we ask whether a stable polymorphism is possible at all, and, if so, what it requires. The standard discrete-generation model of haploids is studied, with any number of loci and alleles, arbitrary epistasis, and an arbitrary pattern of recombination, including crossover interference. Two loci never maintain a stable polymorphism, whereas three loci can, with recombination fractions in the normal biological range. For any number of loci, variation is lost under each of the three assumptions on which earlier multilocus results rest: linkage equilibrium, weak selection, and a dominating allele. These results build on and generalize those of Novak and Barton (2017), Nagylaki et al. (1999), and Pontz and Feldman (2020).

Section 2 introduces the model. Section 3 treats two and three loci, exploring the three classical assumptions, and finally asks on which haplotype a population fixes when variation is lost. Proofs and exact stability analyses are given in the Supplementary Information, which also discusses the standard mathematical results used in the proofs and shows how they depend on one another.

## 2 Model

Consider an infinite, panmictic haploid population with discrete, nonoverlapping generations, constant haplotype fitnesses, constant recombination, and no mutation, migration, or drift.

### Haplotypes and recombination

There are *L* loci, and locus *l* carries *n*_*l*_ ≥ 2 alleles, labeled ***A***_*l*_ = {0, 1, …, *n*_*l*_ − 1}. A haplotype is *g* = (*g*_1_, …, *g*_*L*_) ∈ ***G*** = ***A***_1_ × ··· × ***A***_*L*_, a finite set of *n*_1_ ··· *n*_*L*_ haplotypes, and the population state is the vector *p* = (*p*_*g*_) of haplotype frequencies. For a set of loci *C*, write *g*_*C*_ for the restriction of *g* to *C* and 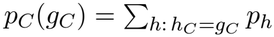 for its marginal frequency, with *p*_∅_ ≡ 1. Following Nagylaki (1993), *c*_*C*_ denotes the probability of reassociation of the genes at the loci in *C*, inherited from one parent, with the genes at the loci in its complement *C*^*c*^, inherited from the other. The decompositions {*C, C*^*c*^} and {*C*^*c*^, *C*} are identified, and the trivial decomposition { ∅, {1, …, *L*}} stands for no recombination. Recombination maps the haplotype frequencies *p* of the parents to the haplotype frequencies *R*(*p*) of their offspring. An offspring receives the loci in *C* from one parent and those in *C*^*c*^ from the other, and the two parents are drawn independently. Then the frequency of haplotype *g* among the offspring is

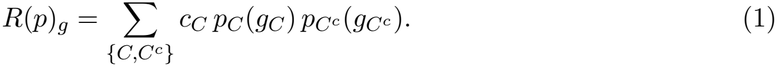

Thus *R*(*p*), like *p*, is a vector with one entry for each haplotype. Equation (1) allows for crossover interference. For two loci with recombination fraction *r*, we write *x*_*ij*_ for the frequency *p*_*g*_ of the haplotype *g* = (*i, j*) and arrange these frequencies as a matrix *P* = (*x*_*ij*_), with allele frequencies *p*_*i*_ = ∑_*j*_ *x*_*ij*_ and *q*_*j*_ = ∑_*i*_ *x*_*ij*_, as in Pontz and Feldman (2020); then *R*(*P*) is the same map with the offspring frequencies arranged as a matrix, *R*(*P*)_*ij*_ = (1 − *r*)*x*_*ij*_ + *rp*_*i*_*q*_*j*_; that is, *R*(*P*) = (1 − *r*)*P* + *rpq*^T^. For three loci in the order 1, 2, 3, let *r*_12_ and *r*_23_ be the recombination fractions for the two intervals and *d* the probability of a double crossover. The decompositions 1|23, 2|13, and 12|3 then have probabilities *r*_12_ −*d, d*, and *r*_23_ −*d*. Without interference *d* = *r*_12_*r*_23_, and 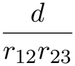 is the coefficient of coincidence.

### Selection

Viabilities (fitnesses) *w*_*g*_ *>* 0 are constant, and selection maps haplotype frequencies *y* to 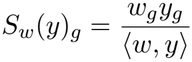, where ⟨*w, y*⟩ = ∑_*g*_ *w*_*g*_*y*_*g*_ is the mean fitness. Let *y*_*t*_ and *p*_*t*_ be the haplotype frequencies in generation *t* before and after selection. The life cycle is

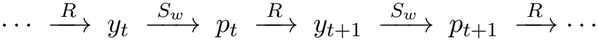

We follow *p*_*t*_, and one generation is *T* = *S*_*w*_ ∘ *R*. Much of the literature follows *y*_*t*_, which only affects where the cycle is observed. This only changes where the cycle is observed. All results hold for either convention (Supplementary Section S2). We use *p*_*t*_ because then the viabilities that enable a given state to be an equilibrium can be written down directly, which is how the Example below is constructed.

### Linkage equilibrium

Under linkage equilibrium (LE), the state is the vector of allele frequencies 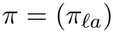, where 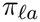 is the frequency of allele *a* ∈ ***A***_*ℓ*_ at locus *ℓ* = 1, …, *L*, and the haplotype frequencies are 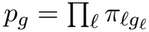. With mean fitness 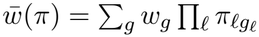 and marginal allelic fitness 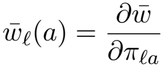, the LE dynamics (Novak and Barton, 2017) are

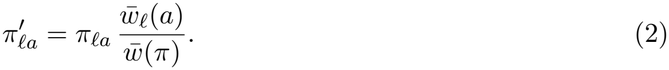

### Terminology

An equilibrium is *stable* if every population that starts close enough to it converges to it, and *unstable* if arbitrarily small perturbations can carry the population away. Stability is decided by the eigenvalues of the derivative of the generation map evaluated at the equilibrium, its *multipliers*: the equilibrium is stable if all multipliers have modulus less than one, and unstable if one has modulus greater than one. It is *hyperbolic* if no multiplier has modulus one. A *monomorphism* is a population consisting of a single haplotype. “Almost every” initial state means all initial states except a set of probability zero, and *generic* viabilities are those outside a set of probability zero specified in the Supplementary Information (Definition S10.1 for Theorem 2, Lemma S11.2 for Theorem 3). Two haplotypes are *neighbors* if they differ at exactly one locus, and *g* is a *strict local peak* if *w*_*g*_ *> w*_*h*_ for every neighbor *h*.

## 3 Results

Selection and recombination may act in opposite directions. Selection would tend to fix the fittest haplotype. Recombination leaves allele frequencies unchanged but breaks up associations between alleles, removing common haplotypes and creating more copies of rare ones. A polymorphism can be maintained only if recombination keeps supplying the haplotypes that selection removes, in a way that pulls the population back after a disturbance. Whether such a balance can be stable depends on the number of loci and on the haplotype fitnesses.

### 3.1 Two loci cannot maintain a stable polymorphism

For two loci, every recombinant is drawn from the same distribution, the product *pq*^T^ of the two allele-frequency distributions, so recombination pushes the population toward linkage equilibrium along a single direction. With two alleles per locus, the instability of the internal equilibrium is known from Feldman (1971), Rutschman (1994), and Bank et al. (2012), and Pontz and Feldman (2020) extended these analyses to several alleles. We prove the corresponding statements for any numbers of alleles and any fitnesses and establish convergence to equilibrium directly.

#### Theorem 1

(Two loci). *For two loci with any numbers of alleles, any viabilities, and any recombination fraction, the following hold*.

i. *Every population approaches the set of equilibria, and converges to a single equilibrium if the equilibria are isolated*.
ii. *No polymorphic equilibrium is stable*.
iii. *If all equilibria are hyperbolic, almost every population converges to a stable monomorphism*.

Part (i) excludes cycles and other dynamics that never settle. Mean fitness cannot serve as a measure of progress, because recombination can lower it by breaking up favorable combinations. Instead we use a quantity that combines fitness with the mutual information between the two loci (Cover and Thomas, 2006), a measure of total linkage disequilibrium for any number of alleles. This quantity, which we call the balance fitness, increases in every generation until an equilibrium is reached, without any approximation (Supplementary Section S5).

Part (ii) holds in a sharper form. Write the haplotype frequencies at an equilibrium as a matrix *P*. If the equilibrium is in linkage disequilibrium, then *P* has rank at least two, and among perturbations that introduce no new alleles, the equilibrium has exactly rank(*P*) − 1 multipliers greater than one. The rank counts the independent ways in which the alleles at the two loci are associated, and each further dimension of association gives the population one more way to leave the equilibrium. A polymorphic equilibrium in linkage equilibrium is not isolated but lies on a continuum of equilibria, so it is not stable either. The proof relates stability to the canonical correlations between the alleles at the two loci (Lancaster, 1958, Supplementary Section S6). Two loci thus behave like one: whatever the number of alleles and the epistasis, almost every population ends with a single haplotype (part (iii); Supplementary Section S7).

### 3.2 Three loci can maintain a stable polymorphism

With three loci, recombination produces offspring from several distributions at once. A crossover in the first interval combines locus 1 with loci 2–3, a crossover in the second combines loci 1–2 with locus 3, and a double crossover exchanges the middle locus. These events construct a given haplotype at different rates and from different partners, and the previous argument for two loci no longer applies. Novak and Barton (2017) found no stable polymorphism among randomly sampled equilibria with two to six loci, which suggests that such equilibria are rare. The following example shows that in fact they exist. We write a three-locus haplotype as the string of its alleles, so that 010 is *g* = (0, 1, 0) and *p*_010_ is its frequency.

**Example** (Stable polymorphism at three loci). Consider three biallelic loci with recombination fractions *r*_12_ = 0.01 and *r*_23_ = 0.27. In each of the following two cases haplotypes have positive viabilities, differing by at most a factor of 1.73, and there is a stable equilibrium at which all eight haplotypes are present:

i. no crossover interference, *d* = *r*_12_*r*_23_;
ii. crossover interference with coefficient of coincidence 0.50.

In both cases every minor-allele frequency is at least 0.15% and every haplotype frequency is at least 7 × 10^−5^. Each equilibrium remains stable under small changes in the viabilities and recombination parameters (see Table 1).

**Table 1.** Example of a stable polymorphism with three loci.

| Haplotype | 000 | 001 | 010 | 011 | 100 | 101 | 110 | 111 |
|---|---|---|---|---|---|---|---|---|
| Frequency *p*<sub>*g*</sub><sup>\*</sup> | 0.01437 | 0.00686 | 0.00089 | 0.00036 | 0.65918 | 0.31809 | 0.00007 | 0.00018 |
| Viability *w*<sub>*g*</sub> |  |  |  |  |  |  |  |  |
| (i) *d* = *r*<sub>12</sub>*r*<sub>23</sub> | 1.0004 | 0.9974 | 1.0244 | 0.9755 | 1.0000 | 1.0000 | 0.6655 | 1.1466 |
| (ii) *d* = *r*<sub>12</sub>*r*<sub>23</sub>/2 | 1.0004 | 0.9974 | 1.0245 | 0.9753 | 1.0000 | 1.0000 | 0.6651 | 1.1471 |

Together with Theorem 1, the example in Table 1 shows that three is the minimum number of loci at which selection and recombination can maintain a stable polymorphism, whatever the numbers of alleles. At a single locus the fittest allele present goes to fixation if it is unique (Supplementary Section S9).

The example in Table 1 is built by an inverse construction. We prescribe the equilibrium *p*^*^ and the recombination probabilities, and fix the viabilities at 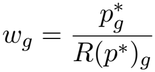. Then *S*_*w*_ (*R*(*p*\*)) = *p*\*, so *p*\* is an equilibrium. Its stability does not follow from the construction. We verify it in exact rational arithmetic, with a classical algebraic test that all multipliers have modulus less than one (Hurwitz, 1895; Jury, 1974), so the conclusion involves no rounding error (Supplementary Section S9). Table 3.2 shows the two equilibria.

The two examples of *w*_*g*_ share the same equilibrium, and the inferred viabilities differ by less than 0.1%. The viabilities are 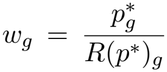, and the two examples differ only in the probability of a double crossover, which is small in both (0.0027 and 0.00135). Interference therefore changes the recombination distribution, and with it the viabilities, only slightly. Three common haplotypes, 100, 101, and 000, make up more than 99% of the population and are nearly neutral. Selection is strong on the five rare haplotypes and of both signs: 110 and 011 are selected against, and 111 and 010 are favored. In every generation, recombination among the common haplotypes produces new copies of the rare ones, and selection removes or amplifies them by exactly the amounts needed to restore the equilibrium. The rare haplotypes persist not due to their own fitness but by continual regeneration. No fitness depends on frequency; the effective frequency-dependence comes from reproduction, since the rate at which a haplotype is produced depends on the frequencies of the haplotypes that can recombine to form it. The middle locus is the least variable, with minor-allele frequency 0.15%, because no single crossover separates it from both neighbors. The equilibrium is in strong linkage disequilibrium. With three biallelic loci, linkage disequilibrium has four measures, one for each pair of loci and one for all three (e.g., Feldman et al., 1974). For each pair of loci, the linkage disequilibrium *D* can be standardized as 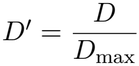, where *D*_max_ is the largest value of |*D*| that the allele frequencies allow, so that −1 ≤ *D′* ≤ 1 (Lewontin, 1964). Between loci 1 and 2, *D′* = −0.83. Allele 1 at locus 2 is rare, and 83% of its copies reside on haplotypes that carry allele 0 at locus 1, although that allele has frequency only 2.25%. The other two pairs and the three-locus measure are small (Supplementary Section S9).

In both cases, the stable polymorphism *p*\* coexists with the stable monomorphisms 010 and 111. On a two-dimensional section through *p*\*, initial populations can converge to any of these three equilibria (Figure 1). In both cases there are exactly eleven equilibria: the eight monomorphisms, *p*\*, and two polymorphic equilibria on the boundary of the haplotype simplex, each with one locus fixed (Supplementary Section S9; a computer-assisted proof in exact arithmetic). On these boundaries the model reduces to a two-locus model, so each boundary polymorphism is unstable by Theorem 1(ii); it is a saddle, with multipliers both inside and outside the unit circle.

**Figure 1:**
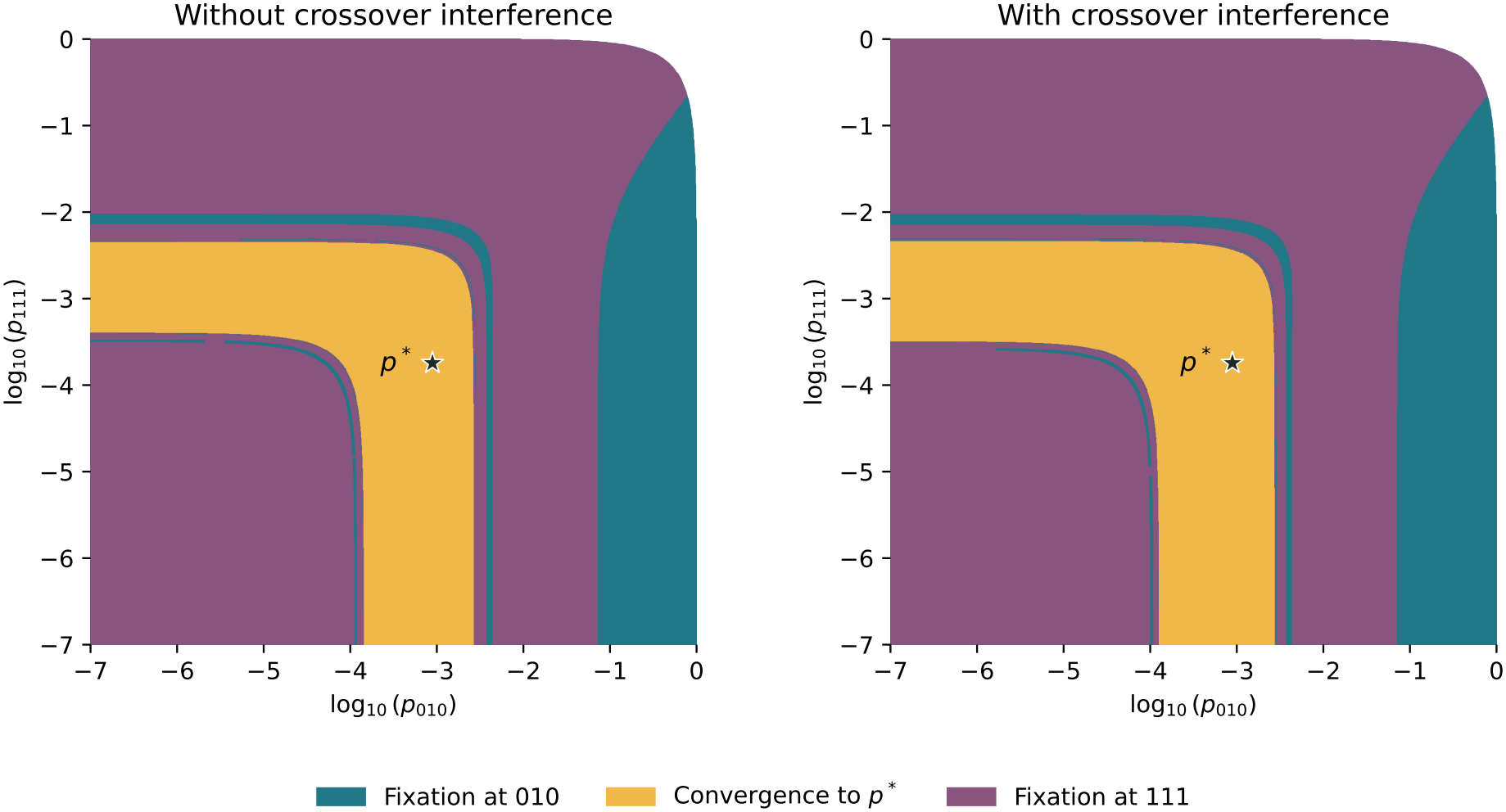
Basins of attraction on a section through the stable polymorphism of the Example. The axes show the initial frequencies *p*_010_ and *p*_111_ of haplotypes 010 and 111 on a base-10 logarithmic scale. The other six haplotypes share the remaining frequency 1 − *p*_010_ − *p*_111_ in the same proportions as at *p*\* in the Example. Each initial population was iterated with the full deterministic three-locus model. Teal and purple mark fixation of 010 and 111; gold marks convergence to *p*\* (star). The left and right panels show cases (i) and (ii). The figure is a two-dimensional section of the seven-dimensional simplex. A basin that is connected in the simplex can meet the section in several separate pieces, so separate bands of one color do not imply that a basin is disconnected.

The examples rely on three ingredients: (i) strong linkage disequilibrium among rare haplotypes, (ii) selection as strong as recombination, and (iii) fitness effects whose sign depends on the genetic background. Multilocus theory has, with good reason, focused on settings that exclude one of these ingredients, through three classical assumptions: (i) linkage equilibrium, (ii) weak selection, and (iii) a dominating allele. These are the settings in which the dynamics can be analyzed. We show that each assumption, on its own, guarantees the loss of variation for any number of loci and alleles.

### 3.3 Linkage equilibrium leads to fixation (Assumption (i))

If recombination is much stronger than selection, associations between loci decay before selection can build them up, and the population stays near linkage equilibrium. In this case Novak and Barton (2017) showed, for any number of loci and alleles and arbitrary epistasis, that mean fitness then increases and that fully polymorphic equilibria are unstable, and concluded that loci become monomorphic one after another. Mehta et al. (2015) proved fixation for almost every initial state for two loci under linkage equilibrium. Here, we make this conclusion rigorous in full generality: we treat all equilibria, including those at which some alleles are absent, and show that the populations that do not fix have probability zero.

#### Theorem 2

(Linkage equilibrium). *For any numbers of loci and alleles and generic viabilities, the LE dynamics (given by equation* (2)*) have the following properties*.

i. *Mean fitness increases in every generation until an equilibrium is reached, and every population converges to an equilibrium*.
ii. *Every equilibrium other than a monomorphism is unstable*.
iii. *Almost every population converges to a monomorphism*.

Under linkage equilibrium, mean fitness increases in every generation (Baum and Eagon, 1967), as in Fisher’s and Wright’s picture of a population climbing a fitness landscape. The population therefore settles at an equilibrium, and every equilibrium other than a monomorphism can be left in at least one direction: at such an equilibrium the multipliers within the set of alleles present sum to the number of free allele frequencies, so for generic viabilities, one of them has modulus greater than one (Supplementary Section S10).

### 3.4 Weak selection leads to fixation (Assumption (ii))

Real populations are likely to be in linkage disequilibrium, but when selection is weak relative to recombination, as expected for loci that are not tightly linked, the disequilibria are small and the population evolves near a quasi-linkage-equilibrium manifold (Nagylaki, 1993). Nagylaki et al. (1999) proved for diploids, with any number of loci and alleles and any linkage map, that such a population converges to an equilibrium. Their framework includes haploids as the case in which the fitness of a diploid zygote is the product of the fitnesses of its two haploid genomes. Building on their results, we show that the limiting equilibrium is a monomorphism for almost every initial state.

#### Theorem 3

(Weak selection). *Suppose that recombination separates every pair of loci with positive probability and transmits all loci together with positive probability, and that selection is weak: the viabilities are w*_*g*_ = 1 + *εs*_*g*_, *where the selection coefficients s* = (*s*_*g*_) *are fixed and generic and ε >* 0 *sets the strength of selection. Then, for sufficiently small ε >* 0, *the full dynamics, with linkage disequilibrium, have the following properties*.

i. *Every population converges to an equilibrium*.
ii. *Every equilibrium other than a monomorphism is unstable*.
iii. *Almost every population converges to a monomorphism*.

Part (i) is the convergence theorem of Nagylaki et al. (1999). The other parts rest on a simple observation: near quasi-linkage equilibrium, allele frequencies change slowly, as they would under linkage equilibrium, and every polymorphic equilibrium of this slow dynamic is unstable for the same reason as in Theorem 2 (Supplementary Section S11). Weak associations therefore cannot stabilize a polymorphism. How small *ε* must be depends on *s* and the recombination distribution, and the theorem does not say how weak selection must be; in the Example, selection on the rare haplotypes is as strong as recombination.

### 3.5 Dominated alleles are lost (Assumption (iii))

The third assumption concerns the form of epistasis. Pontz and Feldman (2020), adapting the notion of dominated strategies from evolutionary game theory, proved that for two loci in continuous time, an allele that is less fit than another on every genetic background is lost, and that the population converges to a single haplotype when one allele dominates all others at a locus. We generalize their result to any number of loci and alleles, any pattern of recombination, and discrete generations.

Fix a locus *l*. For a haplotype *g*, write *g*_−*l*_ for the combination of its alleles at the other loci, i.e., its *background*, and (*a, g*_−*l*_) for the haplotype that carries allele *a* at locus *l* and has this background. Allele *a dominates* allele *b* if it is fitter on every background: *w*_(*a,g*−*l*)_ *> w*_(*b,g*−*l*)_ for every *g*_−*l*_. A population *carries a on every background* if *p*_(*a,g*−*l*)_ *>* 0 for every *g*_−*l*_.

#### Theorem 4

(Dominated alleles are lost). *Let allele a dominate allele b at locus l, and let* 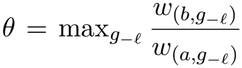, *so that θ <* 1. *For any numbers of loci and alleles, any recombination distribution, and any strength of selection, b is lost geometrically fast from every population that carries a on every background:*

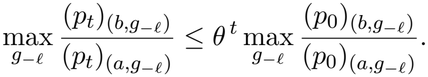

In particular, if one allele dominates all others at every locus, every population that carries these alleles on every background converges geometrically to the haplotype formed by them. Additive fitnesses, 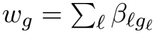, are a special case: the difference *w*_(*a,g−l*)_ − *w*_(*b,g−l*)_ = *β*_*la*_ − *β*_*lb*_ does not depend on the background *g*_−*l*_, so at each locus the allele with the largest effect, if unique, dominates all others. Therefore for such populations, the loss of variation under additive fitnesses (Kirzhner and Lyubich, 1997) follows from Theorem 4.

Unlike Theorems 2 and 3, Theorem 4 places no restriction on linkage or selection strength, and it requires no genericity: it holds for every initial state that carries *a* on every background. On every background the dominated allele is at a disadvantage, and recombination only moves alleles between backgrounds, so it cannot rescue that allele (Supplementary Section S13). For two loci, a dominating allele at one locus suffices for fixation of a single haplotype if the fittest haplotype carrying it is unique (Pontz and Feldman, 2020), because the remaining locus then behaves as a one-locus system. With more loci, the remaining loci form a smaller multilocus system, which by the example of Table 1 can maintain a stable polymorphism once three loci remain. In the example, no locus has a dominating allele.

### 3.6 Which haplotypes are fixed

When variation is lost, which haplotype is fixed? With several loci, the fitness landscape can have several peaks, as in Wright’s adaptive landscape. For two loci in continuous time, Pontz and Feldman (2020) determined which monomorphic states are stable and showed that at least one always is. We extend their analysis to any number of loci and any pattern of recombination.

#### Proposition 5

(Stability of monomorphisms). *Let g be a haplotype. For h* ≠ *g, let* ***D***(*h*) *be the set of loci at which h differs from g, and let κ*(***D***) *be the probability that recombination does not separate the loci in* ***D***. *The multipliers of the generation map at the monomorphic state g are*

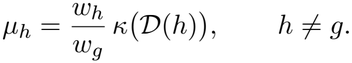

A rare haplotype *h* almost always mates with the resident *g*. Selection multiplies its frequency by 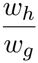, and recombination with *g* destroys *h* unless the loci in ***D***(*h*) stay together, which happens with probability *κ*(***D***(*h*)). A single mutant is never broken up, so a stable monomorphism must be a strict local peak. A multiple mutant is broken up by recombination, which therefore protects a peak against distant fitter haplotypes; under strong selection, however, a multiple mutant with 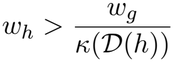 can invade even a strict local peak. In the example of Table 1, haplotypes 010 and 111 are exactly such stable monomorphisms.

Under linkage equilibrium and weak selection, this picture becomes exact. A single mutant invades if and only if it is fitter, and under weak selection a multiple mutant cannot overcome its loss by recombination, so that only single mutants matter. Under linkage equilibrium with generic viabilities, the stable monomorphisms are therefore exactly the strict local peaks of the fitness landscape, and almost every population fixes at a strict local peak whose fitness exceeds its initial mean fitness. Under weak selection, with the assumptions of Theorem 3, the stable monomorphisms are again exactly the strict local peaks of the fitness landscape, because *w*_*g*_ *> w*_*h*_ whenever *s*_*g*_ *> s*_*h*_, and almost every population fixes one of them (Supplementary Section S12). Fixation thus resembles hill climbing on the fitness landscape. Which peak is reached depends on the initial state, and is determined by the fitnesses alone only when there is a single peak; then almost every population fixes the fittest haplotype.

## 4 Discussion

A natural intuition is that, with constant fitnesses, a population climbs to a single peak of the fitness landscape. Our results confirm this intuition for two loci, and for any number of loci under each of the three classical assumptions (Sections 3.3–3.5), but show that it does not extend to three or more loci in general. A stable polymorphism requires at least three loci, linkage disequilibrium that is not negligible, selection that is not weak relative to recombination, and no dominating allele. The examples in Table 1 show that these conditions can be met with ordinary recombination, although, as we discuss below, in a rather special way.

Why are two loci special? At two loci, every recombinant is drawn from the same product distribution, so recombination pushes the population toward linkage equilibrium along a single direction, and a quantity combining fitness and association increases in every generation. At three loci, recombination draws from several distributions at once, and the examples show that this changes the dynamics, not only the method of proof. Because the two intervals in the examples recombine at very different rates, different crossover events rebuild the rare haplotypes at different rates.

The recombination parameters in the examples of Table 1 are not exceptional. A recombination fraction of 0.01 corresponds to about 1 centimorgan, and 0.27 to about 30–39 centimorgans under the Kosambi and Haldane map functions. Crossover interference is not needed: one example has none, and the other has a coefficient of coincidence of 0.50, typical of positive interference. The viabilities differ by at most a factor of 1.73, and the three common haplotypes are nearly neutral. Other features limit the biological reach. The middle locus is rare, with minor-allele frequency 0.15%, and the polymorphic equilibrium coexists with two stable monomorphisms. The slowest multipliers of the former are 1 − 2.2 × 10^−5^ in (i) and 1 − 2.9 × 10^−5^ in (ii), so perturbations last about 5 × 10^4^ generations.

Whether such equilibria survive genetic drift therefore depends on the population size. We simulated the haploid Wright–Fisher model, starting at the equilibrium (Figure 2; Supplementary Section S9). In both examples the polymorphism was kept for 3 × 10^6^ generations in all 200 replicates with *N* = 10^9^, in about 83% of replicates with *N* ≈ 5.6 × 10^8^, and in none with *N* = 10^8^. A stable polymorphism of this kind thus requires a very large population; whether natural populations of haploid organisms reach such sizes is an empirical question. Such equilibria also appear to be rare. Novak and Barton (2017) found no stable polymorphism among randomly sampled equilibria with two to six loci, and concluded that stable polymorphisms are very unlikely when selection and recombination are of comparable strength. Our own random search likewise found none; the examples were found only by targeted optimization. The conditions for stability are therefore demanding, and most combinations of fitnesses and recombination rates do not meet them. Taken together, the examples show that a stable polymorphism is possible with ordinary recombination and moderate selection; in our examples it requires finely tuned epistasis, a rare allele at the middle locus, and a very large population.

**Figure 2:**
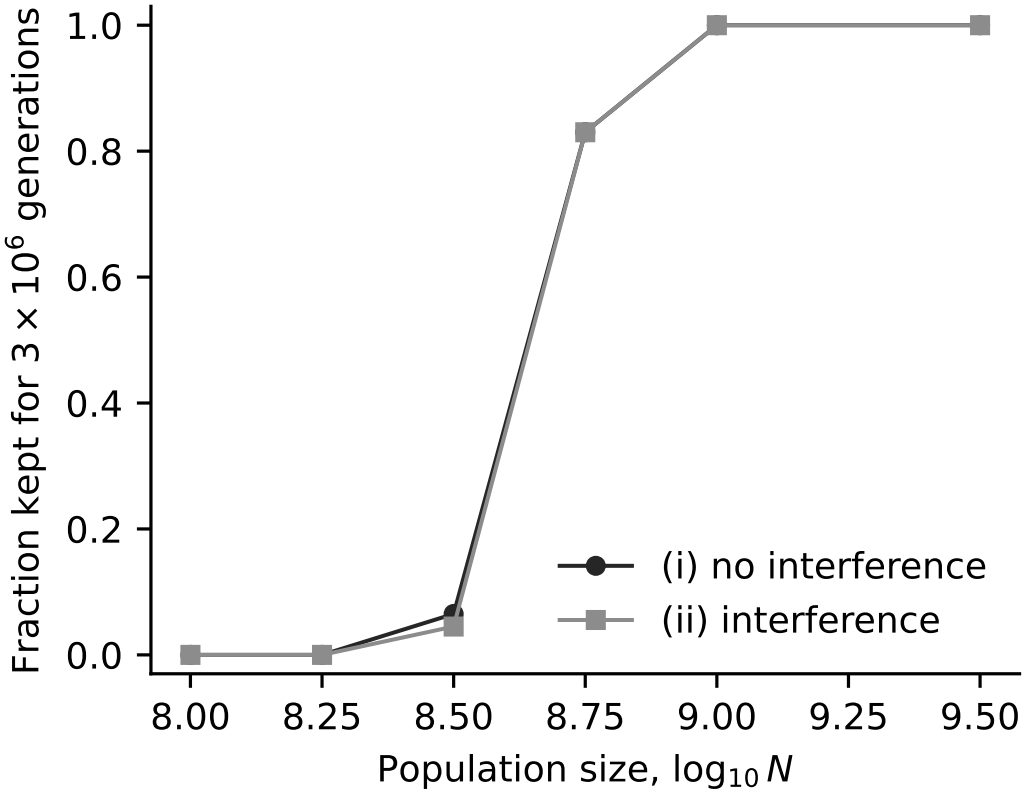
Persistence of the polymorphism of the Example under genetic drift. Fraction of 200 haploid Wright–Fisher replicates, started at the equilibrium, that remain polymorphic for 3 × 10^6^ generations, against the population size *N* (Supplementary Section S9).

Our results show that variation is lost under each of the three classical assumptions, and earlier work showed that it is also lost when linkage is very tight (Kirzhner and Lyubich, 1997). In natural populations, however, none of these limits need hold. Loci that affect fitness are not distributed evenly along the genome, and recombination rates between them vary widely. Thus linkage can lie anywhere between the loose linkage of quasi-linkage equilibrium and very tight linkage. Epistasis can also reverse the effect of an allele from one genetic background to another, so that no allele dominates. The existence of a stable polymorphism shows how complex the dynamics of haploid populations can become when selection and recombination interact. Such complexity has been known for decades in diploid two-locus models, which may have stable polymorphisms for loose and for tight linkage but not in between (Ewens, 1968), up to six simultaneously stable equilibria, with stable fixations coexisting with stable polymorphisms (Feldman and Liberman, 1979), four simultaneously stable polymorphic equilibria (Hastings, 1985), and stable cycles (Akin, 1979; Hastings, 1981).

Several questions remain open. At three or more loci, we do not know whether several stable polymorphisms can coexist, or how large the minor-allele frequencies of a stable polymorphism can be. Variation might also be maintained without an equilibrium, possibly by stable cycles in haplotype frequencies. Numerically, the equilibrium in Table 1 loses stability when *r*_23_ increases past about 0.299, as an exact computation confirms, and gives way to an attracting oscillation, but its period is about 10^4^ generations, far too long to be biologically relevant (Supplementary Section S14); whether cycles with short periods occur is unknown. When all but one or two loci carry a dominating allele, we expect variation to be lost, as at two loci, but we have not proved it; with three or more loci left, the example in Table 1 shows that variation can persist. Finally, it remains to be seen whether haplotype-dependent recombination can overturn the two-locus result, and how genetic drift affects the three-locus equilibria in finite populations.

## Data availability

All study data are included in the article and Supplementary Information. The code for the search, the exact verification, and the simulations is available upon request.

## Author contributions

H.S. and M.W.F. designed research; H.S. performed research; H.S. and M.W.F. analyzed results; H.S. and M.W.F. wrote the paper.

### Funding

This work was supported by the Novo Nordisk Foundation and the Wellcome Trust through the Ancient Environmental Genomics Initiative for Sustainability (AEGIS), and by the Center for Computational, Evolutionary and Human Genomics (CEHG) at Stanford University.

### Open access

For the purpose of open access, the authors have applied a Creative Commons Attribution (CC BY) licence to any Author Accepted Manuscript version arising from this submission.

### Use of AI tools

OpenAI Codex (GPT-Astra 6.2) and Anthropic Claude (Opus 5.5) were used for developing the proofs, searching for and verifying the parameters of the three-locus examples, running the numerical simulations and preparing the manuscript. The authors directed the work, checked the results, and take full responsibility for all mathematical claims, citations, and computational results.

