## Supplementary Information for "Stable polymorphism for haploids under constant selection with recombination"

[1]The Lundbeck Foundation GeoGenetics Centre
Globe Institute, University of Copenhagen
Copenhagen, Denmark

[2]Department of Biology, Stanford University
Stanford, California, USA

[*]Correspondence: mfeldman@stanford.edu


#### Contents



| | | |
|---|---|---|
| **S1** | **Reader's guide** | **2** |
| **S2** | **Model, notation, and vocabulary** | **4** |
| **S3** | **Mathematical tools** | **7** |
| **S4** | **Dependency graph** | **11** |
| **S5** | **Two loci: Proof of Theorem 1(i). Convergence to equilibria** | **12** |
| **S6** | **Two loci: Proof of Theorem 1(ii). There are no stable polymorphisms** | **16** |
| **S7** | **Two loci: Proof of Theorem 1(iii). Fixation occurs from almost every state** | **20** |
| **S8** | **Three loci: Proof of Proposition 5** | **21** |
| **S9** | **A stable polymorphism. Verification of Table 1's example** | **23** |
| **S10** | **Proof of Theorem 2** | **30** |
| **S11** | **Proof of Theorem 3** | **35** |
| **S12** | **Attainable haplotypes** | **43** |
| **S13** | **Proof of Theorem 4** | **45** |
| **S14** | **A long-period oscillation at three loci** | **47** |

### S1 Reader's guide

The main text states the results in biological language. This Supplement proves them. The proofs use several standard results from linear algebra, analysis, and the theory of dynamical systems. We

(a) introduce the notation and the vocabulary for the dynamics (Section S2);

(b) state every theorem from the literature that a proof relies on, in the form in which it is used, together with a reference and a list of the places where it is used (Section S3). Thus each proof can be checked without consulting the sources;

(c) show in a dependency graph which lemma is used for which result (Section S4, Figure S1);

(d) begin each proof with a paragraph that explains the idea in words, before the proof itself, which is divided into steps.

Table S1 lists where each result of the main text is proved, and on which ideas the proof rests. The three groups of results, for two loci, for three loci, and under the classical assumptions, use different methods and can be read independently.

Table S1: Where the results of the main text are proved.

| Result | Statement | Section | Main ingredients |
| --- | --- | --- | --- |
| *Two loci* | | | |
| Theorem 1(i) | Convergence to equilibria | S5 | The balance fitness, a Lyapunov function built from fitness and mutual information |
| Theorem 1(ii) | No stable polymorphism | S6 | Conditional expectations, canonical correlations, Sylvester’s law of inertia |
| Theorem 1(iii) | Fixation from almost every state | S7 | Stable manifold theorem, null sets |
| *Three loci* | | | |
| Proposition 5 | Multipliers at a monomorphism | S8 | Triangular Jacobian |
| The Example | Stable polymorphism | S9 | Exact rational certificate (Cayley transform, Routh–Hurwitz) |
| Boundary saddles | Two boundary polymorphisms, each a saddle | S9 | Reduction to two loci, Theorem 1(ii) |
| Minimum loci | Three loci are needed for stability | S9 | Theorem 1(ii), one-locus dynamics |
| *Classical assumptions* | | | |
| Theorem 2 | Fixation under linkage equilibrium | S10 | Baum–Eagon inequality, trace identity, transversality |
| Theorem 3 | Fixation under weak selection | S11 | Invariant manifold of Nagylaki et al. (1999), trace identity of Section S10, gradient structure |
| Attainable haplotypes | Stable monomorphisms are strict local peaks | S12 | Multipliers at monomorphisms, Theorems 2 and 3 |
| Theorem 4 | Dominated alleles are lost | S13 | An elementary ratio bound |
| *Numerical observation* | | | |
| Oscillation | Long-period cycle at three loci | S14 | Neimark–Sacker bifurcation |

### S2 Model, notation, and vocabulary

**Haplotypes.** We follow the notation of Nagylaki (1993) and Nagylaki et al. (1999) for multilocus models and of Pontz and Feldman (2020) for two loci. There are $L$ loci. Locus $\ell$ carries $n_\ell \geq 2$ alleles, labeled $\mathcal{A}_\ell = \{0, 1, \ldots, n_\ell - 1\}$, and the haplotypes form the finite set $\mathcal{G} = \mathcal{A}_1 \times \cdots \times \mathcal{A}_L$, with elements $g = (g_1, \ldots, g_L)$. The haplotype frequencies $p = (p_g)$, the *state* of the population, form a point of the simplex $\Delta = \{p \in \mathbb{R}^{\mathcal{G}} : p_g \geq 0,\ \sum_g p_g = 1\}$. A small change $v$ of $p$ that keeps the frequencies summing to one satisfies $\sum_g v_g = 0$; these changes form the *tangent space* $\{v : \sum_g v_g = 0\}$ of $\Delta$, and a change in $v$ is a *tangent vector*. For a set of loci $C \subseteq \{1, \ldots, L\}$, $g_C$ is the restriction of $g$ to $C$, and

$$p_C(g_C) = \sum_{h:\, h_C = g_C} p_h$$

is the frequency of the partial haplotype $g_C$, with $p_\emptyset \equiv 1$. The *support* of $p$ is the set of haplotypes with $p_g > 0$. For a set $\mathcal{S}$ of haplotypes, the *face* $\{p \in \Delta : p_g = 0 \text{ for } g \notin \mathcal{S}\}$ consists of the states supported in $\mathcal{S}$; its *relative interior* (written relint) consists of the states whose support is exactly $\mathcal{S}$. The *interior* $\operatorname{int} \Delta$ consists of the states in which every haplotype is present. The *vertex* $e_g$, the unit vector with $p_g = 1$ and all other entries zero, is the population of haplotype $g$ alone.

**Recombination.** An offspring haplotype receives the loci in a set $C$ from one parent and those in the complement $C^c$ from the other. The two parents are drawn independently from the population, so the probability that the offspring is $g$, given the decomposition $\{C, C^c\}$, is $p_C(g_C)\, p_{C^c}(g_{C^c})$. Let $c_C = c_{C^c}$ be the probability of reassociation of the genes at the loci in $C$, inherited from one parent, with the genes at the loci in $C^c$, inherited from the other (Nagylaki, 1993). The decompositions $\{C, C^c\}$ and $\{C^c, C\}$ are identified; $c_\emptyset$ is the probability that the whole haplotype comes from one parent, and these probabilities sum to one over the decompositions. Then the recombination function $R(\cdot)_g$ is defined as

$$R(p)_g = \sum_{\{C, C^c\}} c_C\, p_C(g_C)\, p_{C^c}(g_{C^c}). \tag{S1}$$

Nothing is assumed about the probabilities $c_C$, so crossover interference is allowed. For two loci there are two decompositions, $\emptyset$ with probability $1 - r$ and $\{1\}|\{2\}$ with probability $r$. For three loci in the order $1, 2, 3$ there are four: no recombination, $1|23$, $2|13$, and $12|3$. The recombination fractions are $r_{12} = c_{1|23} + c_{2|13}$ and $r_{23} = c_{12|3} + c_{2|13}$, the double-crossover probability is $d = c_{2|13}$, and the coefficient of coincidence is $\dfrac{d}{r_{12} r_{23}}$, equal to one if there is no interference. For example, at three loci the frequency of haplotype 010 among the offspring is

$$R(p)_{010} = c_\emptyset\, p_{010} + c_{1|23}\, p_{\{1\}}(0)\, p_{\{2,3\}}(10) + c_{2|13}\, p_{\{2\}}(1)\, p_{\{1,3\}}(00) + c_{12|3}\, p_{\{1,2\}}(01)\, p_{\{3\}}(0).$$

The first term is an offspring that copies one parent. In the second, the offspring takes allele 0 at locus 1 from one parent and alleles 1 and 0 at loci 2 and 3 from the other; the other terms are read in the same way. For a set $\mathcal{D}$ of loci, $\kappa(\mathcal{D})$ is the total probability of the decompositions that do not separate $\mathcal{D}$, that is, of those with $\mathcal{D} \subseteq C$ or $\mathcal{D} \subseteq C^c$. It is the probability that the alleles at the loci in $\mathcal{D}$ are transmitted together.

**Selection and the generation map.** Selection takes a state $y$ to

$$S_w(y)_g = \frac{w_g y_g}{\langle w, y \rangle},$$

where $w_g > 0$ are viabilities, namely, the relative probabilities that individuals carrying haplotype $g$ survive to reproduce. The mean fitness $\langle w, y \rangle = \sum_g w_g y_g$. The generation map is $T = S_w \circ R$, so the census is taken after selection. Censusing before selection gives $U = R \circ S_w$, which satisfies $U = S_w^{-1} \circ T \circ S_w$, where $S_w^{-1}(p)_g = \dfrac{p_g w_g^{-1}}{\sum_h p_h w_h^{-1}}$. The map $S_w$ is a smooth bijection of $\Delta$ with a smooth inverse. It maps each face of $\Delta$ to itself, and maps null sets to null sets. Corresponding equilibria of $T$ and $U$ have the same multipliers, because $DU = (DS_w)^{-1}\, DT\, DS_w$ there. Every statement below about convergence, stability, or null sets therefore holds for both conventions.

**Two loci.** For two loci we write $x_{ij}$ for the frequency $p_g$ of the haplotype $g = (i, j)$, $P = (x_{ij})$ for the matrix of haplotype frequencies, and $p_i = \sum_j x_{ij}$ and $q_j = \sum_i x_{ij}$ for the allele frequencies, the marginal frequencies $p_C$ for $C = \{1\}$ and $C = \{2\}$. The map is $T = S_w \circ R_r$ with $R_r(P) = (1 - r)P + rpq^{\mathsf{T}}$ and $0 < r < 1$. A *product state* $P = pq^{\mathsf{T}}$ is a state in linkage equilibrium.

**Linkage equilibrium.** Under the linkage-equilibrium (LE) constraint, the state is the vector of allele frequencies $\pi = (\pi_{\ell a}) \in \mathcal{P} = \prod_\ell \Delta(\mathcal{A}_\ell)$, where $\pi_{\ell a}$ is the frequency of allele $a \in \mathcal{A}_\ell$ at locus $\ell = 1, \ldots, L$, and $\Delta(\mathcal{A}_\ell)$ is the set of allele-frequency vectors at locus $\ell$. The haplotype frequencies are $\prod_\ell \pi_{\ell g_\ell}$. One generation maps $\pi$ to $\pi' = T^{\mathrm{LE}}(\pi)$, with

$$T^{\mathrm{LE}}(\pi)_{\ell a} = \pi_{\ell a} \frac{\bar{w}_\ell(a)}{\bar{w}(\pi)}, \qquad \bar{w}(\pi) = \sum_g w_g \prod_m \pi_{m g_m}, \qquad \bar{w}_\ell(a) = \frac{\partial \bar{w}}{\partial \pi_{\ell a}}, \tag{S2}$$

This is equation (2) of the main text, with $T^{\mathrm{LE}}(\pi)$ in place of $\pi'$. Here $\bar{w}_\ell(a)$ is the marginal fitness of allele $a$ at locus $\ell$, averaged over the other loci; it contains no frequency from locus $\ell$.

**Dynamical vocabulary.** Let $F$ be a smooth map of a state space $X$ ($\Delta$, a face of it, or $\mathcal{P}$) into itself.

**Orbit, equilibrium.** The orbit of $x$ is $x, F(x), F^2(x), \ldots$. An *equilibrium* (fixed point) satisfies $F(x^*) = x^*$. A set is *invariant* if $F$ maps it into itself. The *basin* of an equilibrium is the set of initial states whose orbits converge to it.

**Diffeomorphism, conjugacy.** A *diffeomorphism* is a smooth bijection with smooth inverse. $F$ is a *local diffeomorphism* near $x$ if $DF(x)$ is invertible; then, by the inverse function theorem (Fact S3.7), $F$ restricted to a neighborhood of $x$ has a smooth inverse. Two maps $F$ and $F'$ are *conjugate* if $F' = h^{-1} \circ F \circ h$ for a diffeomorphism $h$. Then $h$ maps orbits of $F'$ to orbits of $F$ and equilibria to equilibria, with the same multipliers.

**Limit set.** The $\omega$-limit set $\omega(x)$ is the set of limit points of subsequences of the orbit of $x$.

**Multipliers.** The *multipliers* of an equilibrium $x^*$ are the eigenvalues of the derivative $DF(x^*)$ on the tangent space of $X$ (for $\Delta$, the vectors with coordinates summing to zero). They are the factors by which small perturbations are multiplied per generation along the eigenvectors.

**Stability.** $x^*$ is *stable* if every orbit that starts close enough to $x^*$ stays close and converges to it (asymptotic stability). It is a *sink* if all multipliers have modulus less than one; a sink is stable (Fact S3.13). It is *unstable* if there are orbits starting arbitrarily close to $x^*$ that leave a fixed neighborhood of it. It is a *saddle* if it has multipliers both inside and outside the unit circle.

**Hyperbolic.** $x^*$ is *hyperbolic* if no multiplier has modulus one. A hyperbolic equilibrium is isolated (Fact S3.7).

**Null set, almost every, generic.** A set is *null* if it has Lebesgue measure zero, in coordinates of the state space or of the parameter space. A property holds for *almost every* initial state, or for *generic* parameters, if it fails only on a null set.

**Monomorphism, neighbors, peaks.** A *monomorphism* is a population consisting of a single haplotype, that is, a vertex $e_g$. An equilibrium is *polymorphic* if it is not a monomorphism, and a locus is polymorphic in a state if more than one of its alleles is present. Two haplotypes are *neighbors* if they differ at exactly one locus; $g$ is a *strict local peak* if $w_g > w_h$ for every neighbor $h$. For $h \neq g$, $\mathcal{D}(h)$ is the set of loci at which $h$ differs from $g$.

### S3 Mathematical tools

This section states the results from the literature that are used in the proofs found in this supplementary material. Each is standard; we give a reference and the places where it is used. Some are stated in a special form that suffices here.

#### Information theory and linear algebra

**Fact S3.1** (Gibbs' inequality; Kullback and Leibler, 1951; Cover and Thomas, 2006, Thm. 2.6.3)**.** For probability vectors $p, q$ with $q_k > 0$ whenever $p_k > 0$, the relative entropy $D(p\|q) = \sum_k p_k \log \dfrac{p_k}{q_k}$ is nonnegative, and it vanishes only if $p = q$. In particular, the mutual information of a two-locus distribution, $I(P) = D(P\|pq^{\mathsf{T}})$, is nonnegative and zero only at linkage equilibrium.

*Used in:* Section S5.

**Fact S3.2** (Self-adjoint operators and Sylvester's law of inertia)**.** (Horn and Johnson, 2013, Thm. 4.5.8). Let $\mathcal{T}$ be a finite-dimensional real inner-product space, and let $G$ and $H$ be self-adjoint operators on $\mathcal{T}$ with $G$ positive definite. Diagonalize $G$ with an orthonormal basis of eigenvectors; its eigenvalues are positive, and taking their square roots defines the self-adjoint, positive definite, invertible operator $G^{1/2}$ with $G^{1/2}G^{1/2} = G$.

(a) $GH$ is similar to the self-adjoint operator $G^{1/2}HG^{1/2}$, because

$$G^{-1/2}(GH)G^{1/2} = G^{1/2}HG^{1/2}.$$

Similar operators have the same eigenvalues, and a self-adjoint operator has real eigenvalues. Hence the eigenvalues of $GH$ are real. The same conjugation turns $I + rGH$ into $I + rG^{1/2}HG^{1/2}$, so for real $r$ its eigenvalues $1 + r\mu$, with $\mu$ the eigenvalues of $G^{1/2}HG^{1/2}$, are real too.

(b) (Sylvester) $G^{1/2}HG^{1/2}$ has the same numbers of positive, zero, and negative eigenvalues as $H$. (These three numbers are called the *inertia* of a self-adjoint operator, hence the name of the law.)

(c) If $H \succeq -I$, that is, $\langle f, Hf \rangle \geq -\langle f, f \rangle$ for all $f$, then $G^{1/2}HG^{1/2} \succeq -G$.

*Used in:* Sections S6 and S11.

**Fact S3.3** (Canonical correlations; Lancaster, 1958; Horn and Johnson, 2013, Ch. 7)**.** Let $P = (x_{ij})$ be an $n_1 \times n_2$ probability matrix with positive row sums $p_i$ and column sums $q_j$. A *function of the first allele* assigns a number $f_i$ to each row $i$, and a function of the second allele a number $\tilde{f}_j$ to each column $j$. Averages are taken under $P$: $\mathbb{E}f = \sum_i p_i f_i$, $\mathbb{E}[f\tilde{f}] = \sum_{i,j} x_{ij} f_i \tilde{f}_j$, and the conditional expectation of $f$ given the second allele is the function of the second allele

$$\mathbb{E}[f \mid \text{second allele}]_j = \frac{\sum_i x_{ij} f_i}{q_j},$$

the average of $f$ over the haplotypes that carry allele $j$; likewise with the roles of the loci exchanged. Call $f$ *centered* if $\mathbb{E}f = 0$, that is, if its average over the population is zero. Then there are $k = \mathrm{rank}(P) - 1$ centered functions $f_1, \ldots, f_k$ of the first allele and $\tilde{f}_1, \ldots, \tilde{f}_k$ of the second, each of variance one and mutually orthogonal within each family, and numbers $\rho_1 \geq \cdots \geq \rho_k > 0$, such that

$$\mathbb{E}[f_a \mid \text{second allele}] = \rho_a \tilde{f}_a, \qquad \mathbb{E}[\tilde{f}_a \mid \text{first allele}] = \rho_a f_a,$$

and every centered function of the first allele orthogonal to $f_1, \ldots, f_k$ has conditional expectation zero given the second allele, and vice versa. The $\rho_a$ are the *canonical correlations* of $P$. In words, $\rho_1$ is the largest correlation between a function of the first allele and a function of the second, attained by $f_1$ and $\tilde{f}_1$; $\rho_2$ is the largest among functions uncorrelated with $f_1$ and $\tilde{f}_1$; and so on. So the canonical correlations measure, one by one, the independent dimensions of association between the alleles at the two loci, and their number $\operatorname{rank}(P) - 1$ is zero exactly at linkage equilibrium. They are obtained from the singular value decomposition of $\operatorname{diag}(p)^{-1/2} P \operatorname{diag}(q)^{-1/2}$, whose nonzero singular values are 1 and the $\rho_a$s.

*Used in:* Lemma S6.1.

**Fact S3.4** (Continuity of eigenvalues; Horn and Johnson, 2013, Appendix D)**.**

(a) The eigenvalues of a square matrix, counted with multiplicity, depend continuously on its entries. In particular, if all eigenvalues of $A$ have modulus less than one, the same holds for all matrices close to $A$.

(b) (Adapted norm; Katok and Hasselblatt, 1995, §1.2) Let $E$ be a sum of generalized eigenspaces of a real matrix $A$ (for a pair of complex conjugate eigenvalues, the real subspace belonging to the pair). If all eigenvalues on $E$ have modulus greater than $\mu$, there is a norm on $E$ with $\|Au\| \geq \mu\|u\|$ for all $u \in E$; if all have modulus less than $\nu$, there is a norm with $\|Au\| \leq \nu\|u\|$. In the Jordan basis, such a norm is obtained by scaling the off-diagonal entries to be small.

*Used in:* (a) Sections S9 and S11; (b) Lemma S10.4.

**Fact S3.5** (Cayley transform and the Routh–Hurwitz criterion)**.** (Jury, 1974; Hurwitz, 1895), (Gantmacher, 1959, Ch. XV).

(a) If $-1$ is not an eigenvalue of $B$, the matrix $M = (B - I)(B + I)^{-1}$ has the eigenvalues $\dfrac{\mu - 1}{\mu + 1}$, for the eigenvalues $\mu$ of $B$. Since

$$\operatorname{Re} \frac{\mu - 1}{\mu + 1} = \frac{|\mu|^2 - 1}{|\mu + 1|^2},$$

all eigenvalues of $B$ have modulus less than one if and only if all eigenvalues of $M$ have negative real part.

(b) A real polynomial $\lambda^n + a_1 \lambda^{n-1} + \cdots + a_n$ has all its roots in the open left half-plane if and only if the Hurwitz determinants $\Delta_1, \ldots, \Delta_n$, the leading principal minors of the Hurwitz matrix $(a_{2j-i})_{i,j=1}^n$, with $a_0 = 1$ and $a_k = 0$ for $k < 0$ or $k > n$, are all positive.

*Used in:* Section S9.

**Fact S3.6** (Resultants; Cox et al., 2015, Ch. 3, §6)**.** The resultant of two polynomials is a polynomial in their coefficients. If the two polynomials have a common complex root, their resultant vanishes.

*Used in:* Section S9.

#### Analysis and measure

**Fact S3.7** (Implicit and inverse function theorems; Rudin, 1976, Thms. 9.24 and 9.28)**.** Let $F(x, y)$ be continuously differentiable, with values in $\mathbb{R}^n$ and $x \in \mathbb{R}^n$. If $F(x_0, y_0) = 0$ and the derivative $D_x F(x_0, y_0)$ is invertible, then near $(x_0, y_0)$ the solutions of $F(x, y) = 0$ form the graph of a continuously differentiable function $x(y)$. Applied to $F(x, y) = f_y(x) - x$ for a family of maps $f_y$: a fixed point without multiplier equal to one is isolated, and it persists, moving smoothly, under small changes of the parameters. Applied to $F(x, y) = f(x) - y$, it gives the inverse function theorem: a continuously differentiable map $f$ with invertible derivative at a point has a continuously differentiable inverse near that point.

*Used in:* Sections S2, S5, S7, and S9–S11.

**Fact S3.8** (Null sets)**.** (Evans and Gariepy, 2015, Ch. 2–3), (Folland, 1999, Thm. 2.37), (Mityagin, 2020).

(a) A countable union of null sets is null.

(b) A locally Lipschitz map between open subsets of $\mathbb{R}^n$ (one with $|f(x) - f(y)| \leq K|x - y|$ near each point, for some constant $K$, as every continuously differentiable map is) maps null sets to null sets. Consequently, if $f$ is continuously differentiable with invertible derivative outside a null set $Z$, then $f^{-1}(N)$ is null for every null set $N$: off $Z$, $f$ is covered by countably many pieces on which it has a Lipschitz inverse.

(c) The graph of a Lipschitz map from a subset of a subspace of dimension $k < n$ into its complement is null in $\mathbb{R}^n$.

(d) (Fubini) A measurable set is null if its sections $\{x : (x, y) \in N\}$ are null for almost every $y$.

(e) The zero set of a real-analytic function (one given near each point by a convergent power series), in particular of a polynomial, that does not vanish identically on a connected open set is null.

*Used in:* Sections S7, S9, S10, and S11.

**Fact S3.9** (Parametric transversality; Guillemin and Pollack, 1974, Ch. 2, §3)**.** Let $\Psi(x, t) \in \mathbb{R}^n$ be smooth in $(x, t)$, for $x$ in an open subset of $\mathbb{R}^n$ and a parameter $t$ in an open subset of $\mathbb{R}^k$. If the derivative of $\Psi$ with respect to $t$ alone is surjective at every zero of $\Psi$, then for almost every $t$ the zeros of $\Psi(\cdot, t)$ are *regular*: the derivative $D_x\Psi$ is invertible there. Regular zeros are isolated.

*Used in:* Lemma S10.2.

**Fact S3.10** (Semialgebraic sets; Bochnak et al., 1998, Ch. 2)**.** A set defined by finitely many polynomial equations and inequalities has finitely many connected components. In particular, if all its points are isolated, it is finite.

*Used in:* Lemma S10.2.

**Fact S3.11** (Baum–Eagon inequality; Baum and Eagon, 1967)**.** For each locus $\ell = 1, \ldots, L$, let $\mathcal{A}_\ell$ be its set of alleles and $\pi_\ell = (\pi_{\ell a})_{a \in \mathcal{A}_\ell}$ a vector of allele frequencies, that is, $\pi_{\ell a} \geq 0$ and $\sum_a \pi_{\ell a} = 1$. The set of such vectors is the simplex $\Delta(\mathcal{A}_\ell)$, and $\pi = (\pi_1, \ldots, \pi_L)$ ranges over $\mathcal{P} = \Delta(\mathcal{A}_1) \times \cdots \times \Delta(\mathcal{A}_L)$. Let $Q$ be a polynomial in the variables $\pi_{\ell a}$ with nonnegative coefficients that is homogeneous, that is, all its terms have the same total degree, and define the map

$$\mathcal{B}_Q(\pi)_{\ell a} = \frac{\pi_{\ell a} \dfrac{\partial Q}{\partial \pi_{\ell a}}}{\sum_b \pi_{\ell b} \dfrac{\partial Q}{\partial \pi_{\ell b}}}.$$

At every $\pi \in \mathcal{P}$ where all the denominators are positive, $Q(\mathcal{B}_Q(\pi)) > Q(\pi)$ unless $\mathcal{B}_Q(\pi) = \pi$.

We apply this to the mean fitness $Q = \bar{w}$ in equation (S2). Each of its terms contains exactly one factor $\pi_{\ell a}$ for each locus, so it is homogeneous, and every denominator is $\sum_b \pi_{\ell b}\bar{w}_\ell(b) = \bar{w} > 0$. Hence for $Q = \bar{w}$ the map $\mathcal{B}_Q$ is the map $T^{\mathrm{LE}}$ of equation (S2) (Novak and Barton, 2017, App. B).

*Used in:* Sections S10 and S12.

#### Dynamical systems

**Fact S3.12** (Limit sets; LaSalle, 1976)**.** Let $F$ be a continuous map of a compact set $X$ into itself. Recall that the $\omega$-limit set of $x \in X$ is $\omega(x) = \{y : F^{t_k}(x) \to y \text{ for some } t_k \to \infty\}$, the set of limits of subsequences of the orbit of $x$ (Section S2). For every $x$, $\omega(x)$ is nonempty and compact, the distance from $F^t(x)$ to $\omega(x)$ tends to zero, and $F(\omega(x)) = \omega(x)$. If $V$ is continuous and $V(F(y)) \geq V(y)$ for all $y$, then $V$ is constant on $\omega(x)$.

*Used in:* Sections S5 and S10.

**Fact S3.13** (Linearized stability; Elaydi, 2005, Cor. 4.34 and Thm. 4.38)**.** Let $x^*$ be a fixed point of a continuously differentiable map. If all multipliers have modulus less than one, $x^*$ is stable, and nearby orbits converge to it geometrically. If some multiplier has modulus greater than one, $x^*$ is unstable.

*Used in:* Sections S6, S9, S10, S11, and S12.

**Fact S3.14** (Stable manifold theorem; Hirsch et al., 1977; Shub, 1987, Ch. 5)**.** Let $x^*$ be a hyperbolic fixed point of a map that is a local diffeomorphism near $x^*$, and suppose some multiplier has modulus greater than one. Then there is a neighborhood $\mathcal{O}(x^*)$ of $x^*$ such that the set of points whose forward orbits stay in $\mathcal{O}(x^*)$ is contained in a smooth surface (an embedded disk) of dimension smaller than that of the state space. In particular this set is null. (Lemma S10.4 gives a version that requires neither hyperbolicity nor invertibility.)

*Used in:* Section S7.

**Fact S3.15** (Persistence of normally hyperbolic invariant manifolds; Fenichel, 1971; Hirsch et al., 1977)**.** Let a smooth family of maps $F_\varepsilon$ have, at $\varepsilon = 0$, a compact invariant manifold $M_0$ that consists of fixed points and attracts nearby points geometrically in the transverse directions. Then for small $\varepsilon$ there is a nearby invariant manifold $M_\varepsilon$, depending smoothly on $\varepsilon$, that attracts nearby points geometrically. The precise statement used, for the haplotype dynamics near the Wright manifold, is Proposition S11.3, due to Nagylaki et al. (1999).

*Used in:* Section S11.

**Fact S3.16** (Neimark–Sacker bifurcation; Kuznetsov, 2004, Thm. 4.6 and Sect. 5.4)**.** Let $x^*(\alpha)$ be a fixed point of a smooth one-parameter family of maps, with a simple pair of multipliers $e^{\pm i\theta}$ at $\alpha = \alpha^*$, all other multipliers strictly inside the unit circle, $e^{ik\theta} \neq 1$ for $k = 1, \ldots, 4$, and the pair crossing the unit circle with nonzero speed. If the first Lyapunov coefficient $l_1$ is negative, then on the side where $x^*$ is unstable an attracting invariant closed curve surrounds $x^*$, with amplitude proportional to the square root of the distance from $\alpha^*$.

*Used in:* Section S14 only.

### S4 Dependency graph

Figure S1 shows which statements and facts each proof uses.

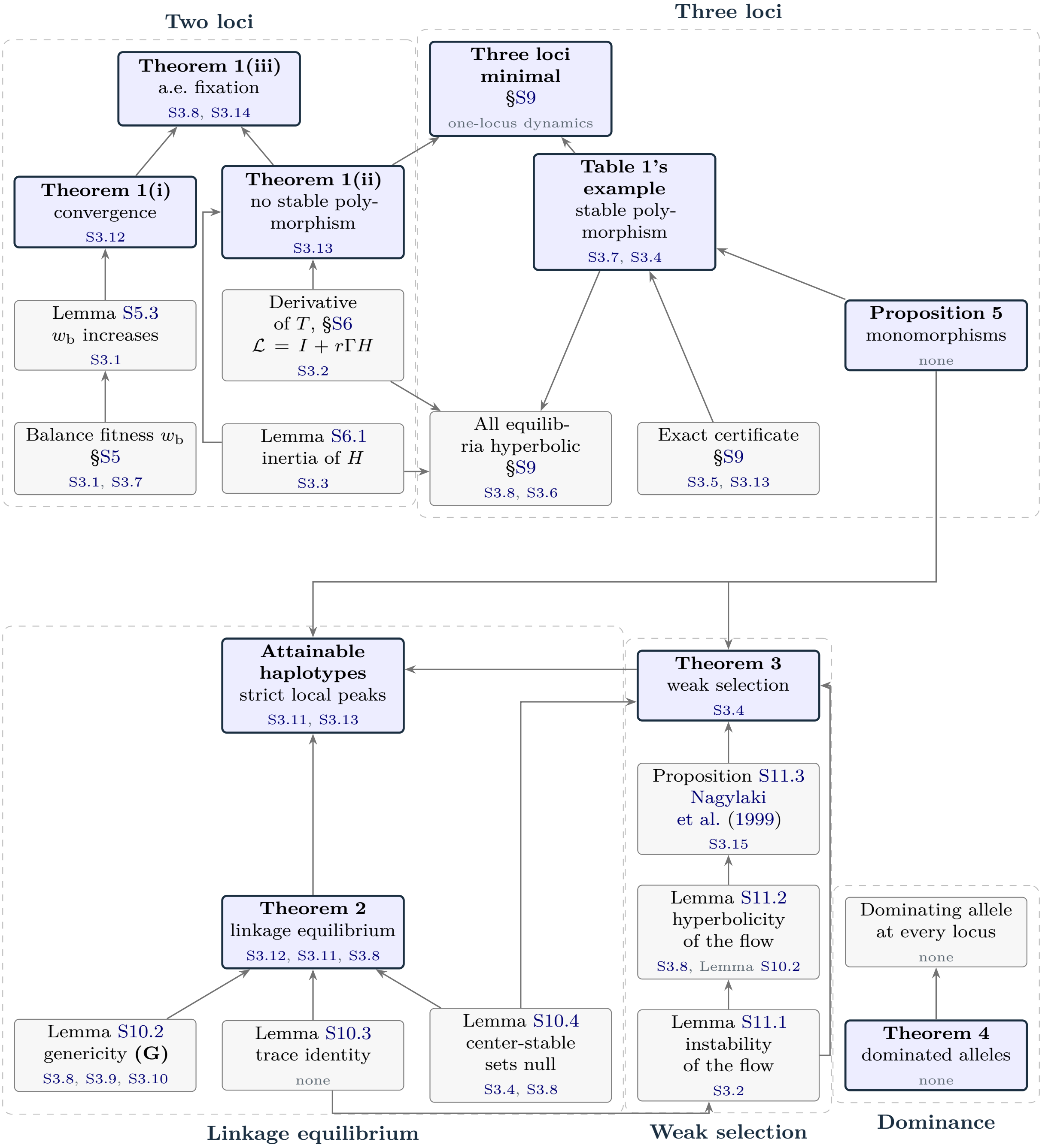


Figure S1: **Dependency graph of the proofs.** Thick boxes are results of the main text; thin boxes are statements of this Supplement. An arrow from $X$ to $Y$ means that the proof of $Y$ uses $X$. The grey line in each box lists the facts of Section S3 that its own proof uses (“S3.$k$” refers to Fact S3.$k$); for Lemma S11.2 it also names Lemma S10.2. Lemma S10.4 is used both for Theorem 2 and for Theorem 3. The box “All equilibria hyperbolic” uses the example of Table 1 and is not needed for it. Proposition 5 is used for this example only to identify the stable monomorphisms that coexist with the polymorphism, and for Theorem 3 only to show that the derivative of the map is not everywhere singular.

### S5 Two loci: Proof of Theorem 1(i). Convergence to equilibria

**Idea.** To prove convergence at two loci we need a quantity that increases in every generation, a Lyapunov function. Mean fitness does not work, because recombination can lower it by breaking up favorable combinations. This section defines the *balance fitness* $w_{\mathrm{b}}$, which combines fitness with the mutual information between the two loci, a measure of linkage disequilibrium for any number of alleles. We show that $w_{\mathrm{b}}$ increases strictly in every generation unless the population is at equilibrium (Lemma S5.3). Since $w_{\mathrm{b}}$ is bounded, it converges, and every limit point of the orbit must be a state at which it does not increase, that is, an equilibrium. The construction uses the exact map, without any weak-selection or small-recombination approximation.

**Mutual information.** As in Section S2, $P = (x_{ij})$ is the matrix of haplotype frequencies, with rows indexed by the allele $i$ at the first locus and columns by the allele $j$ at the second. Its row and column sums are the allele frequencies, $p_i = \sum_j x_{ij}$ at the first locus and $q_j = \sum_i x_{ij}$ at the second; we write $p = (p_i)$ and $q = (q_j)$ for these vectors. The mutual information of $P$ is

$$I(P) = \sum_{i,j} x_{ij} \log \frac{x_{ij}}{p_i q_j} = \sum_{i,j} x_{ij} \log x_{ij} - \sum_i p_i \log p_i - \sum_j q_j \log q_j, \tag{S3}$$

with $0 \log 0 = 0$. It is the relative entropy of $P$ with respect to the product of its marginals, so by Fact S3.1 it is nonnegative and vanishes exactly at linkage equilibrium. It is continuous on the closed simplex (Cover and Thomas, 2006, Ch. 2).

**Equilibrium as a balance.** The generation map $T = S_w \circ R_r$ (Section S2) takes the haplotype frequencies of one generation to those of the next: recombination gives $(1-r)x_{ij} + r p_i q_j$, and selection multiplies by $w_{ij}$ and divides by the mean fitness $\bar{w} = \sum_{i,j} w_{ij}[(1-r)x_{ij} + r p_i q_j]$. The haplotype frequencies $x'_{ij}$ of the next generation, forming the matrix $P' = TP$, are therefore

$$x'_{ij} = \frac{w_{ij}[(1-r)x_{ij} + r p_i q_j]}{\bar{w}}.$$

Haplotype $ij$ keeps its frequency, $x'_{ij} = x_{ij}$, if $w_{ij}[(1-r)x_{ij} + r p_i q_j] = \bar{w} x_{ij}$. Dividing by $w_{ij}$ and moving $(1-r)x_{ij}$ to the right, this condition reads

$$r p_i q_j = x_{ij} \Big[ \frac{\bar{w}}{w_{ij}} - (1-r) \Big]. \tag{S4}$$

The left side is what recombination supplies: new copies of $ij$ assembled from an $i$ and a $j$. The right side is what is required: selection multiplies the frequency by $\frac{w_{ij}}{\bar{w}}$, so the frequency stays $x_{ij}$ only if it is $x_{ij} \frac{\bar{w}}{w_{ij}}$ before selection; the copies that pass through without recombination contribute $(1-r)x_{ij}$, and recombination must supply the rest.

**Definition S5.1** (Balance fitness)**.** Let $w_{\max} = \max_{i,j} w_{ij}$. For $P$ with all $x_{ij} > 0$, the *balance fitness* $w_{\mathrm{b}} = w_{\mathrm{b}}(P) > (1-r) w_{\max}$ is the value at which the logarithm of supply over requirement is zero on average, that is, it satisfies

$$\Phi(w_{\mathrm{b}}, P) = \sum_{i,j} x_{ij} \log \frac{r p_i q_j}{x_{ij} \Big[ \dfrac{w_{\mathrm{b}}}{w_{ij}} - (1-r) \Big]} = 0. \tag{S5}$$

At an equilibrium every term of the sum vanishes for $w_{\mathrm{b}} = \bar{w}$, by equation (S4), so the balance fitness equals the mean fitness, $w_{\mathrm{b}}(P) = \bar{w}$. Away from equilibrium the two differ.

Now we evaluate $\Phi(\chi, P)$ at values $\chi > (1-r)w_{\max}$ to prove that $w_{\mathrm{b}}$ is well defined. We first split the logarithm and use the definition of $I$ in equation (S3):

$$\Phi(\chi, P) = -I(P) + \sum_{i,j} x_{ij} \log \frac{r}{\dfrac{\chi}{w_{ij}} - (1-r)}. \tag{S6}$$

This form also makes sense when some $x_{ij} = 0$, and we use it to define $\Phi$ on the whole simplex.

**Lemma S5.2** (The balance fitness is well defined)**.** For every $P$ with all $x_{ij} > 0$, the equation $\Phi(\chi, P) = 0$ has exactly one solution $\chi = w_{\mathrm{b}}(P)$, with $(1-r)w_{\max} < w_{\mathrm{b}}(P) \leq w_{\max}$, and $w_{\mathrm{b}}$ is smooth.

*Proof.* In equation (S6), each denominator increases with $\chi$, so $\Phi$ is strictly decreasing in $\chi$:

$$\frac{\partial \Phi}{\partial \chi} = -\sum_{i,j} \frac{x_{ij}}{\chi - (1-r)w_{ij}} < 0.$$

As $\chi \downarrow (1-r)w_{\max}$, the denominator of a fittest haplotype tends to zero, so $\Phi \to +\infty$. At $\chi = w_{\max}$, every denominator is at least $r$, so $\Phi \leq -I(P) \leq 0$. Hence there is exactly one zero in $((1-r)w_{\max}, w_{\max}]$. Since the derivative is nonzero, the zero is smooth in $P$ by the implicit function theorem (Fact S3.7). $\square$

##### Step 1: Monotonicity.

**Lemma S5.3** (Strict monotonicity)**.** For every $P$ with all $x_{ij} > 0$, $w_{\mathrm{b}}(P') \geq w_{\mathrm{b}}(P)$, with equality if and only if $P' = P$.

*Proof.* Let $u_{ij}$ be the logarithm of supply over requirement for haplotype $ij$, that is,

$$u_{ij} = \log \frac{r p_i q_j}{x_{ij}\left[\dfrac{w_{\mathrm{b}}(P)}{w_{ij}} - (1-r)\right]}.$$

By equation (S5), $\sum_{i,j} x_{ij} u_{ij} = \Phi(w_{\mathrm{b}}(P), P) = 0$. Put

$$\theta_{ij} = \frac{(1-r)w_{ij}}{w_{\mathrm{b}}(P)}, \qquad \xi_{ij} = \theta_{ij} + (1-\theta_{ij})e^{u_{ij}}, \qquad \bar{\xi} = \sum_{i,j} x_{ij}\xi_{ij}. \tag{S7}$$

Since $w_{\mathrm{b}}(P) > (1-r)w_{\max} \geq (1-r)w_{ij}$, we have $0 < \theta_{ij} < 1$.

*(a) The next generation in these variables.* The numerator of $x'_{ij}$ is $w_{ij}[(1-r)x_{ij} + r p_i q_j]$, the sum of a part without and a part with recombination. We rewrite each part. For the part without recombination, the definition of $\theta_{ij}$ gives

$$w_{ij}(1-r)x_{ij} = w_{\mathrm{b}}(P)\, x_{ij}\, \theta_{ij}.$$

For the part with recombination, the requirement factor in $u_{ij}$ is

$$\frac{w_{\mathrm{b}}(P)}{w_{ij}} - (1-r) = \frac{w_{\mathrm{b}}(P)}{w_{ij}}(1-\theta_{ij}),$$

so the definition of $u_{ij}$ reads $e^{u_{ij}} = \dfrac{w_{ij} r p_i q_j}{w_{\mathrm{b}}(P)\, x_{ij}(1-\theta_{ij})}$, that is,

$$w_{ij} r p_i q_j = w_{\mathrm{b}}(P)\, x_{ij}(1-\theta_{ij})e^{u_{ij}}.$$

Adding the two parts and using the definition of $\xi_{ij}$,

$$w_{ij}[(1-r)x_{ij} + rp_iq_j] = w_{\mathrm{b}}(P)\,x_{ij}[\theta_{ij} + (1-\theta_{ij})e^{u_{ij}}] = w_{\mathrm{b}}(P)\,x_{ij}\xi_{ij}.$$

The left side is $\bar{w}\,x'_{ij}$. Summing over $i, j$ gives $\bar{w} = w_{\mathrm{b}}(P)\,\bar{\xi}$, so

$$x'_{ij} = \frac{x_{ij}\xi_{ij}}{\bar{\xi}}.$$

Each $\xi_{ij}$ is a weighted mean of 1 and $e^{u_{ij}}$, with weights $\theta_{ij}$ and $1 - \theta_{ij}$, so it lies between them.

*(b) An identity for* $\Phi(w_{\mathrm{b}}(P), P')$. Let $p' = (p'_i)$ and $q' = (q'_j)$ be the allele frequencies of $P'$, defined from $P'$ as $p$ and $q$ are from $P$. By the definitions of $\Phi$ and of $u_{ij}$ in equation (S5), the terms with $r$ and $w_{ij}$ cancel in the difference

$$\begin{aligned}
\Phi(w_{\mathrm{b}}(P), P') - \sum_{i,j} x'_{ij}u_{ij} &= \sum_{i,j} x'_{ij} \log \frac{p'_i q'_j}{x'_{ij}} - \sum_{i,j} x'_{ij} \log \frac{p_i q_j}{x_{ij}} \\
&= \sum_{i,j} x'_{ij} \log \frac{p'_i}{p_i} + \sum_{i,j} x'_{ij} \log \frac{q'_j}{q_j} - \sum_{i,j} x'_{ij} \log \frac{x'_{ij}}{x_{ij}}.
\end{aligned}$$

Summing $x'_{ij}$ over $j$ gives $p'_i$, and over $i$ gives $q'_j$, so with the relative entropy $D$ of Fact S3.1,

$$\Phi(w_{\mathrm{b}}(P), P') = \sum_{i,j} x'_{ij}u_{ij} - D(P' \| P) + D(p' \| p) + D(q' \| q). \tag{S8}$$

*(c) Substitution.* Insert $x'_{ij} = \dfrac{x_{ij}\xi_{ij}}{\bar{\xi}}$ into equation (S8) and multiply by $\bar{\xi}$. Since $\log \dfrac{x'_{ij}}{x_{ij}} = \log \xi_{ij} - \log \bar{\xi}$ and $\sum_{i,j} x_{ij}\xi_{ij} = \bar{\xi}$,

$$\bar{\xi}\,\Phi(w_{\mathrm{b}}(P), P') = \sum_{i,j} x_{ij}\xi_{ij}u_{ij} - \sum_{i,j} x_{ij}\xi_{ij} \log \xi_{ij} + \bar{\xi} \log \bar{\xi} + \bar{\xi}\{D(p' \| p) + D(q' \| q)\}.$$

Because $\sum_{i,j} x_{ij} = 1$, $\sum_{i,j} x_{ij}\xi_{ij} = \bar{\xi}$, and $\sum_{i,j} x_{ij}u_{ij} = \Phi(w_{\mathrm{b}}(P), P) = 0$, we have $\sum_{i,j} x_{ij}(\xi_{ij} - 1 - u_{ij}) - (\bar{\xi} - 1) = 0$. Adding this zero to the right side of the previous display and collecting the terms of each $x_{ij}$,

$$\begin{aligned}
\bar{\xi}\,\Phi(w_{\mathrm{b}}(P), P') = {} & \sum_{i,j} x_{ij}\{\xi_{ij}(u_{ij} - \log \xi_{ij}) + \xi_{ij} - 1 - u_{ij}\} \\
& + (\bar{\xi} \log \bar{\xi} - \bar{\xi} + 1) + \bar{\xi}\{D(p' \| p) + D(q' \| q)\}.
\end{aligned} \tag{S9}$$

*(d) Each term is nonnegative.* The last term is nonnegative by Fact S3.1, and $\bar{\xi} \log \bar{\xi} - \bar{\xi} + 1 \geq 0$ for $\bar{\xi} > 0$ (its minimum, at $\bar{\xi} = 1$, is zero). For the first, dropping the index $ij$ and expanding the right side,

$$\xi(u - \log \xi) + \xi - 1 - u = (\xi - 1)(u - \log \xi) + (\xi - 1 - \log \xi).$$

Since $\xi$ lies between 1 and $e^u$, the factors $\xi - 1$ and $u - \log \xi$ have the same sign (both positive if $u > 0$, both negative if $u < 0$), so the product is nonnegative; and $\xi - 1 - \log \xi \geq 0$, with equality only if $\xi = 1$. Because $0 < \theta < 1$, $\xi = \theta + (1 - \theta)e^u = 1$ only if $u = 0$.

*(e) The balance fitness increases.* Hence $\Phi(w_{\mathrm{b}}(P), P') \geq 0$, with equality only if every $u_{ij} = 0$, in which case $\xi_{ij} = \bar{\xi} = 1$ and $x'_{ij} = x_{ij}$, that is, $P' = P$. If $P' \neq P$, then $\Phi(w_{\mathrm{b}}(P), P') > 0$, and because $\Phi(\cdot, P')$ is strictly decreasing, its zero $w_{\mathrm{b}}(P')$ is larger than $w_{\mathrm{b}}(P)$. $\square$

**Step 2: Every limit point is an equilibrium.** The generation map $T$ (Section S2) takes a state $P$ to its next generation $TP$. Let $P_0$ be any initial state, and let $P_t$ be the state in generation $t$, so $P_{t+1} = TP_t$. Alleles absent from $P_0$ stay absent, so without loss of generality we assume that every allele is present in $P_0$. Then, since $r > 0$, the recombination term $rp_iq_j$ makes every entry of $P_1$ positive, and Lemma S5.3 applies to every $P_t$ with $t \geq 1$. By Lemma S5.3, $w_{\mathrm{b}}(P_t)$ increases for $t \geq 1$, and it is bounded by $w_{\max}$, so it converges to a limit $w_\infty$ with $w_\infty \geq w_{\mathrm{b}}(P_1) > (1 - r)w_{\max}$. A limit point of the orbit is a state $Y$ that is the limit of a subsequence $P_{t_n}$; these form the set $\omega(P_0)$ (Section S2). Limit points may lie on the boundary, where $w_{\mathrm{b}}$ is not defined. However, for fixed $\chi > (1 - r)w_{\max}$, $\Phi(\chi, \cdot)$ is continuous on the closed simplex, since in equation (S6) $I$ is continuous and the logarithms in the sum are bounded. If $P_{t_n} \to Y$, then $0 = \Phi(w_{\mathrm{b}}(P_{t_n}), P_{t_n}) \to \Phi(w_\infty, Y)$, so

$$\Phi(w_\infty, Y) = 0 \qquad \text{for every } Y \in \omega(P_0).$$

A limit point $Y$ may have zero entries. We show that every such zero comes from a lost allele: $Y_{ij} = 0$ only if allele $i$ or allele $j$ is absent from $Y$. By Fact S3.12, $T(\omega(P_0)) = \omega(P_0)$, so $Y = TZ$ for some $Z \in \omega(P_0)$. Selection and recombination neither create nor remove alleles, so $Y$ and $Z$ carry the same alleles. If alleles $i$ and $j$ are both present in $Y$, they are present in $Z$, and, as for $P_1$ above, the recombination term $rp_iq_j$ makes $Y_{ij} = (TZ)_{ij}$ positive. Delete the rows and columns of the absent alleles from $Y$, and call the resulting matrix $Y_+$. Its entries are all positive, so $Y_+$ is a state of a two-locus model with fewer alleles, to which Lemma S5.3 applies. Absent alleles stay absent, so $TY_+$ is $TY$ with the same rows and columns deleted. The deleted entries are zero and contribute nothing to $\Phi$, so $\Phi(w_\infty, Y_+) = \Phi(w_\infty, Y) = 0$ and $\Phi(w_\infty, TY_+) = \Phi(w_\infty, TY)$.

Now repeat steps (a)–(e) of the proof of Lemma S5.3 with $Y_+$ in place of $P$ and $w_\infty$ in place of $w_{\mathrm{b}}(P)$. Those steps use only two facts about $w_{\mathrm{b}}(P)$: that it exceeds $(1 - r)w_{\max}$, and that $\Phi(w_{\mathrm{b}}(P), P) = 0$. Both hold for $w_\infty$ and $Y_+$, since $w_\infty > (1 - r)w_{\max}$ and $\Phi(w_\infty, Y_+) = 0$. So the steps give $\Phi(w_\infty, TY_+) \geq 0$, with equality only if $TY_+ = Y_+$. Since $TY \in \omega(P_0)$ as well, $\Phi(w_\infty, TY_+) = \Phi(w_\infty, TY) = 0$, so $TY_+ = Y_+$, that is, $TY = Y$. Thus every limit point is an equilibrium, and by Fact S3.12 the orbit approaches the set of equilibria. This proves the first statement of Theorem 1(i): every population approaches the set of equilibria.

**Step 3: Point convergence.** Suppose the equilibria are isolated. Since they form a closed subset of a compact set, they are finitely many. The steps $\|P_{t+1} - P_t\|$ tend to zero: otherwise a subsequence of pairs $(P_t, P_{t+1})$ with steps bounded below would converge to some $(Y, TY)$ with $Y \in \omega(P_0)$ and $TY \neq Y$, contradicting Step 2. Choose disjoint neighborhoods of the finitely many equilibria, at positive mutual distances. Eventually the orbit stays in their union $\mathcal{O}$: otherwise infinitely many $P_t$ lie outside the open set $\mathcal{O}$, and since the simplex is compact, these $P_t$ have a limit point outside $\mathcal{O}$, which is then not an equilibrium, contradicting Step 2. Once the orbit stays in $\mathcal{O}$ and its steps are smaller than the distances between the neighborhoods, it cannot pass from one neighborhood to another, so it stays in the neighborhood of a single equilibrium. The neighborhoods can be chosen as small as we like, so the orbit converges to that equilibrium. This proves the second statement of Theorem 1(i): if the equilibria are isolated, every population converges to a single equilibrium.

### S6 Two loci: Proof of Theorem 1(ii). There are no stable polymorphisms

**Idea.** At a two-locus equilibrium we compute the derivative of the generation map, writing a small perturbation as a relative change of each haplotype frequency. The derivative is the identity plus a term that describes how recombination reassembles haplotypes from their alleles. This term is built from two averages, over the haplotypes that carry a given allele at the first and at the second locus. Its eigenvalues are given by the canonical correlations between the alleles at the two loci (Fact S3.3), and each positive canonical correlation produces one multiplier larger than one. There are $\operatorname{rank}(P) - 1$ of them, where $P$ is the matrix of haplotype frequencies. Thus every equilibrium in linkage disequilibrium is unstable, and the number of unstable directions counts the independent dimensions of association between the loci.

**The equilibrium.** Let $P^* = (x^*_{ij})$ be an equilibrium, with allele frequencies $p^*_i$ and $q^*_j$. We may assume that all $x^*_{ij} > 0$. Indeed, $P^*$ equals its next generation, so if $x^*_{ij} = 0$, the recursion of Section S5 gives $0 = x^*_{ij} = \dfrac{w_{ij} r p^*_i q^*_j}{\bar{w}}$, so allele $i$ or allele $j$ is absent. Alleles absent from $P^*$ stay absent, and an equilibrium that is unstable when only the present alleles are allowed is unstable, so we may delete the rows and columns of the absent alleles. Below, $P^*$ is an $n_1 \times n_2$ equilibrium with all $x^*_{ij} > 0$.

**Step 1: Relative perturbations and conditional expectations.** Consider a small change $\delta x_{ij}$ of the haplotype frequencies that keeps their sum equal to one, that is, $\sum \delta x_{ij} = 0$ (a tangent vector, Section S2). Write it as a relative change, $\delta x_{ij} = x^*_{ij} z_{ij}$. The condition $\sum \delta x_{ij} = 0$ becomes $\mathbb{E}z = 0$, where $\mathbb{E}z = \sum_{i,j} x^*_{ij} z_{ij}$ is the average over the population; no randomness is involved, and “expectation” below means such an average. So relative perturbations form the space $\mathcal{T} = \{z : \mathbb{E}z = 0\}$, of dimension $n_1 n_2 - 1$, with inner product $\langle f, \tilde{f} \rangle_{P^*} = \mathbb{E}[f\tilde{f}] = \sum x^*_{ij} f_{ij} \tilde{f}_{ij}$. Let $E_1$ and $E_2$ be the conditional expectations given the first and the second allele, that is, the averages over the haplotypes that carry a given allele:

$$(E_1 z)_{ij} = \frac{\sum_{j'} x^*_{ij'} z_{ij'}}{p^*_i}, \qquad (E_2 z)_{ij} = \frac{\sum_{i'} x^*_{i'j} z_{i'j}}{q^*_j}.$$

Like $z$, $E_1 z$ is a matrix indexed by $ij$, so $E_1$ maps the space of $z$ into itself; its entries are the same along each row, and we write $(E_1 z)_i$ for their common value. Likewise $(E_2 z)_j$ is the common value along column $j$ of $E_2 z$. Then $\delta p_i = \sum_j \delta x_{ij} = \sum_j x^*_{ij} z_{ij} = p^*_i (E_1 z)_i$, and likewise $\delta q_j = q^*_j (E_2 z)_j$: $E_1 z$ is the relative change of the allele frequencies at the first locus. $E_1$ is a projection, $E_1^2 = E_1$, because $E_1 z$ already depends on the first allele only. It is moreover self-adjoint in this inner product, $\langle f, E_1 z \rangle_{P^*} = \sum_i p^*_i (E_1 f)_i (E_1 z)_i = \langle E_1 f, z \rangle_{P^*}$, which is symmetric in $f$ and $z$. The same holds for $E_2$. If $z \in \mathcal{T}$, then $E_1 z \in \mathcal{T}$, because averaging within rows does not change the population average: $\mathbb{E}[E_1 z] = \sum_i p^*_i (E_1 z)_i = \sum_{i,j} x^*_{ij} z_{ij} = \mathbb{E}z = 0$. Likewise $E_2 z \in \mathcal{T}$. Put

$$(Hz)_{ij} = (E_1 z)_i + (E_2 z)_j - z_{ij}, \qquad \text{that is,} \quad H = E_1 + E_2 - I \quad \text{on } \mathcal{T}.$$

In Step 2 the derivative of the generation map turns out to be $I + r\Gamma H$, so its multipliers are governed by the eigenvalues of $H$, which the following lemma computes.

**Lemma S6.1** (Inertia of $H$)**.** Let $k = \operatorname{rank}(P^*) - 1$. The operator $H$ on $\mathcal{T}$ is self-adjoint, and its numbers of positive, zero, and negative eigenvalues are $k$, $n_1 + n_2 - 2 - 2k$, and $(n_1 - 1)(n_2 - 1) + k$. Its eigenvalues are $\rho_1, \ldots, \rho_k$, $-\rho_1, \ldots, -\rho_k$, $0$, and $-1$, where $0 < \rho_a < 1$ are the canonical correlations of $P^*$. In particular $H \succeq -I$.

*Proof.* $H$ is self-adjoint because $E_1$, $E_2$, and $I$ are (Step 1). A function of the first allele is a $z$ with $z_{ij}$ depending on $i$ only. Let $\mathcal{U}_1$ and $\mathcal{U}_2$ be the subspaces of $\mathcal{T}$ formed by the centered functions (mean zero, Fact S3.3) of the first and of the second allele; they have dimensions $n_1 - 1$ and $n_2 - 1$. They meet only in zero: if $f_i = \tilde{f}_j$ for all cells $(i, j)$, then $f$ and $\tilde{f}$ are both constant, and a centered constant is zero. Hence $\mathcal{U}_1 + \mathcal{U}_2$ has dimension $(n_1 - 1) + (n_2 - 1)$. We decompose $\mathcal{T}$ into three parts.

*(a) The complement* $\mathcal{W} = (\mathcal{U}_1 + \mathcal{U}_2)^{\perp} \cap \mathcal{T}$*,* the elements of $\mathcal{T}$ orthogonal to both $\mathcal{U}_1$ and $\mathcal{U}_2$. Its dimension is $(n_1 n_2 - 1) - (n_1 - 1) - (n_2 - 1) = (n_1 - 1)(n_2 - 1)$. Let $z \in \mathcal{W}$. We show that $E_1 z = 0$. The function $E_1 z$ depends on the first allele only, and its mean is $\mathbb{E}[E_1 z] = \mathbb{E}z = 0$. So $E_1 z$ lies in $\mathcal{U}_1$. Since $E_1$ is self-adjoint and $E_1^2 = E_1$ (Step 1),

$$\langle E_1 z, E_1 z \rangle_{P^*} = \langle z, E_1^2 z \rangle_{P^*} = \langle z, E_1 z \rangle_{P^*}.$$

The right side is zero, because $z$ is orthogonal to $\mathcal{U}_1$ and $E_1 z$ lies in $\mathcal{U}_1$. So $E_1 z = 0$. In the same way $E_2 z = 0$. Therefore $Hz = E_1 z + E_2 z - z = -z$.

*(b) The planes spanned by the canonical pairs.* Take $f_a \in \mathcal{U}_1$, $\tilde{f}_a \in \mathcal{U}_2$, and $\rho_a$, $a = 1, \ldots, k$, as in Fact S3.3, and consider the plane spanned by $f_a$ and $\tilde{f}_a$. It is two-dimensional, because $f_a$ and $\tilde{f}_a$ are not proportional ($\mathcal{U}_1 \cap \mathcal{U}_2 = \{0\}$). The $k$ planes are mutually orthogonal: for $a \neq b$,

$$\langle f_a, \tilde{f}_b \rangle_{P^*} = \langle f_a, E_2 \tilde{f}_b \rangle_{P^*} = \langle E_2 f_a, \tilde{f}_b \rangle_{P^*} = \rho_a \langle \tilde{f}_a, \tilde{f}_b \rangle_{P^*} = 0,$$

where the first equality holds because $\tilde{f}_b$ depends on the second allele only, so $E_2 \tilde{f}_b = \tilde{f}_b$, and the second because $E_2$ is self-adjoint (Step 1); and $f_a \perp f_b$, $\tilde{f}_a \perp \tilde{f}_b$ by Fact S3.3. Together they span a space of dimension $2k$. Since $E_1 f_a = f_a$, $E_2 f_a = \rho_a \tilde{f}_a$, $E_1 \tilde{f}_a = \rho_a f_a$, and $E_2 \tilde{f}_a = \tilde{f}_a$,

$$H f_a = \rho_a \tilde{f}_a, \qquad H \tilde{f}_a = \rho_a f_a,$$

so

$$H(f_a + \tilde{f}_a) = \rho_a (f_a + \tilde{f}_a), \qquad H(f_a - \tilde{f}_a) = -\rho_a (f_a - \tilde{f}_a).$$

So on each plane $H$ has the eigenvalues $\rho_a$ and $-\rho_a$. Moreover $\rho_a < 1$. Indeed, by the same two steps, $\mathbb{E}[f_a \tilde{f}_a] = \mathbb{E}[(E_2 f_a) \tilde{f}_a] = \rho_a \mathbb{E}[\tilde{f}_a^2] = \rho_a$, and by Cauchy–Schwarz $\mathbb{E}[f_a \tilde{f}_a] \leq 1$, with equality only if $f_a = \tilde{f}_a$, which is excluded because $\mathcal{U}_1 \cap \mathcal{U}_2 = \{0\}$.

*(c) The rest of* $\mathcal{U}_1 + \mathcal{U}_2$*:* the functions in $\mathcal{U}_1$ orthogonal to $f_1, \ldots, f_k$, a space of dimension $n_1 - 1 - k$, and the functions in $\mathcal{U}_2$ orthogonal to $\tilde{f}_1, \ldots, \tilde{f}_k$, of dimension $n_2 - 1 - k$. Let $f$ be in the first space. It depends on the first allele only, so $E_1 f = f$; and by the last statement of Fact S3.3, its conditional expectation given the second allele is zero, $E_2 f = 0$. Hence $Hf = E_1 f + E_2 f - f = 0$. In the same way $H\tilde{f} = 0$ for $\tilde{f}$ in the second space. Together with the $2k$ vectors $f_a \pm \tilde{f}_a$, these give $(n_1 - 1 - k) + (n_2 - 1 - k) + 2k = n_1 + n_2 - 2$ independent vectors, which therefore span $\mathcal{U}_1 + \mathcal{U}_2$.

Collecting the eigenvectors found in (a)–(c), $H$ has the $k$ positive eigenvalues $\rho_1, \ldots, \rho_k$, the eigenvalue 0 with multiplicity $n_1 + n_2 - 2 - 2k$, and the $k + (n_1 - 1)(n_2 - 1)$ negative eigenvalues $-\rho_1, \ldots, -\rho_k$ and $-1$, the last with multiplicity $(n_1 - 1)(n_2 - 1)$. All eigenvalues are at least $-1$. $\square$

**Step 2: The derivative of the generation map.** Again let $P^*$ be an equilibrium, and let $y_{ij}^* = (1 - r) x_{ij}^* + r p_i^* q_j^*$ be the frequencies after recombination. Selection maps $y^*$ back to $P^*$, so

$$x_{ij}^* = \frac{w_{ij} y_{ij}^*}{\sum_{k,l} w_{kl} y_{kl}^*}.$$

Multiplying all viabilities by the same constant does not change this, so we scale them such that $\sum_{k,l} w_{kl} y_{kl}^* = 1$. Then $w_{ij} y_{ij}^* = x_{ij}^*$. Let

$$\gamma_{ij} = \frac{p_i^* q_j^*}{y_{ij}^*}.$$

*Recombination.* A small change $\delta x_{ij}$ of the haplotype frequencies changes the frequencies after recombination by

$$\delta y_{ij} = (1-r)\,\delta x_{ij} + r\,(\delta p_i\, q_j^* + p_i^*\,\delta q_j).$$

Inserting $\delta x_{ij} = x_{ij}^* z_{ij}$, $\delta p_i = p_i^*(E_1 z)_i$, and $\delta q_j = q_j^*(E_2 z)_j$ gives

$$\delta y_{ij} = (1-r)x_{ij}^* z_{ij} + r p_i^* q_j^*[(E_1 z)_i + (E_2 z)_j].$$

Divide by $y_{ij}^*$. Since $(1-r)x_{ij}^* = y_{ij}^* - r p_i^* q_j^*$, the first coefficient becomes $1 - r\gamma_{ij}$, and

$$\frac{\delta y_{ij}}{y_{ij}^*} = (1 - r\gamma_{ij})z_{ij} + r\gamma_{ij}[(E_1 z)_i + (E_2 z)_j] = z_{ij} + r\gamma_{ij}(Hz)_{ij}.$$

*Selection.* Let $\delta x_{ij}'$ be the resulting change of the frequency of $ij$ in the next generation, that is, after selection. It is obtained by differentiating the selection formula above, the right side $\dfrac{w_{ij} y_{ij}}{\sum_{k,l} w_{kl} y_{kl}}$, at $y^*$. By the quotient rule,

$$\delta x_{ij}' = \frac{w_{ij}\,\delta y_{ij} \sum_{k,l} w_{kl} y_{kl}^* - w_{ij} y_{ij}^* \sum_{k,l} w_{kl}\,\delta y_{kl}}{\left(\sum_{k,l} w_{kl} y_{kl}^*\right)^2} = w_{ij}\,\delta y_{ij} - x_{ij}^* \sum_{k,l} w_{kl}\,\delta y_{kl},$$

since $\sum_{k,l} w_{kl} y_{kl}^* = 1$ and $w_{ij} y_{ij}^* = x_{ij}^*$. Let $\Pi$ subtract the population average, $\Pi f = f - \mathbb{E}f$. Dividing by $x_{ij}^* = w_{ij} y_{ij}^*$ gives the relative change

$$\frac{\delta x_{ij}'}{x_{ij}^*} = \frac{\delta y_{ij}}{y_{ij}^*} - \sum_{k,l} x_{kl}^* \frac{\delta y_{kl}}{y_{kl}^*} = \Pi\left(\frac{\delta y}{y^*}\right)_{ij}.$$

*One generation.* Insert the recombination step, $\dfrac{\delta y_{ij}}{y_{ij}^*} = z_{ij} + r\gamma_{ij}(Hz)_{ij}$, into this formula. Write $\gamma \odot z$ for the Hadamard (entrywise) product, $(\gamma \odot z)_{ij} = \gamma_{ij} z_{ij}$. Since $\Pi$ is linear,

$$\frac{\delta x_{ij}'}{x_{ij}^*} = (\Pi z)_{ij} + r\,\Pi(\gamma \odot Hz)_{ij}.$$

Because $z \in \mathcal{T}$ has mean zero, $\Pi z = z$. Define the operator $\Gamma$ on $\mathcal{T}$ by

$$\Gamma z = \Pi(\gamma \odot z) \qquad (z \in \mathcal{T}).$$

Then the relative change in the next generation is $z + r\Gamma Hz$. Hence the derivative of the generation map, in the relative coordinates $z$, is

$$\mathcal{L} = I + r\Gamma H. \tag{S10}$$

*Properties of* $\Gamma$. Let $f, z \in \mathcal{T}$. Since $\mathbb{E}f = 0$, subtracting the population average does not change the inner product with $f$, so

$$\langle f, \Gamma z\rangle_{P^*} = \langle f, \gamma \odot z\rangle_{P^*} = \sum_{i,j} x_{ij}^* \gamma_{ij} f_{ij} z_{ij}.$$

The right side is symmetric in $f$ and $z$, so $\Gamma$ is self-adjoint. Taking $f = z \neq 0$ gives $\langle z, \Gamma z\rangle_{P^*} = \sum_{i,j} x_{ij}^* \gamma_{ij} z_{ij}^2 > 0$, because all $x_{ij}^*$ and $\gamma_{ij}$ are positive; so $\Gamma$ is positive definite. Moreover, $y_{ij}^* = (1-r)x_{ij}^* + r p_i^* q_j^* > r p_i^* q_j^*$, so $\gamma_{ij} < \frac{1}{r}$, and therefore

$$\langle z, \Gamma z\rangle_{P^*} = \sum_{i,j} x_{ij}^* \gamma_{ij} z_{ij}^2 < \frac{1}{r} \sum_{i,j} x_{ij}^* z_{ij}^2 = \frac{1}{r}\langle z, z\rangle_{P^*}.$$

**Step 3: Counting multipliers.** By Fact S3.2(a), $\mathcal{L}$ is similar to the self-adjoint operator $I + r\Gamma^{1/2}H\Gamma^{1/2}$, so its multipliers are real. By Fact S3.2(b) and Lemma S6.1, $\Gamma^{1/2}H\Gamma^{1/2}$ has exactly $k$ positive and $n_1 + n_2 - 2 - 2k$ zero eigenvalues. The multipliers are $1 + r\mu$ for the eigenvalues $\mu$ of $\Gamma^{1/2}H\Gamma^{1/2}$, so $\mathcal{L}$ has exactly $k = \operatorname{rank}(P^*) - 1$ multipliers larger than one, $n_1 + n_2 - 2 - 2k$ multipliers equal to one, and the remaining ones smaller than one. All multipliers are positive: by Fact S3.2(c) and $H \succeq -I$, $I + r\Gamma^{1/2}H\Gamma^{1/2} \succeq I - r\Gamma$, and $I - r\Gamma \succ 0$ by the bound $\langle z, \Gamma z\rangle_{P^*} < r^{-1}\langle z, z\rangle_{P^*}$ of Step 2.

**Step 4: No polymorphic equilibrium is stable.** A multiplier larger than one implies instability (Fact S3.13). A positive probability matrix has rank one exactly when it is a product, $P = pq^{\mathsf{T}}$ (a rank-one matrix has the form $uv^{\mathsf{T}}$, and its row and column sums then identify $u$ and $v$ with $p$ and $q$ up to a factor), that is, at linkage equilibrium. Hence every equilibrium in linkage disequilibrium has $\operatorname{rank}(P^*) - 1 \geq 1$ multipliers larger than one within its face and is unstable. If $P^* = p^*q^{*\mathsf{T}}$ is an equilibrium, then $y^* = (1 - r)P^* + rp^*q^{*\mathsf{T}} = P^*$, so $w_{ij} = \dfrac{x^*_{ij}}{y^*_{ij}} = 1$ on every cell of the support. Selection then does nothing on this face, and recombination leaves every product state unchanged, so every nearby product state on the same face is also an equilibrium, and $P^*$ is not stable. This proves Theorem 1(ii).

### S7 Two loci: Proof of Theorem 1(iii). Fixation occurs from almost every state

**Idea.** By Theorem 1(i), every orbit converges to an equilibrium. Near an unstable equilibrium, the orbits converging to it lie on a lower-dimensional surface (Fact S3.14); their earlier positions still form a null set, because the generation map does not squeeze sets of positive volume to null sets. The other orbits converge to sinks, which are monomorphic by Theorem 1(ii).

*Proof of Theorem 1(iii). Step 1: Every orbit converges to one of finitely many equilibria.* Assume that all equilibria are hyperbolic. Hyperbolic equilibria are isolated (Fact S3.7). The equilibria form a closed subset of the compact simplex, and a closed set of isolated points in a compact set is finite. By Theorem 1(i), every orbit converges to one of them.

*Step 2: Every equilibrium that is not a sink has a multiplier of modulus larger than one.* There are three kinds of equilibria. A polymorphic equilibrium in linkage equilibrium is surrounded by a continuum of equilibria (Section S6), so it is not isolated; by Step 1 it does not occur. A polymorphic equilibrium in linkage disequilibrium has a multiplier larger than one (Section S6). A monomorphism that is not a sink has a multiplier of modulus at least one; it is hyperbolic, so this modulus is larger than one.

*Step 3: The derivative of the generation map is invertible everywhere.* The generation map is $T = S_w \circ R_r$ (Section S2). Selection $S_w$ has a smooth inverse, so its derivative is invertible. For recombination, $R_r(P) = (1-r)P + rpq^{\mathsf{T}}$, where $p$ and $q$ are the row and column sums of $P$. Its derivative $DR_r$ maps a small change $\delta P$ of the haplotype frequencies, a tangent vector with row sums $\delta p$ and column sums $\delta q$, to the resulting change of $R_r(P)$:

$$DR_r\,\delta P = (1-r)\,\delta P + r\,\delta(pq^{\mathsf{T}}) = (1-r)\,\delta P + r\bigl[(\delta p)q^{\mathsf{T}} + p(\delta q)^{\mathsf{T}}\bigr].$$

Since $\sum_j q_j = 1$ and $\sum_j \delta q_j = 0$, the row sums of $\delta(pq^{\mathsf{T}})$ are $\delta p_i \sum_j q_j + p_i \sum_j \delta q_j = \delta p_i$; likewise its column sums are $\delta q_j$. A linear map on a finite-dimensional space is invertible if the only vector it maps to zero is zero. So suppose that $DR_r\,\delta P = 0$, that is, $\delta P = -\dfrac{r}{1-r}\,\delta(pq^{\mathsf{T}})$. Taking row sums of both sides gives $\delta p = -\dfrac{r}{1-r}\,\delta p$, so $\delta p = 0$. Likewise, taking column sums, $\delta q = 0$. Then $\delta(pq^{\mathsf{T}}) = (\delta p)q^{\mathsf{T}} + p(\delta q)^{\mathsf{T}} = 0$, and so $\delta P = 0$. Hence $DR_r$ is invertible, and so is the product $DT = DS_w \circ DR_r$. By the inverse function theorem (Fact S3.7), $T$ is a local diffeomorphism near every state.

*Step 4: The orbits converging to an equilibrium that is not a sink form a null set.* Let $P^*$ be an equilibrium that is not a sink. By Steps 2 and 3, Fact S3.14 applies: there is a neighborhood $\mathcal{O}(P^*)$ of $P^*$ such that the set $W(P^*)$ of states whose orbits stay in $\mathcal{O}(P^*)$ forever is null. Let $P_0$ be an initial state whose orbit $P_t$ converges to $P^*$. Then $P_t \in \mathcal{O}(P^*)$ for all $t$ from some $t_0$ on, so $P_{t_0} \in W(P^*)$; that is, $P_0$ lies in $T^{-t_0}(W(P^*))$, the set of states that reach $W(P^*)$ after $t_0$ generations. Let $\mathcal{E}$ be the set of equilibria that are not sinks; it is finite by Step 1. Hence every initial state whose orbit converges to an equilibrium that is not a sink lies in $\bigcup_{P^* \in \mathcal{E}} \bigcup_{t_0 \geq 0} T^{-t_0}(W(P^*))$. By Step 3 and Fact S3.8(b), each set $T^{-t_0}(W(P^*))$ is null. The union has countably many of them, so it is null (Fact S3.8(a)).

*Step 5: Almost every orbit converges to a stable monomorphism.* By Step 1, every orbit converges to an equilibrium, and by Step 4, outside a null set of initial states this equilibrium is a sink. A sink is stable (Fact S3.13), so by Theorem 1(ii) it is a monomorphism. $\square$

### S8 Three loci: Proof of Proposition 5

**Statement.** Let $g$ be a haplotype. For $h \neq g$, recall that $\mathcal{D}(h)$ is the set of loci at which $h$ differs from $g$, and $\kappa(\mathcal{D}(h))$ the probability that these loci are transmitted together. Let $e_g$ be the monomorphism in which only $g$ is present, that is, the state with $p_g = 1$ and $p_h = 0$ for $h \neq g$. It is an equilibrium, and its multipliers are the eigenvalues of the derivative of the generation map at $e_g$ (Section S2). Proposition 5 states that there is one multiplier for each haplotype $h \neq g$, namely

$$\mu_h = \frac{w_h}{w_g}\, \kappa(\mathcal{D}(h)), \qquad h \neq g.$$

If $h$ is a neighbor of $g$, then $\mathcal{D}(h)$ is a single locus, which is always transmitted as a whole. So $\kappa(\mathcal{D}(h)) = 1$ and $\mu_h = \frac{w_h}{w_g}$.

**Idea.** To first order, a rare haplotype is produced only from rare haplotypes with at least the same differences from the resident. Ordering haplotypes by their number of differences therefore makes the derivative triangular, and its eigenvalues are its diagonal entries.

*Proof of Proposition 5.* We compute the derivative of the generation map at $e_g$. Let $p$ be a state near $e_g$, a vector indexed by haplotypes, and let $v = p - e_g$ be its small deviation from $e_g$. The entries of $v$ are $v_g = p_g - 1$ at $g$ and $v_h = p_h$ at $h \neq g$. Both $p$ and $e_g$ sum to one, so $\sum_h v_h = 0$, and we use $(v_h)_{h \neq g}$ as coordinates.

*Recombination.* Fix $h \neq g$. For a set of loci $C$, the frequency of the partial haplotype $h_C$ is

$$p_C(h_C) = \sum_{h' :\, h'_C = h_C} p_{h'}.$$

If $h_C \neq g_C$, this sum does not contain $p_g$, so $p_C(h_C) = \sum_{h' :\, h'_C = h_C} v_{h'} = O(|v|)$. If $h_C = g_C$, it contains $p_g = 1 + v_g$, so $p_C(h_C) = 1 + O(|v|)$. By equation (S1), the frequency of $h$ after recombination is

$$R(p)_h = \sum_{\{C, C^c\}} c_C\, p_C(h_C)\, p_{C^c}(h_{C^c}).$$

We split this sum into three parts, according to whether $\mathcal{D}(h)$ meets both $C$ and $C^c$, $\mathcal{D}(h) \subseteq C^c$, or $\mathcal{D}(h) \subseteq C$:

$$\begin{aligned} R(p)_h = {} & \sum_{\mathcal{D}(h) \text{ meets } C,\, C^c} c_C\, p_C(h_C)\, p_{C^c}(h_{C^c}) + \sum_{\mathcal{D}(h) \subseteq C^c} c_C\, p_C(h_C)\, p_{C^c}(h_{C^c}) \\ & + \sum_{\mathcal{D}(h) \subseteq C} c_C\, p_C(h_C)\, p_{C^c}(h_{C^c}). \end{aligned}$$

We expand each sum to first order in $v$. In the first sum, $h_C \neq g_C$ and $h_{C^c} \neq g_{C^c}$, so both factors are $O(|v|)$ and every term is $O(|v|^2)$. In the second sum, $h_C = g_C$ and $h_{C^c} \neq g_{C^c}$, so

$$p_C(h_C)\, p_{C^c}(h_{C^c}) = \bigl(1 + O(|v|)\bigr) \sum_{h' :\, h'_{C^c} = h_{C^c}} v_{h'} = v_h + \sum_{h' \neq h :\, h'_{C^c} = h_{C^c}} v_{h'} + O(|v|^2).$$

In the third sum, likewise with $C$ and $C^c$ exchanged,

$$p_C(h_C)\, p_{C^c}(h_{C^c}) = v_h + \sum_{h' \neq h :\, h'_C = h_C} v_{h'} + O(|v|^2).$$

Inserting these expansions,

$$R(p)_h = \sum_{\mathcal{D}(h) \subseteq C^c} c_C \Bigl[ v_h + \sum_{h' \neq h :\, h'_{C^c} = h_{C^c}} v_{h'} \Bigr] + \sum_{\mathcal{D}(h) \subseteq C} c_C \Bigl[ v_h + \sum_{h' \neq h :\, h'_C = h_C} v_{h'} \Bigr] + O(|v|^2).$$

Collecting the terms with $v_h$ and, for each $h' \neq h$, the terms with $v_{h'}$ gives

$$R(p)_h = \Big[\sum_{\mathcal{D}(h)\subseteq C^c} c_C + \sum_{\mathcal{D}(h)\subseteq C} c_C\Big] v_h + \sum_{h'\neq h}\Big[\sum_{\substack{\mathcal{D}(h)\subseteq C^c \\ h'_{C^c}=h_{C^c}}} c_C + \sum_{\substack{\mathcal{D}(h)\subseteq C \\ h'_C=h_C}} c_C\Big] v_{h'} + O(|v|^2).$$

The first bracket is the total probability of the decompositions that do not separate $\mathcal{D}(h)$, that is, $\kappa(\mathcal{D}(h))$. Let $a_{hh'}$ be the second bracket. Then

$$R(p)_h = \kappa(\mathcal{D}(h))\, v_h + \sum_{h'\neq h} a_{hh'} v_{h'} + O(|v|^2).$$

We show that every $h'$ with $a_{hh'} \neq 0$ differs from $g$ at more loci than $h$ does. If $a_{hh'} \neq 0$, one of the two sums in $a_{hh'}$ has a term. Suppose it is the first, so $h' \neq h$ and $h'_{C^c} = h_{C^c}$ for a decomposition with $\mathcal{D}(h) \subseteq C^c$. On $C^c$, $h'$ agrees with $h$, so it differs from $g$ exactly at the loci of $\mathcal{D}(h)$. On $C$, $h$ agrees with $g$, and $h'$ differs from $h$ somewhere, since $h' \neq h$; so $h'$ also differs from $g$ at some locus in $C$. Hence $\mathcal{D}(h')$ contains $\mathcal{D}(h)$ and at least one more locus. The second sum is the same with $C$ and $C^c$ exchanged. In particular $a_{hg} = 0$, since $\mathcal{D}(g)$ is empty, so

$$R(p)_h = \kappa(\mathcal{D}(h))\, v_h + a_{hg} v_g + \sum_{h'\neq g,h} a_{hh'} v_{h'} + O(|v|^2) = \kappa(\mathcal{D}(h))\, v_h + \sum_{h'\neq g,h} a_{hh'} v_{h'} + O(|v|^2).$$

At $p = e_g$, $p_C(h_C) = 0$ whenever $h_C \neq g_C$. For $h \neq g$, every decomposition has $h_C \neq g_C$ or $h_{C^c} \neq g_{C^c}$, so every term of $R(e_g)_h$ has a zero factor, and $R(e_g)_h = 0$. By the definition of the derivative, $R(e_g + v) = R(e_g) + DR(e_g)\, v + O(|v|^2)$, so for $h \neq g$

$$R(p)_h = \sum_{h'\neq g} DR(e_g)_{hh'}\, v_{h'} + O(|v|^2).$$

Comparing the coefficients of each $v_{h'}$ in the two expansions of $R(p)_h$, $DR(e_g)$ is the matrix, with rows and columns indexed by the haplotypes other than $g$, whose entries are

$$DR(e_g)_{hh} = \kappa(\mathcal{D}(h)), \qquad DR(e_g)_{hh'} = a_{hh'} \quad (h' \neq g, h).$$

Order its rows and columns by decreasing $|\mathcal{D}(h)|$. If $a_{hh'} \neq 0$, then $|\mathcal{D}(h')| > |\mathcal{D}(h)|$, so column $h'$ comes before row $h$: every nonzero entry off the diagonal lies below it. Hence $DR(e_g)$ is lower triangular, with diagonal entries $\kappa(\mathcal{D}(h))$.

*Selection.* Let $y = R(p)$ be the frequencies after recombination. Then $y_h = O(|v|)$ for $h \neq g$, and the mean fitness is $\langle w, y \rangle = w_g + O(|v|)$, because $y_g = 1 + O(|v|)$. Hence

$$S_w(y)_h = \frac{w_h y_h}{\langle w, y \rangle} = \frac{w_h}{w_g}\, y_h + O(|v|^2),$$

so $DS_w$ at $e_g$ is diagonal, with entries $\frac{w_h}{w_g}$. The derivative of the generation map at $e_g$, $DS_w \circ DR(e_g)$, is therefore triangular, and its eigenvalues, the multipliers, are its diagonal entries $\frac{w_h}{w_g}\kappa(\mathcal{D}(h))$. $\square$

### S9 A stable polymorphism. Verification of Table 1's example

**Idea.** Stability of an equilibrium is decided by its multipliers. We choose the equilibrium $p^*$ and the recombination parameters first, as exact rational numbers, and then define the viabilities so that $p^*$ is an equilibrium. The $7 \times 7$ tangent derivative, the derivative of the generation map restricted to tangent vectors, then has rational entries, and the question whether all its eigenvalues lie inside the unit circle can be decided by finitely many exact rational computations (Fact S3.5). No floating-point arithmetic enters the decision. We call such a computation a *certificate*: a finite calculation in exact rational arithmetic whose outcome proves the claim, here that $p^*$ is stable.

**Step 1: Exact data.** Order haplotypes $000, 001, \ldots, 111$. Both examples have the same equilibrium

$$p^* = 10^{-5}\,(1437,\ 686,\ 89,\ 36,\ 65918,\ 31809,\ 7,\ 18),$$

and the same recombination fractions

$$r_{12} = c_{1|23} + c_{2|13} = \frac{1}{100}, \qquad r_{23} = c_{12|3} + c_{2|13} = \frac{27}{100},$$

with $d = c_{2|13}$.

*(i) No interference.* $d = r_{12}r_{23}$, that is,

$$c_{1|23} = \frac{73}{10^4}, \qquad c_{2|13} = d = \frac{27}{10^4}, \qquad c_{12|3} = \frac{2673}{10^4}.$$

*(ii) Interference.* $d = \frac{1}{2} r_{12}r_{23}$, that is,

$$c_{1|23} = \frac{173}{2 \times 10^4}, \qquad c_{2|13} = d = \frac{27}{2 \times 10^4}, \qquad c_{12|3} = \frac{5373}{2 \times 10^4}.$$

**Step 2: Viabilities that make $p^*$ an equilibrium.** In both cases $p^*$ sums to one. After recombination, the frequencies are $R(p^*)$. Define the viabilities

$$w_g = \frac{p^*_g}{R(p^*)_g}.$$

Then $w_g R(p^*)_g = p^*_g$, and $\sum_g w_g R(p^*)_g = \sum_g p^*_g = 1$. Selection therefore maps $R(p^*)$ to

$$S_w(R(p^*))_g = \frac{w_g R(p^*)_g}{\sum_h w_h R(p^*)_h} = p^*_g.$$

So one generation maps $p^*$ to $S_w(R(p^*)) = p^*$ exactly. In lowest terms, the viabilities are

| $g$ | (i) no interference | (ii) interference |
| --- | --- | --- |
| 000 | 1437000000000/1436456662949 | 2874000000000/2872873944049 |
| 001 | 686000000000/687759617051 | 1372000000000/1375558615951 |
| 010 | 89000000000/86879299659 | 178000000000/173745592959 |
| 011 | 4000000000/4100491149 | 8000000000/8202427449 |
| 100 | 65918000000000/65917145682051 | 5732000000000/5731927423737 |
| 101 | 10603000000000/10602879345983 | 21206000000000/21205745564683 |
| 110 | 7000000000/10518355341 | 14000000000/21049717041 |
| 111 | 2000000000/1744213851 | 4000000000/3486982551 |

All eight viabilities are distinct and positive, and they differ by at most a factor of 1.73. The two cases have the same $p^*$, $r_{12}$ and $r_{23}$ and differ only in $d$, which is $2.7 \times 10^{-3}$ in (i) and $1.35 \times 10^{-3}$ in (ii). Because $d$ is small, the viabilities of (i) and (ii) differ by at most $5 \times 10^{-4}$.

**Step 3: The tangent derivative.** Let $\delta_{gh}$ be one if $g = h$ and zero otherwise, and let $\mathbf{1}_{h_C=g_C}$ be one if $h$ and $g$ agree on $C$ and zero otherwise.

Equation (S1) sums over the four decompositions. In the trivial decomposition, $C = \emptyset$, nothing recombines, and its term is $c_\emptyset\, p_g$. We write this term separately. The remaining sum is over the three nontrivial decompositions $1|23$, $2|13$ and $12|3$:

$$R(p)_g = c_\emptyset\, p_g + \sum_C c_C\, p_C(g_C)\, p_{C^c}(g_{C^c}), \qquad p_C(g_C) = \sum_{h:\, h_C=g_C} p_h.$$

So $\dfrac{\partial p_C(g_C)}{\partial p_h} = \mathbf{1}_{h_C=g_C}$, and

$$\frac{\partial R(p)_g}{\partial p_h} = c_\emptyset \delta_{gh} + \sum_C c_C \big[\mathbf{1}_{h_C=g_C}\, p_{C^c}(g_{C^c}) + p_C(g_C)\, \mathbf{1}_{h_{C^c}=g_{C^c}}\big].$$

For selection, $S_w(y)_g = \dfrac{w_g y_g}{\sum_k w_k y_k}$. The numerator $w_g y_g$ has derivative $\delta_{gh} w_g$ with respect to $y_h$, and the denominator $\sum_k w_k y_k$ has derivative $w_h$. By the quotient rule,

$$\frac{\partial S_w(y)_g}{\partial y_h} = \frac{\delta_{gh} w_g}{\sum_k w_k y_k} - \frac{w_g y_g\, w_h}{\big(\sum_k w_k y_k\big)^2}.$$

We evaluate this at $y = R(p^*)$. By Step 2,

$$\sum_k w_k R(p^*)_k = 1, \qquad w_g R(p^*)_g = p^*_g.$$

So the first denominator is 1, the second denominator is $1^2 = 1$, and the factor $w_g y_g$ in the second numerator is $p^*_g$. Hence

$$\left.\frac{\partial S_w(y)_g}{\partial y_h}\right|_{y=R(p^*)} = \delta_{gh} w_g - p^*_g w_h.$$

These are the entries of $DS_w(R(p^*))$, the derivative of $S_w$ alone, evaluated at the point $R(p^*)$.

The generation map is the composition $S_w \circ R$. By the chain rule, its derivative at $p^*$ is the product

$$J = DS_w(R(p^*))\, DR(p^*).$$

Number the haplotypes $0, \ldots, 7$ in the order $000, \ldots, 111$. We use $p_0, \ldots, p_6$ as coordinates on $\Delta$; then $p_7 = 1 - \sum_{i<7} p_i$. In these coordinates, one generation takes $(p_0, \ldots, p_6)$ to the first seven entries of $S_w(R(p))$. Its derivative at $p^*$ is the $7 \times 7$ matrix $B$ whose entry $B_{ij}$ is the change of entry $i$ per unit change of the coordinate $p_j$, with the other six coordinates held fixed.

We compute $B_{ij}$. Increase $p_j$ by a small amount $\delta$ and keep the other six coordinates fixed. Since $p_7 = 1 - \sum_{i<7} p_i$, the frequency $p_7$ decreases by $\delta$. So $p$ changes by $\delta(e_j - e_7)$, where $e_j$ is the $j$th unit vector. To first order, $S_w(R(p))$ then changes by $\delta J(e_j - e_7)$, whose entry $i$ is $\delta(J_{ij} - J_{i7})$. Hence

$$B_{ij} = J_{ij} - J_{i7}, \qquad 0 \le i, j < 7.$$

Recall from Step 1 that $p^*$ and the $c_C$ are rational. Every quantity above is obtained from them by addition, subtraction, multiplication and division, so all entries of $B$ are rational.

**Step 4: The certificate.** The matrix $B + I$ is invertible: its determinant is a nonzero rational number. Form the Cayley transform $M = (B - I)(B + I)^{-1}$. By Fact S3.5(a), all multipliers have modulus less than one if and only if all eigenvalues of $M$ have negative real part. Write the characteristic polynomial of $M$ as $\det(\lambda I - M) = \lambda^7 + a_1\lambda^6 + \cdots + a_7$. By Fact S3.5(b), all its roots have negative real part if and only if the Hurwitz determinants $\Delta_1, \ldots, \Delta_7$, the leading principal minors of its Hurwitz matrix, are positive. In exact arithmetic all $a_k > 0$ in both examples, and

$$
\begin{aligned}
\text{(i)}\quad (\Delta_1, \ldots, \Delta_7) \approx (&6.12 \times 10^{-1},\ 6.69 \times 10^{-2},\ 5.56 \times 10^{-4},\ 5.99 \times 10^{-8}, \\
&7.75 \times 10^{-16},\ 1.06 \times 10^{-27},\ 6.58 \times 10^{-43}), \\
\text{(ii)}\quad (\Delta_1, \ldots, \Delta_7) \approx (&6.15 \times 10^{-1},\ 6.79 \times 10^{-2},\ 5.73 \times 10^{-4},\ 6.22 \times 10^{-8}, \\
&7.96 \times 10^{-16},\ 1.45 \times 10^{-27},\ 8.09 \times 10^{-43}),
\end{aligned}
$$

all strictly positive. The decimal values are rounded for display; the decision is made on the exact fractions. The characteristic polynomial is computed with the Faddeev–LeVerrier recurrence (Faddeev and Faddeeva, 1963), which is checked by the Cayley–Hamilton identity and by eight independent determinant evaluations. Hence $p^*$ is a hyperbolic sink in both examples, and stable by Fact S3.13.

**What the certificate shows.** The seven coordinates span all directions in $\Delta$, so every population close enough to $p^*$ converges to $p^*$, not only those on some submanifold of $\Delta$. In particular, no cycle lies in a neighborhood of $p^*$. The certificate is local: it does not exclude other attractors, such as cycles, elsewhere in $\Delta$. For slightly larger $r_{23}$ the equilibrium loses stability and an attracting invariant curve appears around it (Section S14). In floating point, the spectral radius of $B$ is $1 - 2.20 \times 10^{-5}$ in (i) and $1 - 2.93 \times 10^{-5}$ in (ii), attained by a complex pair; the next multiplier has $1 - |\mu| \approx 2.0 \times 10^{-4}$ and $1.8 \times 10^{-4}$, respectively.

**Table 1's example has exactly eleven equilibria.** We show that in both cases $\Delta$ contains exactly eleven equilibria: the eight monomorphisms, $p^*$, and two polymorphic equilibria on the boundary. The proof is computer assisted. It uses exact arithmetic with integers and rational numbers, and in one step, interval arithmetic with guaranteed error bounds.

*(a) The boundary.* All decomposition probabilities $c_C$ are positive, so recombination joins any alleles present in the population into one haplotype. Hence, at an equilibrium, every combination of the present alleles is present. If two loci are fixed, the model is a one-locus model, in which a polymorphic equilibrium would need equal viabilities (paragraph *Minimum number of loci* below). So a polymorphic equilibrium on the boundary has exactly one locus fixed, and it is an equilibrium of the two-locus model on the face where that locus is fixed. For the two-locus model, the equilibrium equations reduce to a quadratic equation for the mean fitness $\bar{w}$, and each root determines at most one equilibrium. We solved these quadratics exactly on all six faces and kept the roots that give positive frequencies. Only two faces carry one, each exactly one: $p^{(1)}$, with allele 1 fixed at locus 1, and $p^{(2)}$, with allele 1 fixed at locus 2.

*(b) Reduction of the interior equations to four unknowns.* Let $p$ be an equilibrium with mean fitness $\bar{w}$. One generation maps $p$ to $p'_g = \frac{w_g R(p)_g}{\bar{w}}$, so at equilibrium $R(p)_g = \frac{\bar{w}\, p_g}{w_g}$ for every $g$. Let $q_\ell$ be the frequency of allele 1 at locus $\ell$, that is, $q_\ell = \sum_{g:\, g_\ell = 1} p_g$. Recombination does not change allele frequencies. Summing this equation over all haplotypes, and over the haplotypes that carry allele 1 at locus $\ell$, therefore gives

$$
1 = \bar{w} \sum_{g} \frac{p_g}{w_g}, \qquad q_\ell = \bar{w} \sum_{g:\, g_\ell = 1} \frac{p_g}{w_g} \qquad (\ell = 1, 2, 3).
$$

Together with $\sum_g p_g = 1$ and the definition of $q_\ell$, these are eight linear equations for the eight frequencies $p_g$. For the viabilities of the example they have exactly one solution, which we checked in exact arithmetic. So every equilibrium is determined by four numbers, $q_1, q_2, q_3$ and $\bar{w}$, and for fixed $\bar{w}$ each $p_g$ is a linear function of $q_1, q_2, q_3$.

The remaining conditions concern pairs and triples of alleles. For two loci $\ell < m$, let $q_{\ell m}$ be the total frequency of the haplotypes that carry allele 1 at both, and let $r_{\ell m}$ be the probability that recombination separates them. Summing over these haplotypes, and taking the entry $g = 111$, gives

$$(1 - r_{\ell m})\, q_{\ell m} + r_{\ell m}\, q_\ell q_m = \bar{w} \sum_{g:\, g_\ell = g_m = 1} \frac{p_g}{w_g},$$

$$c_\emptyset\, p_{111} + c_{1|23}\, q_1 q_{23} + c_{2|13}\, q_2 q_{13} + c_{12|3}\, q_3 q_{12} = \frac{\bar{w}\, p_{111}}{w_{111}}.$$

The sums over all haplotypes, over each allele, over each pair of alleles and the entry $g = 111$ determine a vector of eight frequencies uniquely. So these four equations, together with the eight linear ones, are equivalent to the equilibrium condition. After substituting $p_g$ as a function of $q_1, q_2, q_3$ and $\bar{w}$, the result is four equations, each quadratic in $q_1, q_2, q_3$, with coefficients that are polynomials in $\bar{w}$.

*(c) One equation for the mean fitness.* There are four equations for the four unknowns $q_1, q_2, q_3$ and $\bar{w}$. Eliminating $q_1, q_2, q_3$ gives a polynomial $Q$ in $\bar{w}$, of degree 51 in both cases. The mean fitness of every equilibrium is a root of $Q$, so there are at most 51 candidate values of $\bar{w}$. Moreover, each nonzero root of $Q$ is the mean fitness of at most one solution of the four equations. Part (d) checks the roots of $Q$ one by one. The next two paragraphs give the details.

To compute $Q$, we use a standard elimination (Cox et al., 2015). To turn the four equations into linear ones, we treat each product of the unknowns as a separate unknown and add enough equations to make this linear system overdetermined. Multiply each of the four equations of part (b) by every product of three factors from $1, q_1, q_2, q_3$, such as 1, $q_1$, $q_1 q_2$ or $q_3^3$; there are 20 such products. This gives 80 equations that are linear in the 56 products of at most five such factors. Their $80 \times 56$ coefficient matrix has entries that are polynomials in $\bar{w}$. Let $\bar{w}$ be the mean fitness of an equilibrium. Then the values of the 56 products at that equilibrium form a nonzero solution of the 80 linear equations, so every $56 \times 56$ minor of the coefficient matrix vanishes. Each such minor is a polynomial in $\bar{w}$, and any one of them already gives a condition that every equilibrium satisfies. We computed two of them exactly, by evaluating the integer determinants at enough integer points and interpolating. Their greatest common divisor is $Q$, which keeps fewer roots that belong to no solution than either minor alone.

We now show that each nonzero root of $Q$ gives at most one solution. Every nonzero root of $Q$ is simple, that is, $Q$ vanishes there but its derivative does not. At such a root at least one of the two minors also has a simple root. The derivative of a determinant is a sum of its $55 \times 55$ minors, each multiplied by the derivative of an entry. If the coefficient matrix had rank at most 54 at a root, all these minors would vanish there, and the root would be a double root of every $56 \times 56$ minor. Therefore, at every nonzero root of $Q$, the coefficient matrix has rank at least 55. There are 56 unknowns, so all solutions of the 80 linear equations are multiples of one vector. Each solution of the four equations gives such a vector, whose entry for the product 1 equals 1 and whose entries for $q_1, q_2, q_3$ are the solution itself. Two such vectors are multiples of each other only if they are equal. Hence each nonzero root of $Q$ is the mean fitness of at most one solution.

*(d) The roots of $Q$.* Over the rational numbers, $Q$ factors into $\bar{w}^{14}$, twelve linear factors, six quadratic factors and one factor of degree 13.

- $\bar{w} = 0$ is impossible, since all viabilities are positive.
- Eight linear factors give $\bar{w} = w_g$, the mean fitness of the eight monomorphisms, and one gives $\bar{w} = 1$, the mean fitness of $p^*$. By uniqueness, these roots belong to no other equilibrium. At the other three roots, the only solution of the four equations has infinite allele frequencies, so they do not represent an equilibrium.

- At each root of a quadratic factor, there is a solution with one allele missing, which lies on one of the six faces of part (a); we checked this in exact arithmetic. By uniqueness, no interior equilibrium has this mean fitness.

- The factor of degree 13 has seven real roots. The mean fitness of a population is real, so complex roots are excluded. We enclosed each real root in an interval of width less than $10^{-120}$ and computed the corresponding frequencies in interval arithmetic. In every case at least one frequency is negative, with a guaranteed error bound. So none of these roots belongs to an equilibrium in $\Delta$.

Hence $p^*$ is the only interior equilibrium, and each case has $8 + 2 + 1 = 11$ equilibria in $\Delta$.

**Two monomorphisms are also stable.** By Proposition 5, for both examples in Table 1 the monomorphisms 010 and 111 are sinks (largest multipliers 0.977 and 0.872 in (i), 0.976 and 0.872 in (ii)), and the other six monomorphisms are not. No locus has a dominating allele. So the set of initial frequencies from which the population converges to $p^*$ is only part of $\Delta$.

**Boundary polymorphisms are unstable.** The two boundary polymorphisms $p^{(1)}$ and $p^{(2)}$ found above are, in each case,

| Case | | Present haplotypes | Frequencies | | | | $\mu_{\max}$ |
| --- | --- | --- | --- | --- | --- | --- | --- |
| (i) | $p^{(1)}$ | $100, 101, 110, 111$ | 0.580394 | 0.419602 | $7.66 \times 10^{-7}$ | $3.01 \times 10^{-6}$ | 1.000336 |
| (i) | $p^{(2)}$ | $010, 011, 110, 111$ | 0.538569 | 0.355841 | 0.020689 | 0.084901 | 1.053057 |
| (ii) | $p^{(1)}$ | $100, 101, 110, 111$ | 0.581544 | 0.418455 | $3.21 \times 10^{-7}$ | $1.26 \times 10^{-6}$ | 1.000218 |
| (ii) | $p^{(2)}$ | $010, 011, 110, 111$ | 0.536520 | 0.357567 | 0.020792 | 0.085121 | 1.053470 |

All other frequencies are zero, and $\mu_{\max}$ is the largest multiplier. The values are rounded. Neither equilibrium can be stable. Each has one locus fixed: allele 1 at locus 1 in $p^{(1)}$, and allele 1 at locus 2 in $p^{(2)}$. On the face where that locus is fixed, the model is the two-locus model, and the equilibrium is a two-locus polymorphism. By Theorem 1(ii), it is unstable within its face, and therefore unstable in $\Delta$. It is not in linkage equilibrium, since the viabilities are not all equal, so by Section S6, it has one multiplier within its face greater than one and two smaller than one: it is a saddle.

**Basins on a section through $p^*$ (numerical).** Figure 1 of the main text shows where populations end up after starting on a two-dimensional section through $p^*$. For $a, b > 0$ with $a + b < 1$, the initial state has $p_{010} = a$, $p_{111} = b$, and $p_g = \frac{(1-a-b)\, p_g^*}{1-p_{010}^*-p_{111}^*}$ for the other six haplotypes. The axes show $\log_{10} a$ and $\log_{10} b$ from $-7$ to 0. Each initial state was iterated using the full eight-haplotype map $T$ in double precision. It was assigned to $p^*$ once every frequency was within relative error $10^{-6}$ of $p^*$, and again after 5,000 further generations. It was assigned to 010 or 111 once it entered a region that an exact computation shows to lie in the basin around that monomorphism. Every orbit was assigned within $2 \times 10^7$ generations. We classified a $168 \times 168$ grid of cells, then reclassified on a grid twice as fine the cells whose neighbors carried a different label, three times in all. The finest spacing is $\frac{7}{1344}$ in each $\log_{10}$ coordinate; cells that were not refined keep the label of their parent. These are numerical observations. Orbits leave the section after one generation, and neither boundary saddle lies on it. Whether almost every interior population converges to $p^*$, 010, or 111 remains an open question.

**Linkage disequilibrium at $p^*$.** Let $q_\ell$ be the frequency of allele 1 at locus $\ell$, and $q_{\ell m}$ the total frequency of the haplotypes that carry allele 1 at both loci $\ell$ and $m$. The pairwise disequilibria are $D_{\ell m} = q_{\ell m} - q_\ell q_m$, and the three-locus disequilibrium is (Feldman et al., 1974)

$$D_{123} = p_{111} - q_1 D_{23} - q_2 D_{13} - q_3 D_{12} - q_1 q_2 q_3,$$

where $p_{111}$ is the frequency of haplotype 111. At $p^*$, the allele frequencies are $q_1 = 0.97752$, $q_2 = 0.00150$ and $q_3 = 0.32549$, and

$$D_{12} = -1.22 \times 10^{-3}, \qquad D_{13} = 9.70 \times 10^{-5}, \qquad D_{23} = 5.18 \times 10^{-5}, \qquad D_{123} = 4.79 \times 10^{-5}.$$

Let $D'_{\ell m} = \dfrac{D_{\ell m}}{D^{\max}_{\ell m}}$, where $D^{\max}_{\ell m}$, the largest value of $|D_{\ell m}|$ possible for the given allele frequencies, is $\min\{q_\ell(1 - q_m), (1 - q_\ell)q_m\}$ if $D_{\ell m} > 0$ and $\min\{q_\ell q_m, (1 - q_\ell)(1 - q_m)\}$ if $D_{\ell m} < 0$ (Lewontin, 1964). Then $D'_{12} = -0.83$, $D'_{13} = 0.013$ and $D'_{23} = 0.051$. Thus disequilibrium is concentrated between the tightly linked loci 1 and 2.

**Persistence.** The equilibria of $T$ in $\Delta$ are the zeros of $T - I$ in $\Delta$. In the coordinates $p_0, \ldots, p_6$, with $p_7 = 1 - \sum_{i<7} p_i$, the derivative of $T - I$ at $p^*$ is $B - I$, where $B$ is the derivative of $T$ at $p^*$. This matrix is invertible, since 1 is not an eigenvalue of $B$. By the implicit function theorem (Fact S3.7), the equilibrium moves smoothly under small changes of the viabilities and of the recombination parameters, $(r_{12}, r_{23})$ in (i) and $(r_{12}, r_{23}, d)$ in (ii). By Fact S3.4, its multipliers stay inside the unit circle, and it stays positive. So the conclusion of the example is robust.

**How the example was found.** The example was not found by random sampling. When equilibria and recombination parameters were sampled at random and the viabilities were set to $w_g = \dfrac{p^*_g}{R(p^*)_g}$, no stable equilibrium was found, in agreement with Novak and Barton (2017). We therefore minimized the largest modulus of the multipliers numerically over $p^*$ and the recombination parameters until it fell below one. This search was in floating point and gave approximate values. We replaced them by nearby rational numbers, $p^*$ with five decimal places and $r_{12}$ and $r_{23}$ with two. These rational numbers are the data of Step 1, and they define the example. Having found the example in this way, we verified it independently by the exact computation of Steps 2–4. This computation starts from the rational data of Step 1 alone and uses no output of the search. So the search and the rounding only chose the example; they do not enter the certificate. By the persistence argument above, the parameters with a stable interior equilibrium form an open set, so this set has positive measure. We have no estimate of its size.

**Genetic drift.** To ask how large the basin is relative to random genetic drift, we simulated the haploid Wright–Fisher model. In each generation the frequencies are mapped to $T(p)$ by recombination and selection, and $N$ haploid offspring are then drawn from the multinomial distribution with probabilities $T(p)$. Let $\mu$ be the multiplier of largest modulus. The relaxation time, namely the number of generations over which a small perturbation decays by a factor of about $e$, is $\dfrac{1}{1 - |\mu|}$. Each replicate starts at $p^*$ and runs for $3 \times 10^6$ generations, about 65 and 90 relaxation times in (i) and (ii). A replicate is counted as having lost the polymorphism when a locus becomes monomorphic or when $\max_g |\sqrt{p_g} - \sqrt{p^*_g}|$ exceeds 0.3, after which the population moves to a monomorphism. With 200 replicates per population size, the fraction of replicates that kept the polymorphism was

| $\log_{10} N$ | 8.0 | 8.25 | 8.5 | 8.75 | 9.0 | 9.5 |
| --- | --- | --- | --- | --- | --- | --- |
| (i) no interference | 0% | 0% | 6.5% | 83.0% | 100% | 100% |
| (ii) interference | 0% | 0% | 4.5% | 83.0% | 100% | 100% |

Below $N \approx 5 \times 10^8$ drift carries the population out of the basin within the simulated time; above $N = 10^9$ the polymorphism was kept in every replicate.

**All equilibria can be taken hyperbolic.** Theorem 1(iii) assumes that all equilibria are hyperbolic, but the certificate above examines only $p^*$. We show that the example does not rely on a nonhyperbolic equilibrium elsewhere.

If a multiplier $\mu$ lies on the unit circle, then $\bar{\mu} = \mu^{-1}$ is also a multiplier. Let $B$ be the derivative of the generation map at the equilibrium, in the coordinates $p_0, \ldots, p_6$, with $p_7 = 1 - \sum_{i<7} p_i$; it is a $7 \times 7$ matrix whose eigenvalues are the multipliers. Then the characteristic polynomial $\det(\lambda I - B)$, of degree 7, and $\lambda^7 \det(\lambda^{-1} I - B)$ share a root, and their resultant vanishes (Fact S3.6). Fix a face of $\Delta$ and an equilibrium $p$ in its relative interior. Since $p$ is an equilibrium, $S_w(R(p)) = p$, so the viabilities of the present haplotypes are $w_g = \sigma \dfrac{p_g}{R(p)_g}$, with $\sigma$ the mean fitness. So all parameters are determined by $p$, $\sigma$, the viabilities of the absent haplotypes, and the recombination parameters, and we use these as variables. The resultant is a rational function of them, so its zero set is null unless it vanishes identically, and so is the image of this set in parameter space (Fact S3.8(b),(e)). It does not vanish identically on any face. In the interior, the certified example has no multiplier on the unit circle. On the boundary, recombination makes the present haplotypes a product $\mathcal{S}_1 \times \mathcal{S}_2 \times \mathcal{S}_3$ of allele sets, so, with distinct viabilities, a boundary equilibrium is a vertex or an equilibrium of a two-locus model on a face. A vertex has no multipliers within its face. At an equilibrium of a two-locus model, the multipliers within the face are positive and different from one (Section S6). The other multipliers belong to perturbations that introduce absent haplotypes. Such a haplotype $h$ is rare, so to first order its frequency after one generation is $\dfrac{w_h}{\bar{w}}$ times its frequency after recombination, where $\bar{w}$ is the mean fitness at the equilibrium. Neither $\bar{w}$ nor the dynamics within the face involve the viabilities of absent haplotypes. So, if we multiply these viabilities by a common factor $\alpha > 0$, the multipliers within the face are unchanged, and each of the other multipliers is multiplied by $\alpha$. A multiplier $\nu \neq 0$ becomes $\alpha\nu$, which lies on the unit circle only for $\alpha = \dfrac{1}{|\nu|}$. So for all but finitely many $\alpha$, no multiplier lies on the unit circle. Hence the parameters with a nonhyperbolic equilibrium form a null set. The parameters with a stable interior equilibrium form an open set (Persistence), which has positive measure. Removing the null set from it leaves a set of positive measure, and at every parameter in this set, every equilibrium is hyperbolic and an interior equilibrium is stable.

**Minimum number of loci.** At one locus, $p_i(t) \propto p_i(0) w_i^t$. An equilibrium with two or more alleles requires equal viabilities among them and lies on a continuum of equilibria, so it is not stable. For two loci, Theorem 1(ii) excludes stable polymorphisms. The example provides them at three loci. Hence three is the minimum number of loci that may support a stable polymorphism.

### S10 Proof of Theorem 2

**Idea.** Under linkage equilibrium the allele-frequency map $T^{\mathrm{LE}}$ increases mean fitness (Fact S3.11), so orbits converge to equilibria. At a polymorphic equilibrium, the sum of the multipliers within its face equals their number; so they cannot all lie inside the closed unit disk unless they all equal one, which genericity excludes. So every polymorphic equilibrium has a multiplier outside the unit circle, and, as for two loci, only a null set of initial states converges to such equilibria. The map $T^{\mathrm{LE}}$ need not be invertible, so we use a version of the stable manifold theorem that does not require invertibility.

**Faces and equilibria.** Recall that $\pi_{\ell a}$ is the frequency of allele $a$ in the set $\mathcal{A}_\ell$ of alleles at locus $\ell$, and that $\pi$ ranges over $\mathcal{P} = \Delta(\mathcal{A}_1) \times \cdots \times \Delta(\mathcal{A}_L)$, where $\Delta(\mathcal{A}_\ell)$ is the set of allele-frequency vectors at locus $\ell$ (Section S2). At each locus $\ell$, choose a nonempty set $\mathcal{S}_\ell \subseteq \mathcal{A}_\ell$ of alleles, and write $\mathcal{S} = (\mathcal{S}_1, \ldots, \mathcal{S}_L)$. Let $\Delta(\mathcal{S}_\ell)$ be the set of allele-frequency vectors at locus $\ell$ in which every allele outside $\mathcal{S}_\ell$ has frequency zero, that is, $\Delta(\mathcal{S}_\ell) = \{\pi_\ell \in \Delta(\mathcal{A}_\ell) : \pi_{\ell a} = 0 \text{ for all } a \notin \mathcal{S}_\ell\}$, and let $F_{\mathcal{S}} = \Delta(\mathcal{S}_1) \times \cdots \times \Delta(\mathcal{S}_L)$. This is the face of $\mathcal{P}$ in which only the alleles in $\mathcal{S}_1, \ldots, \mathcal{S}_L$ occur. Its relative interior, $\operatorname{relint} F_{\mathcal{S}}$, consists of the states in which every allele of every $\mathcal{S}_\ell$ is present, that is, $\operatorname{relint} F_{\mathcal{S}} = \{\pi \in F_{\mathcal{S}} : \pi_{\ell a} > 0 \text{ for all } \ell \text{ and all } a \in \mathcal{S}_\ell\}$. The face has dimension $n_{\mathcal{S}} = \sum_\ell (|\mathcal{S}_\ell| - 1)$. Its tangent space $\mathcal{T}_{\mathcal{S}}$ consists of the small changes of $\pi$ that stay in the face and keep the allele frequencies at each locus summing to one. Absent alleles stay absent, so the allele-frequency map $T^{\mathrm{LE}}$ of equation (S2) maps each face into itself.

Let $w_g$ be the viability of haplotype $g$, and $w = (w_g)$ the vector of all viabilities. By equation (S2), under linkage equilibrium the mean fitness is $\bar{w}(\pi) = \sum_g w_g \prod_m \pi_{m g_m}$. Each term of this sum contains exactly one frequency from locus $\ell$, namely $\pi_{\ell g_\ell}$. Grouping the terms by the allele $a = g_\ell$ gives

$$\bar{w}(\pi) = \sum_a \pi_{\ell a} \sum_{g:\, g_\ell = a} w_g \prod_{m \neq \ell} \pi_{m g_m}.$$

The inner sum is the marginal fitness of equation (S2), that is,

$$\bar{w}_\ell(a) = \frac{\partial \bar{w}}{\partial \pi_{\ell a}} = \sum_{g:\, g_\ell = a} w_g \prod_{m \neq \ell} \pi_{m g_m}. \tag{S11}$$

It contains no frequency from locus $\ell$, so it does not depend on $\pi_\ell$, and the display says that

$$\sum_a \pi_{\ell a} \bar{w}_\ell(a) = \bar{w}.$$

Let $\pi^* \in \operatorname{relint} F_{\mathcal{S}}$. Since $T^{\mathrm{LE}}(\pi)_{\ell a} = \pi_{\ell a} \dfrac{\bar{w}_\ell(a)}{\bar{w}}$, $\pi^*$ is an equilibrium if and only if

$$\bar{w}_\ell(a) = \bar{w}(\pi^*) \qquad \text{for all } \ell \text{ and all } a \in S_\ell : \tag{S12}$$

every allele present at a locus has the same marginal fitness.

**Definition S10.1** (Genericity condition)**.** Every equilibrium $\pi^*$ lies in $\operatorname{relint} F_{\mathcal{S}}$ for exactly one face, the one in which $\mathcal{S}_\ell$ is the set of alleles present at locus $\ell$. It is *nondegenerate* if 1 is not an eigenvalue of $DT^{\mathrm{LE}}(\pi^*)|_{\mathcal{T}_{\mathcal{S}}}$, the derivative of $T^{\mathrm{LE}}$ at $\pi^*$ applied to small changes in $\mathcal{T}_{\mathcal{S}}$. The viabilities satisfy the genericity condition **(G)** if

(a) no two neighbors, haplotypes that differ at exactly one locus, have equal viability, and

(b) every equilibrium with two or more alleles at some locus is nondegenerate.

**Lemma S10.2** (Genericity)**.** **(G)** holds for almost every viability vector $w$, that is, the $w$ for which **(G)** fails form a null set (Section S2). Under **(G)**, $T^{\mathrm{LE}}$ has finitely many equilibria.

*Proof. Condition **(G)**(a) holds for almost every $w$.* It fails exactly when $w_g = w_h$ for some pair of neighbors $g$ and $h$. Each such equation defines a hyperplane, the zero set of the nonzero polynomial $w_g - w_h$, which is null (Fact S3.8(e)). There are finitely many pairs of neighbors, so the viabilities that violate **(G)**(a) form a null set (Fact S3.8(a)).

*Equilibria on a face as zeros of a map.* Fix a face $F_{\mathcal{S}}$ with $n_{\mathcal{S}} \geq 1$, and let $\Psi(\pi, w) = T^{\mathrm{LE}}(\pi) - \pi$ be the change of the allele frequencies in one generation. By equation (S2), its entries are

$$\Psi_{\ell a}(\pi, w) = T^{\mathrm{LE}}(\pi)_{\ell a} - \pi_{\ell a} = \pi_{\ell a} \frac{\bar{w}_\ell(a)}{\bar{w}} - \pi_{\ell a} = \pi_{\ell a} \, \frac{\bar{w}_\ell(a) - \bar{w}}{\bar{w}}, \qquad a \in \mathcal{S}_\ell.$$

At each locus these entries sum to zero, because $\sum_a \pi_{\ell a} \bar{w}_\ell(a) = \bar{w}$ and $\sum_a \pi_{\ell a} = 1$. So on the face, $\Psi$ maps the $n_{\mathcal{S}}$ free frequencies to a change in $\mathcal{T}_{\mathcal{S}}$, which also has dimension $n_{\mathcal{S}}$. The zeros of $\Psi$ in $\operatorname{relint} F_{\mathcal{S}}$ are the equilibria there. An equilibrium $\pi^*$ is nondegenerate if 1 is not an eigenvalue of $DT^{\mathrm{LE}}(\pi^*)|_{\mathcal{T}_{\mathcal{S}}}$, that is, if no nonzero $v \in \mathcal{T}_{\mathcal{S}}$ has $DT^{\mathrm{LE}} \, v = v$. Since $D\Psi = DT^{\mathrm{LE}} - I$, this means that $D\Psi \, v = 0$ only for $v = 0$. A linear map from $\mathcal{T}_{\mathcal{S}}$ to itself with this property is invertible, so $\pi^*$ is nondegenerate exactly when $D\Psi(\pi^*)$ is invertible on $\mathcal{T}_{\mathcal{S}}$. Hence the nondegenerate equilibria in $\operatorname{relint} F_{\mathcal{S}}$ are exactly the regular zeros of $\Psi$ there (Fact S3.9).

*The derivative with respect to $w$ is surjective.* We perturb the viabilities by additive allelic effects. Let $\beta = (\beta_{mb})$ have one entry for each allele $b$ at each locus $m$, the effect of that allele. The perturbation changes the viability of each haplotype $g$ from $w_g$ to $w_g + \delta w_g$, where $\delta w_g$ is the sum of the effects of the alleles that $g$ carries, that is,

$$\delta w_g = \sum_{m,b} \beta_{mb} \mathbf{1}[g_m = b],$$

and $\mathbf{1}[g_m = b]$ is one if $g$ carries allele $b$ at locus $m$ and zero otherwise. We write $\delta w = (\delta w_g)$ for the vector of these changes. Inserting the perturbed viabilities $w + \delta w$ into equation (S11), the marginal fitness $\bar{w}_\ell(a)$ changes by

$$\sum_{g:\, g_\ell = a} \; \sum_{m,b} \beta_{mb} \mathbf{1}[g_m = b] \prod_{m' \neq \ell} \pi_{m' g_{m'}}.$$

We evaluate the terms with $m = \ell$ and those with $m \neq \ell$ separately. For $m = \ell$, every $g$ in the sum has $g_\ell = a$, so $\mathbf{1}[g_\ell = b]$ is one exactly when $b = a$, and

$$\sum_{g:\, g_\ell = a} \; \sum_b \beta_{\ell b} \mathbf{1}[g_\ell = b] \prod_{m' \neq \ell} \pi_{m' g_{m'}} = \beta_{\ell a} \sum_{g:\, g_\ell = a} \; \prod_{m' \neq \ell} \pi_{m' g_{m'}} = \beta_{\ell a} \prod_{m' \neq \ell} \; \sum_c \pi_{m' c} = \beta_{\ell a}.$$

For $m \neq \ell$, the indicator keeps the haplotypes with $g_m = b$, whose factor at locus $m$ is $\pi_{mb}$:

$$\begin{aligned} \sum_{g:\, g_\ell = a} \; \sum_b \beta_{mb} \mathbf{1}[g_m = b] \prod_{m' \neq \ell} \pi_{m' g_{m'}} &= \sum_b \beta_{mb} \sum_{g:\, g_\ell = a,\; g_m = b} \; \prod_{m' \neq \ell} \pi_{m' g_{m'}} \\ &= \sum_b \beta_{mb} \, \pi_{mb} \prod_{m' \neq \ell, m} \; \sum_c \pi_{m' c} = \sum_b \beta_{mb} \, \pi_{mb}. \end{aligned}$$

In both cases the last step uses $\sum_c \pi_{m' c} = 1$. Hence $\bar{w}_\ell(a)$ changes by

$$\delta \bar{w}_\ell(a) = \beta_{\ell a} + \sum_{m \neq \ell} \sum_b \beta_{mb} \pi_{mb}.$$

The mean fitness is $\bar{w} = \sum_a \pi_{\ell a} \bar{w}_\ell(a)$, so it changes by

$$\delta \bar{w} = \sum_a \pi_{\ell a} \, \delta \bar{w}_\ell(a) = \sum_a \pi_{\ell a} \beta_{\ell a} + \sum_{m \neq \ell} \sum_b \beta_{mb} \pi_{mb}.$$

The terms of the other loci are the same in both changes, so

$$\delta \bar{w}_\ell(a) - \delta \bar{w} = \beta_{\ell a} - \sum_b \pi_{\ell b} \beta_{\ell b}.$$

Now let $\pi^* \in \operatorname{relint} F_{\mathcal{S}}$ be an equilibrium, so that $\bar{w}_\ell(a) - \bar{w} = 0$ for $a \in \mathcal{S}_\ell$ (equation (S12)). In the entry $\Psi_{\ell a} = \pi_{\ell a} \dfrac{\bar{w}_\ell(a) - \bar{w}}{\bar{w}}$, the numerator changes by $\pi^*_{\ell a}\big(\delta\bar{w}_\ell(a) - \delta\bar{w}\big)$ and the denominator by $\delta\bar{w}$, so the entry changes by

$$\frac{\pi^*_{\ell a}\big(\delta\bar{w}_\ell(a) - \delta\bar{w}\big)\,\bar{w} - \pi^*_{\ell a}\big(\bar{w}_\ell(a) - \bar{w}\big)\,\delta\bar{w}}{\bar{w}^2} = \frac{\pi^*_{\ell a}}{\bar{w}}\Big(\beta_{\ell a} - \sum_b \pi^*_{\ell b}\beta_{\ell b}\Big).$$

We show that for every $u \in \mathcal{T}_{\mathcal{S}}$, some $\beta$ changes each $\Psi_{\ell a}$ by exactly $u_{\ell a}$. Given $u$, take $\beta_{\ell a} = \dfrac{\bar{w}\, u_{\ell a}}{\pi^*_{\ell a}}$ for $a \in \mathcal{S}_\ell$ and all other entries of $\beta$ zero. Then $\sum_b \pi^*_{\ell b}\beta_{\ell b} = \bar{w}\sum_b u_{\ell b} = 0$, because the entries of $u \in \mathcal{T}_{\mathcal{S}}$ sum to zero at each locus, and $\Psi_{\ell a}$ changes by exactly $u_{\ell a}$. So the derivative of $\Psi$ with respect to $w$ is surjective at every zero in $\operatorname{relint} F_{\mathcal{S}}$. By Fact S3.9, with $w$ as the parameter, for almost every $w$ all zeros of $\Psi$ in $\operatorname{relint} F_{\mathcal{S}}$ are regular. That is, on each face $F_{\mathcal{S}}$, the set of viability vectors $w$ for which some equilibrium in $\operatorname{relint} F_{\mathcal{S}}$ is degenerate is a null set. There are finitely many faces, and a finite union of null sets is null (Fact S3.8(a)). So the $w$ that violate **(G)**(b) form a null set.

*Under **(G)**, the equilibria are finitely many.* The equilibria in $\operatorname{relint} F_{\mathcal{S}}$ are the solutions of the equations $\Psi_{\ell a} = \pi_{\ell a} \dfrac{\bar{w}_\ell(a) - \bar{w}}{\bar{w}} = 0$, $a \in \mathcal{S}_\ell$, with $\pi_{\ell a} > 0$. Multiplying each equation by $\bar{w} > 0$ does not change its solutions and gives the polynomial equation $\pi_{\ell a}\big(\bar{w}_\ell(a) - \bar{w}\big) = 0$. So the equilibria in $\operatorname{relint} F_{\mathcal{S}}$ form a semialgebraic set. Under **(G)**(b) every equilibrium in $\operatorname{relint} F_{\mathcal{S}}$ is nondegenerate, and we showed at the start of this proof that the nondegenerate equilibria there are exactly the regular zeros of $\Psi$. Regular zeros are isolated (Fact S3.9), so there are finitely many (Fact S3.10). There are finitely many faces, and the vertices are single equilibria. $\square$

**Lemma S10.3** (Trace identity)**.** Under **(G)**, every equilibrium $\pi^* \in \operatorname{relint} F_{\mathcal{S}}$ with $n_{\mathcal{S}} \geq 1$ has a multiplier of modulus greater than one, both within $\mathcal{T}_{\mathcal{S}}$ and on the full tangent space of $\mathcal{P}$.

*Proof.* *The ambient Jacobian.* Recall from Definition S10.1 that $DT^{\mathrm{LE}}(\pi^*)|_{\mathcal{T}_{\mathcal{S}}}$ is the derivative of $T^{\mathrm{LE}}$ at $\pi^*$ applied to small changes in $\mathcal{T}_{\mathcal{S}}$. It is a linear map from $\mathcal{T}_{\mathcal{S}}$ to $\mathcal{T}_{\mathcal{S}}$: it sends a small change $v \in \mathcal{T}_{\mathcal{S}}$ of the allele frequencies to the resulting change $DT^{\mathrm{LE}}(\pi^*)v$ of $T^{\mathrm{LE}}$. We need its trace. The formula $T^{\mathrm{LE}}_{\ell a} = \dfrac{\pi_{\ell a}\bar{w}_\ell(a)}{\bar{w}}$ makes sense for all positive $\pi_{\ell a}$, $a \in \mathcal{S}_\ell$, also when $\sum_a \pi_{\ell a} \neq 1$. So it defines a map $T^{\mathrm{LE}}$ from all vectors $(\pi_{\ell a})$, $a \in \mathcal{S}_\ell$, with positive entries to vectors of the same size. Let $J$ be its Jacobian matrix at $\pi^*$, the matrix of first derivatives $\dfrac{\partial T^{\mathrm{LE}}_{\ell a}}{\partial \pi_{mb}}$. For a vector $v = (v_{\ell a}) \in \mathcal{T}_{\mathcal{S}}$, $Jv = DT^{\mathrm{LE}}(\pi^*)v$. So $DT^{\mathrm{LE}}(\pi^*)|_{\mathcal{T}_{\mathcal{S}}}$ is $J$ restricted to $\mathcal{T}_{\mathcal{S}}$, which we write $J|_{\mathcal{T}_{\mathcal{S}}}$. The trace of $J$ is the sum of its diagonal entries, which we compute below. The identity $\sum_a T^{\mathrm{LE}}_{\ell a} \equiv 1$ holds for all $\pi$, because $\sum_a \pi_{\ell a}\bar{w}_\ell(a) = \bar{w}$. Differentiating this identity in a direction $u$ gives $\sum_a (Ju)_{\ell a} = 0$ at each locus, so $J$ maps every vector into $\mathcal{T}_{\mathcal{S}}$.

Extend a basis of $\mathcal{T}_{\mathcal{S}}$ to a basis of all vectors $(v_{\ell a})$. Since $J$ maps every vector into $\mathcal{T}_{\mathcal{S}}$, in this basis $J = \begin{pmatrix} J|_{\mathcal{T}_{\mathcal{S}}} & * \\ 0 & 0 \end{pmatrix}$, so $\operatorname{tr} J = \operatorname{tr} J|_{\mathcal{T}_{\mathcal{S}}}$.

*The diagonal.* Differentiate $T^{\mathrm{LE}}_{\ell a} = \dfrac{\pi_{\ell a}\bar{w}_\ell(a)}{\bar{w}}$ with respect to $\pi_{\ell a}$. By equation (S11), $\bar{w}_\ell(a)$ contains no frequency from locus $\ell$, so when $\pi_{\ell a}$ changes, the numerator $\pi_{\ell a}\bar{w}_\ell(a)$ changes at rate $\bar{w}_\ell(a)$. Also by equation (S11), the denominator $\bar{w}$ changes at rate $\dfrac{\partial \bar{w}}{\partial \pi_{\ell a}} = \bar{w}_\ell(a)$. Hence

$$\left.\frac{\partial T^{\mathrm{LE}}_{\ell a}}{\partial \pi_{\ell a}}\right|_{\pi = \pi^*} = \left.\frac{\bar{w}_\ell(a)\,\bar{w} - \pi_{\ell a}\bar{w}_\ell(a)\,\bar{w}_\ell(a)}{\bar{w}^2}\right|_{\pi = \pi^*} = 1 - \pi^*_{\ell a},$$

where the last step uses $\bar{w}_\ell(a) = \bar{w}$, which holds for every $a \in \mathcal{S}_\ell$ by equation (S12) because $\pi^* \in \operatorname{relint} F_{\mathcal{S}}$ (Novak and Barton, 2017, Lemma C2). Since $\sum_{a \in \mathcal{S}_\ell} \pi^*_{\ell a} = 1$, summing over $a \in \mathcal{S}_\ell$

and then over $\ell$ gives

$$\operatorname{tr} J = \sum_{\ell} \sum_{a \in \mathcal{S}_\ell} (1 - \pi^*_{\ell a}) = \sum_{\ell} (|\mathcal{S}_\ell| - 1) = n_{\mathcal{S}}.$$

Hence $\operatorname{tr} J|_{\mathcal{T}_{\mathcal{S}}} = \operatorname{tr} J = n_{\mathcal{S}}$.

*A multiplier outside the unit disk.* $J|_{\mathcal{T}_{\mathcal{S}}}$ has $n_{\mathcal{S}}$ eigenvalues, summing to $n_{\mathcal{S}}$. If all had modulus at most one, their real parts would be at most one and sum to $n_{\mathcal{S}}$, so all would equal one, contradicting **(G)**(b). The face $F_{\mathcal{S}}$ is invariant, so the derivative on the full tangent space is block triangular with $J|_{\mathcal{T}_{\mathcal{S}}}$ as a diagonal block, and the same multiplier appears there. $\square$

**Lemma S10.4** (Center-stable sets are null)**.** Let $f$ be continuously differentiable near a fixed point $q \in \mathbb{R}^n$, and let $Df(q)$ have an eigenvalue of modulus greater than one. For a neighborhood $\mathcal{O}$ of $q$, the *center-stable set* of $q$ in $\mathcal{O}$ is the set of points whose orbits stay in $\mathcal{O}$ forever,

$$W = \{x : f^t(x) \in \mathcal{O} \text{ for all } t \geq 0\}.$$

Then $q$ has a neighborhood $\mathcal{O}$ for which $W$ is null.

*Proof.* This is the standard cone argument behind the Hadamard–Perron theorem (Katok and Hasselblatt, 1995, §6.2), included because it requires no invertibility.

*Splitting.* Let $A = Df(q)$. Let $E^u$ (u for unstable) be the sum of the generalized eigenspaces of $A$ for eigenvalues of modulus greater than one, and $E^s$ the sum of those for the other eigenvalues, of modulus at most one, so $\mathbb{R}^n = E^u \oplus E^s$, $E^u \neq \{0\}$, and $\dim E^s \leq n - 1$. Choose $1 < \nu < \mu$ such that all eigenvalues on $E^u$ have modulus greater than $\mu$; those on $E^s$ have modulus at most $1 < \nu$. By Fact S3.4(b) there are a norm $\|\cdot\|_u$ on $E^u$ and a norm $\|\cdot\|_s$ on $E^s$ with $\|Ax\|_u \geq \mu\|x\|_u$ for $x \in E^u$ and $\|Ax\|_s \leq \nu\|x\|_s$ for $x \in E^s$. Every $z \in \mathbb{R}^n$ splits uniquely as $z = z_u + z_s$ with $z_u \in E^u$ and $z_s \in E^s$, and we define a norm on $\mathbb{R}^n$ by the larger part, $\|z\| = \max(\|z_u\|_u, \|z_s\|_s)$. On $E^u$ it equals $\|\cdot\|_u$, and on $E^s$ it equals $\|\cdot\|_s$, so below we write $\|\cdot\|$ for all three.

*Cone invariance.* Fix $\epsilon < \frac{1}{4}(\mu - \nu)$. The map $x \mapsto Ax$ is linear, so its derivative at every $x$ is $A = Df(q)$, and the derivative of $f - A$ at $x$ is $Df(x) - Df(q)$. This is continuous in $x$ and zero at $x = q$. So there is a ball $\mathcal{O}$ around $q$ on which this derivative has operator norm at most $\epsilon$, and since $\mathcal{O}$ is convex, the mean value inequality gives $\|(f - A)(y) - (f - A)(x)\| \leq \epsilon\|y - x\|$ for $x, y \in \mathcal{O}$.

Let $\mathcal{K} = \{z : \|z_u\| \geq \|z_s\|\}$, the cone of vectors whose part in $E^u$ is at least as large as their part in $E^s$. Let $x, y \in \mathcal{O}$ with $z = y - x \in \mathcal{K}$, and let $e = (f - A)(y) - (f - A)(x)$. Since $A$ is linear, $Ay - Ax = Az$, so

$$f(y) - f(x) = Az + e.$$

By the inequality above, $\|e\| \leq \epsilon\|z\|$, and since $z \in \mathcal{K}$, $\|z\| = \max(\|z_u\|, \|z_s\|) = \|z_u\|$. So $\|e\| \leq \epsilon\|z_u\|$. Since $A$ maps $E^u$ and $E^s$ into themselves, $(Az + e)_u = Az_u + e_u$ and $(Az + e)_s = Az_s + e_s$. Both parts of $e$ satisfy $\|e_u\|, \|e_s\| \leq \|e\| \leq \epsilon\|z_u\|$. By the triangle inequality, the choice of the norms, and $\|z_s\| \leq \|z_u\|$ for $z \in \mathcal{K}$,

$$\begin{aligned}
\|(Az + e)_u\| &\geq \|Az_u\| - \|e_u\| \geq \mu\|z_u\| - \epsilon\|z_u\| = (\mu - \epsilon)\|z_u\|, \\
\|(Az + e)_s\| &\leq \|Az_s\| + \|e_s\| \leq \nu\|z_s\| + \epsilon\|z_u\| \leq (\nu + \epsilon)\|z_u\|.
\end{aligned}$$

Since $\epsilon < \frac{1}{4}(\mu - \nu)$, we have $\mu - \epsilon > \nu + \epsilon$, so the part of $f(y) - f(x)$ in $E^u$ is at least as large as its part in $E^s$, that is, $f(y) - f(x) \in \mathcal{K}$. Moreover, its part in $E^u$ has norm at least $(\mu - \epsilon)\|z_u\|$, where $\mu - \epsilon > \nu + \epsilon > \nu > 1$ by the choice $1 < \nu < \mu$.

*$W$ is a Lipschitz graph.* Recall that the center-stable set of $q$ in the ball $\mathcal{O}$ chosen above is $W = \{x : f^t(x) \in \mathcal{O} \text{ for all } t \geq 0\}$. We show that $W$ is null. If $x, y \in W$ are distinct with $y - x \in \mathcal{K}$, then by induction $f^t(y) - f^t(x) \in \mathcal{K}$ and $\|(f^t(y) - f^t(x))_u\| \geq (\mu - \epsilon)^t\|(y - x)_u\| \to \infty$,

which is impossible because both orbits stay in the bounded set $\mathcal{O}$. Hence two points of $W$ never differ by a vector of $\mathcal{K}$: if $x, y \in W$, then $\|y_u - x_u\| < \|y_s - x_s\|$ or $x = y$. So $W$ is the graph of a 1-Lipschitz map from a subset of $E^s$ to $E^u$, and it is null by Fact S3.8(c). □

*Proof of Theorem 2.* Assume **(G)**, which holds for almost every $w$ by Lemma S10.2. Let $\pi_0 \in \mathcal{P}$ be the initial allele frequencies, and $\pi_t = (T^{\mathrm{LE}})^t(\pi_0)$ the allele frequencies in generation $t$.

*(i) Convergence.* $\bar{w}$ is a homogeneous polynomial with positive coefficients, so by Fact S3.11, $\bar{w}(T^{\mathrm{LE}}(\pi)) > \bar{w}(\pi)$ unless $T^{\mathrm{LE}}(\pi) = \pi$. Apply Fact S3.12 with $F = T^{\mathrm{LE}}$, $X = \mathcal{P}$, and $V = \bar{w}$: the set $\mathcal{P}$ is compact, $\bar{w}$ is continuous, and $\bar{w}(T^{\mathrm{LE}}(\pi)) \geq \bar{w}(\pi)$. So $\bar{w}$ is constant on $\omega(\pi_0)$, and $T^{\mathrm{LE}}(\omega(\pi_0)) = \omega(\pi_0)$. Let $\pi \in \omega(\pi_0)$. Then $T^{\mathrm{LE}}(\pi) \in \omega(\pi_0)$ as well, so $\bar{w}(T^{\mathrm{LE}}(\pi)) = \bar{w}(\pi)$, and by the strict inequality above, $T^{\mathrm{LE}}(\pi) = \pi$. So every point of $\omega(\pi_0)$ is an equilibrium.

Next, the change in one generation, $\|T^{\mathrm{LE}}(\pi_t) - \pi_t\|$, tends to zero. Suppose it does not. Then there are $\delta > 0$ and infinitely many $t$ with $\|T^{\mathrm{LE}}(\pi_t) - \pi_t\| \geq \delta$. Since $\mathcal{P}$ is compact, these $\pi_t$ have a subsequence that converges to some $\pi$, and $\pi \in \omega(\pi_0)$. Since $T^{\mathrm{LE}}$ is continuous, $\|T^{\mathrm{LE}}(\pi) - \pi\| \geq \delta$, so $\pi$ is not an equilibrium. This contradicts the previous paragraph.

An $\omega$-limit set of a sequence with steps tending to zero is connected: if it split into two disjoint closed pieces, the sequence would have to pass between their neighborhoods infinitely often with steps bounded below. By Lemma S10.2 the equilibria are finitely many, so the connected set $\omega(\pi_0)$ is a single point, and the orbit converges.

*(ii) Instability.* This is Lemma S10.3.

*(iii) Almost every orbit converges to a monomorphism.* To refer to $\det DT^{\mathrm{LE}}$, we need independent coordinates on $\mathcal{P}$. Let $\mathcal{A}_\ell$ be the set of alleles at locus $\ell$, and use allele 0 at each locus. Since the frequencies at each locus sum to one, $\pi_{\ell 0} = 1 - \sum_{a \neq 0} \pi_{\ell a}$. So $\pi$ is determined by the frequencies $\pi_{\ell a}$ with $a \neq 0$. There are $k = \sum_\ell (|\mathcal{A}_\ell| - 1)$ of them. We view $T^{\mathrm{LE}}$ as a map that sends these $k$ frequencies to the corresponding $k$ entries $T^{\mathrm{LE}}(\pi)_{\ell a}$, $a \neq 0$, and $DT^{\mathrm{LE}}$ is its $k \times k$ matrix of partial derivatives $\dfrac{\partial T^{\mathrm{LE}}_{\ell a}}{\partial \pi_{mb}}$, $a \neq 0$, $b \neq 0$, where a change in $\pi_{mb}$ changes $\pi_{m0}$ by the opposite amount. Each entry of $T^{\mathrm{LE}}$ is a polynomial in $(\pi, w)$ divided by $\bar{w}$, so each entry of $DT^{\mathrm{LE}}$ is a polynomial divided by $\bar{w}^2$, and $\det DT^{\mathrm{LE}} = \dfrac{Q(\pi, w)}{\bar{w}^{2k}}$ for a polynomial $Q$. Since $\bar{w} > 0$, $\det DT^{\mathrm{LE}}$ vanishes exactly where $Q$ does. $Q$ is not identically zero: when all viabilities equal one, $\bar{w} = \bar{w}_\ell(a) = 1$ by equations (S2) and (S11), so $T^{\mathrm{LE}}$ is the identity and $Q = 1$. Viewed as a polynomial in $\pi$, $Q$ has coefficients that are polynomials in $w$, not all identically zero; the $w$ at which all of them vanish form a null set (Fact S3.8(e)). So for almost every $w$, $Q(\cdot, w)$ is a nonzero polynomial in $\pi$, and the set $Z$ of $\pi$ with $\det DT^{\mathrm{LE}}(\pi) = 0$ is null (Fact S3.8(e)). Off $Z$, $DT^{\mathrm{LE}}$ is invertible, so by the inverse function theorem (Fact S3.7) $T^{\mathrm{LE}}$ is a local diffeomorphism there, and preimages of null sets under $(T^{\mathrm{LE}})^t$ are null (Fact S3.8(b)). Let $\mathcal{E}$ be the finite set of equilibria with a multiplier of modulus greater than one. For $\pi^* \in \mathcal{E}$, let $\mathcal{O}(\pi^*)$ and $W(\pi^*)$ be the neighborhood and the set of Lemma S10.4 for $f = T^{\mathrm{LE}}$ and $q = \pi^*$. ($T^{\mathrm{LE}}$ extends smoothly to a neighborhood of $\mathcal{P}$, so the lemma applies also at boundary equilibria.) Suppose $\pi_t \to \pi^*$. Then there is $t_0$ with $\pi_t \in \mathcal{O}(\pi^*)$ for all $t \geq t_0$. The orbit of $\pi_{t_0}$ is $\pi_{t_0}, \pi_{t_0+1}, \ldots$, so it stays in $\mathcal{O}(\pi^*)$ forever, and $\pi_{t_0} \in W(\pi^*)$. Since $\pi_{t_0} = (T^{\mathrm{LE}})^{t_0}(\pi_0)$, the initial state $\pi_0$ lies in the preimage $(T^{\mathrm{LE}})^{-t_0}(W(\pi^*)) = \{\pi : (T^{\mathrm{LE}})^{t_0}(\pi) \in W(\pi^*)\}$. Hence every initial state whose orbit converges to an equilibrium in $\mathcal{E}$ lies in $\bigcup_{\pi^* \in \mathcal{E}} \bigcup_{t_0 \geq 0} (T^{\mathrm{LE}})^{-t_0}(W(\pi^*))$. Each set in this union is null by Lemma S10.4 and the preimage property, and there are countably many, so the union is null (Fact S3.8(a)). So almost every orbit converges to an equilibrium all of whose multipliers have modulus at most one. By (ii) this is a monomorphism. □

### S11 Proof of Theorem 3

**Idea.** Without selection, allele frequencies stay fixed, and recombination drives every population to linkage equilibrium at a geometric rate. The states in linkage equilibrium form the *Wright manifold*. With weak selection, Nagylaki et al. (1999) showed that the population still approaches, quickly, a smooth invariant manifold close to the Wright manifold, on which the allele frequencies change slowly, approximately as the gradient flow of mean fitness. With the viabilities $1 + \varepsilon s_g$, the linkage-equilibrium map of Section S10 moves the allele frequencies exactly in the direction of this flow. So the trace identity of Lemma S10.3 shows that every polymorphic equilibrium of the flow has a positive eigenvalue. The corresponding equilibrium of the exact map then has a multiplier of modulus greater than one, and the argument of Section S10 for almost every orbit carries over.

Recombination separates every pair of loci with positive probability, that is, for any two loci some decomposition $\{C, C^c\}$ with $c_C > 0$ puts them on different sides, and the whole haplotype comes from one parent with probability $c_\emptyset > 0$ (Section S2). The viabilities are $w_g = 1 + \varepsilon s_g$, with $s = (s_g)$ fixed and $\varepsilon > 0$ small.

**Step 1: The haploid model as a diploid model.** Nagylaki et al. (1999) study diploids with genotype fitnesses $W_{gh} = W_{hg}$ and an arbitrary linkage map. With $W_g(y) = \sum_h W_{gh} y_h$ and $\bar{W} = \sum_g y_g W_g$, their recursion is

$$y'_g = \frac{1}{\bar{W}} \Big[ y_g W_g - \sum_h \sum_{\{C,C^c\}} c_C \big( W_{gh} y_g y_h - W_{g_C h_{C^c},\, h_C g_{C^c}}\, y_{g_C h_{C^c}} y_{h_C g_{C^c}} \big) \Big], \tag{S13}$$

where $g_C h_{C^c}$ is the haplotype that agrees with $g$ on $C$ and with $h$ on $C^c$. Take multiplicative fitnesses, $W_{gh} = w_g w_h$, and let $\bar{w} = \sum_g w_g y_g$ and $p = S_w(y)$, that is, $p_g = \dfrac{w_g y_g}{\bar{w}}$. Then

$$W_g = \sum_h w_g w_h y_h = w_g \bar{w}, \qquad \bar{W} = \sum_g y_g w_g \bar{w} = \bar{w}^2,$$

and each term in the brackets of equation (S13), divided by $\bar{W}$, is a product of entries of $p$:

$$\begin{gathered}
\frac{y_g W_g}{\bar{W}} = \frac{w_g y_g}{\bar{w}} = p_g, \qquad \frac{W_{gh} y_g y_h}{\bar{W}} = \frac{w_g y_g}{\bar{w}} \, \frac{w_h y_h}{\bar{w}} = p_g p_h, \\
\frac{W_{g_C h_{C^c},\, h_C g_{C^c}}\, y_{g_C h_{C^c}} y_{h_C g_{C^c}}}{\bar{W}} = p_{g_C h_{C^c}}\, p_{h_C g_{C^c}}.
\end{gathered}$$

Inserting these into equation (S13) gives

$$y'_g = p_g - \sum_{\{C,C^c\}} c_C\, p_g \sum_h p_h + \sum_{\{C,C^c\}} c_C \sum_h p_{g_C h_{C^c}}\, p_{h_C g_{C^c}}.$$

Since $\sum_h p_h = 1$ and the $c_C$ sum to one, the middle term is $-p_g$ and cancels the first. A haplotype $h$ is the pair $(h_C, h_{C^c})$, so the sum over $h$ is a sum over $h_C$ and over $h_{C^c}$; the first factor depends only on $h_{C^c}$ and the second only on $h_C$. With the marginal frequencies $p_C(g_C) = \sum_{h:\, h_C = g_C} p_h$ of Section S2,

$$\sum_h p_{g_C h_{C^c}}\, p_{h_C g_{C^c}} = \Big( \sum_{h_{C^c}} p_{g_C h_{C^c}} \Big) \Big( \sum_{h_C} p_{h_C g_{C^c}} \Big) = p_C(g_C)\, p_{C^c}(g_{C^c}).$$

So, by equation (S1),

$$y'_g = \sum_{\{C,C^c\}} c_C\, p_C(g_C)\, p_{C^c}(g_{C^c}) = R(p)_g.$$

So $y' = R(S_w(y))$: their model is our model censused before selection, the map $U = R \circ S_w$ of Section S2.

Nagylaki et al. (1999) write the genotype fitnesses as $W_{gh} = 1 + \varepsilon\eta_{gh}$, with $\eta_{gh}$ fixed. With $w = 1 + \varepsilon s$, our fitnesses are

$$W_{gh} = (1 + \varepsilon s_g)(1 + \varepsilon s_h) = 1 + \varepsilon(s_g + s_h) + \varepsilon^2 s_g s_h.$$

This has their form with $\eta_{gh} = s_g + s_h$, apart from the term $\varepsilon^2 s_g s_h$. Their argument uses only that the map is smooth in the haplotype frequencies and in $\varepsilon$, and its first-order term in $\varepsilon$ (Nagylaki et al., 1999, eq. 3.10). The term $\varepsilon^2 s_g s_h$ changes the map by $O(\varepsilon^2)$, so it changes neither, and their results hold for our fitnesses.

Let $\bar{s}(\pi) = \sum_g s_g \prod_m \pi_{mg_m}$ and $\bar{s}_\ell(a) = \dfrac{\partial \bar{s}}{\partial \pi_{\ell a}} = \sum_{g:\, g_\ell = a} s_g \prod_{m \neq \ell} \pi_{mg_m}$, the analogues for $s$ of the mean and marginal fitnesses of equations (S2) and (S11). As there, $\bar{s}_\ell(a)$ contains no frequency from locus $\ell$, and $\sum_a \pi_{\ell a} \bar{s}_\ell(a) = \bar{s}$. Under weak selection, the allele frequencies change by $O(\varepsilon)$ per generation. We therefore measure time in units of $\frac{1}{\varepsilon}$ generations, that is, $\tau = \varepsilon t$ after $t$ generations. In the limit $\varepsilon \to 0$, the allele frequencies on the Wright manifold then change continuously in $\tau$ (Nagylaki et al., 1999, eq. 3.13, with $\eta_{gh} = s_g + s_h$):

$$\frac{d\pi_{\ell a}}{d\tau} = \pi_{\ell a}\bigl(\bar{s}_\ell(a) - \bar{s}\bigr). \tag{S14}$$

Let $\mathcal{V}(\pi)$ be the vector with entries $\mathcal{V}_{\ell a}(\pi) = \pi_{\ell a}\bigl(\bar{s}_\ell(a) - \bar{s}\bigr)$. Then equation (S14) reads $\dfrac{d\pi}{d\tau} = \mathcal{V}(\pi)$.

We now write $\mathcal{V}$ as a matrix times the gradient of $\bar{s}$. The gradient $\nabla \bar{s}$ is the vector of first derivatives $\dfrac{\partial \bar{s}}{\partial \pi_{\ell b}} = \bar{s}_\ell(b)$. Let $\delta_{ab}$ be one if $a = b$ and zero otherwise, let $G_\ell$ be the matrix with entries $(G_\ell)_{ab} = \pi_{\ell a}\delta_{ab} - \pi_{\ell a}\pi_{\ell b}$, for $a, b \in \mathcal{A}_\ell$, and let $G$ be the block diagonal matrix with blocks $G_\ell$. Since $G$ is block diagonal, entry $\ell a$ of $G\nabla\bar{s}$ involves only the derivatives at locus $\ell$. Using $\sum_b \pi_{\ell b}\bar{s}_\ell(b) = \bar{s}$,

$$(G\nabla\bar{s})_{\ell a} = \sum_b (G_\ell)_{ab}\, \bar{s}_\ell(b) = \sum_b (\pi_{\ell a}\delta_{ab} - \pi_{\ell a}\pi_{\ell b})\bar{s}_\ell(b) = \pi_{\ell a}\bar{s}_\ell(a) - \pi_{\ell a}\sum_b \pi_{\ell b}\bar{s}_\ell(b) = \mathcal{V}_{\ell a}(\pi).$$

So $\mathcal{V} = G\nabla\bar{s}$. In this form $\mathcal{V}$ is called the *Shahshahani gradient* of $\bar{s}$ (Shahshahani, 1979; Akin, 1979).

**Step 2: The flow.** Recall from Section S10 the face $F_{\mathcal{S}}$, its relative interior $\operatorname{relint} F_{\mathcal{S}}$, in which exactly the alleles $a \in \mathcal{S}_\ell$ are present at each locus $\ell$, the number $n_{\mathcal{S}} = \sum_\ell (|\mathcal{S}_\ell| - 1)$ of free allele frequencies on $F_{\mathcal{S}}$, and the set $\mathcal{T}_{\mathcal{S}}$ of small changes $v$ of these frequencies with $\sum_{a \in \mathcal{S}_\ell} v_{\ell a} = 0$ at each locus.

*The flow and the map* $T^{\mathrm{LE}}$. Let $\varepsilon > 0$ be so small that every viability $w_g = 1 + \varepsilon s_g$ is positive, and let $T^{\mathrm{LE}}$ be the allele-frequency map of equation (S2) for these viabilities. We express its mean and marginal fitnesses through $\bar{s}$ and $\bar{s}_\ell(a)$. Under linkage equilibrium the haplotype frequencies $\prod_m \pi_{mg_m}$ sum to one, so

$$\bar{w} = \sum_g (1 + \varepsilon s_g) \prod_m \pi_{mg_m} = \sum_g \prod_m \pi_{mg_m} + \varepsilon \sum_g s_g \prod_m \pi_{mg_m} = 1 + \varepsilon\bar{s}.$$

In the same way, the products $\prod_{m \neq \ell} \pi_{mg_m}$ over the haplotypes $g$ with $g_\ell = a$ sum to one, so

$$\bar{w}_\ell(a) = \sum_{g:\, g_\ell = a} (1 + \varepsilon s_g) \prod_{m \neq \ell} \pi_{mg_m} = 1 + \varepsilon\bar{s}_\ell(a).$$

Insert both into $T^{\mathrm{LE}}(\pi)_{\ell a} = \pi_{\ell a}\dfrac{\bar{w}_\ell(a)}{\bar{w}}$. The change of allele frequency in one generation is then

$$T^{\mathrm{LE}}(\pi)_{\ell a} - \pi_{\ell a} = \pi_{\ell a}\,\frac{\bar{w}_\ell(a) - \bar{w}}{\bar{w}} = \frac{\varepsilon\,\pi_{\ell a}\big(\bar{s}_\ell(a) - \bar{s}\big)}{1 + \varepsilon\bar{s}} = \frac{\varepsilon\,\mathcal{V}_{\ell a}(\pi)}{1 + \varepsilon\bar{s}(\pi)}. \tag{S15}$$

So $T^{\mathrm{LE}}$ moves the allele frequencies exactly in the direction of the flow. Hence the equilibria of equation (S14), the zeros of $\mathcal{V}$, are exactly the equilibria of $T^{\mathrm{LE}}$. Let $\pi^* \in \operatorname{relint} F_{\mathcal{S}}$ be one of them. As in Lemma S10.3, $\mathcal{V}$ is a map from all vectors $(\pi_{\ell a})$, $a \in \mathcal{S}_\ell$, with positive entries to vectors of the same size. Let $J$ be its Jacobian matrix at $\pi^*$, the matrix of first derivatives $\dfrac{\partial \mathcal{V}_{\ell a}}{\partial \pi_{mb}}$. Differentiating equation (S15) with respect to $\pi_{mb}$ and using $\mathcal{V}_{\ell a}(\pi^*) = 0$ gives

$$\left(\frac{\partial T^{\mathrm{LE}}_{\ell a}}{\partial \pi_{mb}} - \frac{\partial \pi_{\ell a}}{\partial \pi_{mb}}\right)\Bigg|_{\pi=\pi^*} = \left.\frac{\varepsilon\big(1 + \varepsilon\bar{s}\big)\dfrac{\partial \mathcal{V}_{\ell a}}{\partial \pi_{mb}} - \varepsilon\,\mathcal{V}_{\ell a}\,\varepsilon\dfrac{\partial \bar{s}}{\partial \pi_{mb}}}{\big(1 + \varepsilon\bar{s}\big)^2}\right|_{\pi=\pi^*} = \frac{\varepsilon}{1 + \varepsilon\bar{s}(\pi^*)}\,\frac{\partial \mathcal{V}_{\ell a}}{\partial \pi_{mb}}\bigg|_{\pi=\pi^*}.$$

Applied to vectors of $\mathcal{T}_{\mathcal{S}}$, this says

$$DT^{\mathrm{LE}}(\pi^*)|_{\mathcal{T}_{\mathcal{S}}} = I + \frac{\varepsilon}{1 + \varepsilon\bar{s}(\pi^*)}\,J|_{\mathcal{T}_{\mathcal{S}}}, \tag{S16}$$

where $J|_{\mathcal{T}_{\mathcal{S}}}$ is $J$ applied to vectors of $\mathcal{T}_{\mathcal{S}}$. Since $DT^{\mathrm{LE}}(\pi^*)$ and $I$ map $\mathcal{T}_{\mathcal{S}}$ into $\mathcal{T}_{\mathcal{S}}$, so does $J$.

**Lemma S11.1** (Instability of the flow)**.** Let $\pi^* \in \operatorname{relint} F_{\mathcal{S}}$, $n_{\mathcal{S}} \geq 1$, be an equilibrium of equation (S14), and let $J$ be as above. If $J|_{\mathcal{T}_{\mathcal{S}}}$ has no zero eigenvalue, then all its eigenvalues are real, and at least one of them is positive.

*Proof.* *Trace zero.* The proof of Lemma S10.3 shows that $\operatorname{tr} DT^{\mathrm{LE}}(\pi^*)|_{\mathcal{T}_{\mathcal{S}}} = n_{\mathcal{S}}$ at every equilibrium $\pi^* \in \operatorname{relint} F_{\mathcal{S}}$. The identity on $\mathcal{T}_{\mathcal{S}}$, of dimension $n_{\mathcal{S}}$, also has trace $n_{\mathcal{S}}$. So, by equation (S16), $\dfrac{\varepsilon \operatorname{tr} J|_{\mathcal{T}_{\mathcal{S}}}}{1 + \varepsilon\bar{s}(\pi^*)} = 0$, and $\operatorname{tr} J|_{\mathcal{T}_{\mathcal{S}}} = 0$.

*Normalization.* Adding the same number to every $s_g$ adds it to $\bar{s}$ and to every $\bar{s}_\ell(a)$, so it does not change $\mathcal{V}$. We may therefore assume $\bar{s}(\pi^*) = 0$. Since $\pi^*$ is an equilibrium and $\pi^*_{\ell a} > 0$ for $a \in \mathcal{S}_\ell$, equation (S14) gives $\bar{s}_\ell(a) = \bar{s} = 0$ at $\pi^*$ for every $a \in \mathcal{S}_\ell$.

*The matrix $J$.* Like $J$, we keep in $G_\ell$ only the entries $(G_\ell)_{ab}$ with $a, b \in \mathcal{S}_\ell$, and in $\nabla\bar{s}$ only the entries $\bar{s}_\ell(a)$ with $a \in \mathcal{S}_\ell$. On $F_{\mathcal{S}}$ every absent allele $b \notin \mathcal{S}_\ell$ has $\pi_{\ell b} = 0$, so $(G_\ell)_{ab} = 0$ and the sum in the computation of $G\nabla\bar{s}$ above runs only over $b \in \mathcal{S}_\ell$. So $\mathcal{V} = G\nabla\bar{s}$ still holds with these smaller $G$ and $\nabla\bar{s}$. Let $H$ be the matrix of second derivatives $\dfrac{\partial^2 \bar{s}}{\partial \pi_{\ell a} \partial \pi_{mb}}$ at $\pi^*$. Since $\bar{s}_\ell(c) = 0$ at $\pi^*$, the product rule gives

$$\frac{\partial \mathcal{V}_{\ell a}}{\partial \pi_{mb}}\bigg|_{\pi=\pi^*} = \left(\sum_c \frac{\partial (G_\ell)_{ac}}{\partial \pi_{mb}}\,\bar{s}_\ell(c) + \sum_c (G_\ell)_{ac}\frac{\partial \bar{s}_\ell(c)}{\partial \pi_{mb}}\right)\Bigg|_{\pi=\pi^*} = 0 + (GH)_{\ell a, mb}.$$

So $J = GH$.

*Real eigenvalues.* Let $\Pi_{\mathcal{S}}$ be the orthogonal projection onto $\mathcal{T}_{\mathcal{S}}$. We use three properties of $G$ at $\pi^*$. First, $G$ maps every vector $u$ into $\mathcal{T}_{\mathcal{S}}$, because the entries of $G_\ell u_\ell$ sum to $\sum_a \pi^*_{\ell a} u_{\ell a} - \sum_a \pi^*_{\ell a} \sum_b \pi^*_{\ell b} u_{\ell b} = 0$. Second, $Gu = G\Pi_{\mathcal{S}} u$ for every $u$. Indeed, the vectors in $\mathcal{T}_{\mathcal{S}}$ have entries summing to zero at each locus, so $u - \Pi_{\mathcal{S}} u$, which is orthogonal to all of them, is constant at each locus: $(u - \Pi_{\mathcal{S}} u)_{\ell a} = \bar{u}_\ell$ for all $a \in \mathcal{S}_\ell$, where $\bar{u}_\ell$ is the average of $u_{\ell a}$ over $a \in \mathcal{S}_\ell$. Applying $G_\ell$ to it gives the entries $\bar{u}_\ell(\pi^*_{\ell a} - \pi^*_{\ell a} \sum_b \pi^*_{\ell b}) = 0$, so $G(u - \Pi_{\mathcal{S}} u) = 0$. Third, $G$ is symmetric, since $(G_\ell)_{ab} = (G_\ell)_{ba}$, and positive definite on $\mathcal{T}_{\mathcal{S}}$. Let $v \in \mathcal{T}_{\mathcal{S}}$, $v \neq 0$, and let $m_\ell = \sum_a \pi^*_{\ell a} v_{\ell a}$ be the mean of $v_{\ell a}$ under the allele frequencies at locus $\ell$. Then $v^{\mathsf{T}}Gv$ is the sum over loci of the variances:

$$v^{\mathsf{T}}Gv = \sum_{\ell}\sum_{a,b} v_{\ell a}\big(\pi^*_{\ell a}\delta_{ab} - \pi^*_{\ell a}\pi^*_{\ell b}\big)v_{\ell b} = \sum_{\ell}\Big(\sum_{a}\pi^*_{\ell a}v_{\ell a}^2 - m_\ell^2\Big) = \sum_{\ell}\sum_{a}\pi^*_{\ell a}\big(v_{\ell a} - m_\ell\big)^2.$$

Every term $\pi^*_{\ell a}(v_{\ell a} - m_\ell)^2$ is at least zero. Suppose that $v^{\mathsf{T}}Gv = 0$. Then every term is zero. Since $\pi^* \in \operatorname{relint} F_{\mathcal{S}}$, every $\pi^*_{\ell a}$ with $a \in \mathcal{S}_\ell$ is positive, so $v_{\ell a} = m_\ell$ for all $a \in \mathcal{S}_\ell$. Since $v \in \mathcal{T}_{\mathcal{S}}$, the entries of $v$ at locus $\ell$ sum to zero:

$$0 = \sum_{a \in \mathcal{S}_\ell} v_{\ell a} = |\mathcal{S}_\ell|\, m_\ell.$$

So $m_\ell = 0$, and $v_{\ell a} = 0$ for all $a \in \mathcal{S}_\ell$. This holds at every locus, so $v = 0$, contradicting $v \neq 0$. Hence $v^{\mathsf{T}}Gv > 0$. For $v \in \mathcal{T}_{\mathcal{S}}$ we have $v = \Pi_{\mathcal{S}}v$, and the second property with $u = Hv$ gives $Jv = GHv = G\,\Pi_{\mathcal{S}}H\Pi_{\mathcal{S}}\,v$. By the first property, it lies in $\mathcal{T}_{\mathcal{S}}$. So $J|_{\mathcal{T}_{\mathcal{S}}}$ is the product of $G$, positive definite on $\mathcal{T}_{\mathcal{S}}$, and $\Pi_{\mathcal{S}}H\Pi_{\mathcal{S}}$, symmetric on $\mathcal{T}_{\mathcal{S}}$. By Fact S3.2(a), its eigenvalues are real.

*A positive eigenvalue.* $J|_{\mathcal{T}_{\mathcal{S}}}$ has $n_{\mathcal{S}} \geq 1$ real eigenvalues. None is zero, and they sum to zero, so at least one is positive. $\square$

**Lemma S11.2** (Genericity of hyperbolicity)**.** An equilibrium $\pi^*$ of equation (S14) is *hyperbolic* if no eigenvalue of $D\mathcal{V}(\pi^*)$ has zero real part, where $D\mathcal{V}(\pi^*)$ is applied to small changes of $\pi$ that keep the frequencies at each locus summing to one. For almost every $s$, we have $s_g \neq s_h$ for any two neighbors $g$ and $h$, and every equilibrium of equation (S14) is hyperbolic.

*Proof. Neighbors and directions within the face.* Let $\mathcal{N}$ be the set of $s$ for which some neighbors $g$ and $h$ have $s_g = s_h$, or some equilibrium $\pi^* \in \operatorname{relint} F_{\mathcal{S}}$ of equation (S14) with $n_{\mathcal{S}} \geq 1$ has a matrix $J|_{\mathcal{T}_{\mathcal{S}}}$ with a zero eigenvalue. We show that $\mathcal{N}$ is null. Let $\mathcal{Z}$ be the set of viability vectors $w$ that violate **(G)**; it is null by Lemma S10.2. The set $\mathcal{N}$ is defined through $\mathcal{V}$ and does not involve $\varepsilon$. So here $\varepsilon$ need not be small: any $\varepsilon > 0$ for which every $w_g = 1 + \varepsilon s_g$ is positive gives a map $T^{\mathrm{LE}}$ as above. For such $\varepsilon$, $s_g = s_h$ exactly when $w_g = w_h$. By equation (S16), $J|_{\mathcal{T}_{\mathcal{S}}}$ has a zero eigenvalue exactly when 1 is an eigenvalue of $DT^{\mathrm{LE}}(\pi^*)|_{\mathcal{T}_{\mathcal{S}}}$, that is, when $\pi^*$ is a degenerate equilibrium of $T^{\mathrm{LE}}$ (Definition S10.1). So $s \in \mathcal{N}$ exactly when $w \in \mathcal{Z}$. Now let $\mathcal{N}_\varepsilon$ be the set of $s \in \mathcal{N}$ with $1 + \varepsilon s_g > 0$ for every $g$. Its points are obtained from points $w \in \mathcal{Z}$ by subtracting one from every entry and dividing by $\varepsilon$. This multiplies volumes by a constant factor, so $\mathcal{N}_\varepsilon$ is null. Every $s \in \mathcal{N}$ lies in $\mathcal{N}_\varepsilon$ once $\varepsilon$ is small enough, so $\mathcal{N}$ is the union of $\mathcal{N}_\varepsilon$ over the countably many values $\varepsilon = 1, \frac{1}{2}, \frac{1}{3}, \ldots$, and is null (Fact S3.8(a)). For $s \notin \mathcal{N}$ and every such $\varepsilon$, $w$ satisfies **(G)**, so by Lemma S10.2 there are finitely many equilibria. At each of them $J|_{\mathcal{T}_{\mathcal{S}}}$ has no zero eigenvalue, and its eigenvalues are real (Lemma S11.1), so none has zero real part.

*Directions out of the face.* Use the frequencies of all alleles as coordinates, with the alleles $a \in \mathcal{S}_\ell$ first. Let $b \notin \mathcal{S}_\ell$, so that $\pi^*_{\ell b} = 0$. By the product rule, the derivative of the entry $\mathcal{V}_{\ell b} = \pi_{\ell b}(\bar{s}_\ell(b) - \bar{s})$ with respect to a frequency $\pi_{mc}$ is

$$\left.\frac{\partial \mathcal{V}_{\ell b}}{\partial \pi_{mc}}\right|_{\pi=\pi^*} = \left.\left(\frac{\partial \pi_{\ell b}}{\partial \pi_{mc}}\big(\bar{s}_\ell(b) - \bar{s}\big) + \pi_{\ell b}\,\frac{\partial\big(\bar{s}_\ell(b) - \bar{s}\big)}{\partial \pi_{mc}}\right)\right|_{\pi=\pi^*} = \left.\frac{\partial \pi_{\ell b}}{\partial \pi_{mc}}\big(\bar{s}_\ell(b) - \bar{s}\big)\right|_{\pi=\pi^*}.$$

Here $\dfrac{\partial \pi_{\ell b}}{\partial \pi_{mc}}$ is one if $(m, c) = (\ell, b)$ and zero otherwise. So the derivative of $\mathcal{V}_{\ell b}$ at $\pi^*$ is $\bar{s}_\ell(b) - \bar{s}$ with respect to $\pi_{\ell b}$, and zero with respect to every other frequency. So, with the present alleles first,

$$D\mathcal{V}(\pi^*) = \begin{pmatrix} J & * \\ 0 & \Lambda \end{pmatrix},$$

where $J$ is the matrix of Lemma S11.1, the block $*$ contains the derivatives of $\mathcal{V}_{\ell a}$, $a \in \mathcal{S}_\ell$, with respect to the frequencies of absent alleles, and $\Lambda$ is diagonal with the entries $\bar{s}_\ell(b) - \bar{s}$ at $\pi^*$,

$b \notin \mathcal{S}_\ell$. This matrix is block triangular, so its eigenvalues on small changes that keep each locus summing to one are those of $J|_{\mathcal{T}_\mathcal{S}}$ together with the numbers $\bar{s}_\ell(b) - \bar{s}$ at $\pi^*$, for $b \notin \mathcal{S}_\ell$. It remains to show that, for almost every $s$, none of the numbers $\bar{s}_\ell(b) - \bar{s}$ is zero. Fix a face $F_\mathcal{S}$, a locus $\ell$ and an absent allele $b \notin \mathcal{S}_\ell$. The haplotypes that carry $b$ at locus $\ell$ are absent on $F_\mathcal{S}$. So their values $s_g$ affect neither $\mathcal{V}$ on $F_\mathcal{S}$, nor its equilibria in $\operatorname{relint} F_\mathcal{S}$, nor $\bar{s}$ at these equilibria. They do affect $\bar{s}_\ell(b)$: adding the same number $\gamma$ to all of them raises $\bar{s}_\ell(b)$ by exactly $\gamma$, because the products $\prod_{m \neq \ell} \pi^*_{mg_m}$ sum to one:

$$\sum_{g:\, g_\ell = b} (s_g + \gamma) \prod_{m \neq \ell} \pi^*_{mg_m} = \bar{s}_\ell(b) + \gamma.$$

Let $\mathcal{M}_{\mathcal{S}\ell b}$ be the set of $s \notin \mathcal{N}$ at which $\bar{s}_\ell(b) = \bar{s}$ at some equilibrium in $\operatorname{relint} F_\mathcal{S}$. Let $\mathbf{1}_b$ be the vector with entry one at every haplotype $g$ with $g_\ell = b$ and zero elsewhere, so that the shift by $\gamma$ takes $s$ to $s + \gamma \mathbf{1}_b$. Take $s \in \mathcal{M}_{\mathcal{S}\ell b}$, and consider the line of vectors $s + \gamma \mathbf{1}_b$, $\gamma \in \mathbb{R}$. Moving along this line changes only the values $s_g$ of the haplotypes that carry $b$, which do not affect $\mathcal{V}$ on $F_\mathcal{S}$. So every point of the line has the same equilibria in $\operatorname{relint} F_\mathcal{S}$ as $s$. Since $s \notin \mathcal{N}$, these equilibria are finitely many, by the first part of this proof. At each of them, $\bar{s}_\ell(b) - \bar{s}$ grows by $\gamma$, so it is zero at exactly one point of the line. So the line meets $\mathcal{M}_{\mathcal{S}\ell b}$ in finitely many points. All these lines have the same direction $\mathbf{1}_b$, so $\mathcal{M}_{\mathcal{S}\ell b}$ is null by Fubini's theorem (Fact S3.8(d)): a set that meets every line in a fixed direction in a null set is null. There are finitely many faces, loci and absent alleles, so these sets $\mathcal{M}_{\mathcal{S}\ell b}$, together with $\mathcal{N}$, form a null set (Fact S3.8(a)). $\square$

##### Step 3: The invariant manifold.

**Proposition S11.3** (Nagylaki et al., 1999)**.** Assume the conditions of Lemma S11.2. For $\varepsilon$ sufficiently small, the generation map $U = R \circ S_w$, censused before selection (Step 1), has the following properties:

(a) it has a smooth invariant manifold $M_\varepsilon$, within distance $O(\varepsilon)$ of the Wright manifold, which attracts every trajectory at a geometric rate (Fact S3.15);

(b) every equilibrium lies on $M_\varepsilon$ in a small neighborhood of an equilibrium of equation (S14), each such neighborhood contains exactly one, and trajectories converge to equilibria.

As with the facts of Section S3, this proposition is used without proof. Both parts are from Section 3 of Nagylaki et al. (1999): (a) is stated in the paragraph before their equation (3.4) and in (3.4), and (b) is their Theorem 2.1 and its proof.

##### Step 4: The theorem.

*Proof of Theorem 3.* Assume the conditions of Lemma S11.2, which hold for almost every $s$, and let $\varepsilon$ be small enough for Proposition S11.3. We prove (i)–(iii) for $U$. They then hold for $T$, because convergence, multipliers and null sets correspond under the two census conventions (Section S2).

*(i) Every population converges to an equilibrium.* This is Proposition S11.3(b).

*(ii) Every equilibrium other than a monomorphism is unstable.* Let $y_\varepsilon$ be an equilibrium of $U$ that is not a monomorphism, and let $\pi^*_\varepsilon$ be its allele frequencies. By Proposition S11.3(b), $\pi^*_\varepsilon$ lies near an equilibrium $\pi^*$ of equation (S14), and $\pi^*_\varepsilon \to \pi^*$ as $\varepsilon \to 0$. We show that $\pi^*$ is not a monomorphism. Suppose it were. A population consisting of a single haplotype stays so, so this monomorphism is also an equilibrium of $U$. By Proposition S11.3(b), the small neighborhood of $\pi^*$ contains exactly one equilibrium of $U$, which is then this monomorphism. So $y_\varepsilon$ would be the monomorphism, contrary to its choice. Hence $\pi^* \in \operatorname{relint} F_\mathcal{S}$ for a face with $n_\mathcal{S} \geq 1$.

*Coordinates.* At each locus, we use the frequencies of all alleles but one as coordinates $\pi$. Let $p^{\mathrm{LE}}(\pi)$ be the haplotype vector with entries $p^{\mathrm{LE}}(\pi)_g = \prod_m \pi_{mg_m}$, the state in linkage equilibrium with allele frequencies $\pi$. We write every $y$ with $\sum_g y_g = 1$ as

$$y = p^{\mathrm{LE}}(\pi) + z,$$

where $\pi$ are the allele frequencies of $y$ and $z = y - p^{\mathrm{LE}}(\pi)$. Then $\sum_{g:\, g_\ell = a} z_g = 0$ for every locus $\ell$ and allele $a$, and $z$ ranges over the linear space of such vectors. The coordinates $(\pi, z)$ are smooth functions of $y$ and $y$ is a smooth function of them, also at the boundary of $\Delta$, where some frequencies are zero. The Wright manifold is $z = 0$. By Proposition S11.3, $y_\varepsilon$ lies on $M_\varepsilon$, within distance $O(\varepsilon)$ of the Wright manifold, so the coordinates $(\pi^*_\varepsilon, z_\varepsilon)$ of $y_\varepsilon$ tend to $(\pi^*, 0)$.

*The map in these coordinates.* Let $y = p^{\mathrm{LE}}(\pi) + z$ and let $y' = U(y)$ be the next generation, with coordinates $(\pi', z')$: $\pi'$ are the allele frequencies of $y'$, and $z' = y' - p^{\mathrm{LE}}(\pi')$. We show below that $\pi' - \pi$ is $\varepsilon$ times a smooth function, so we write

$$\pi' = \pi + \varepsilon\, \phi(\pi, z, \varepsilon), \qquad z' = \psi(\pi, z, \varepsilon).$$

*The allele frequencies* $\pi'$*.* Recombination does not change allele frequencies, so the new allele frequencies are those after selection. With the mean $\langle s \rangle_y = \sum_g s_g y_g$ of $s$ under $y$, they are

$$\pi'_{\ell a} = \frac{\sum_{g:\, g_\ell = a} (1 + \varepsilon s_g) y_g}{1 + \varepsilon \langle s \rangle_y}.$$

Subtracting $\pi_{\ell a} = \sum_{g:\, g_\ell = a} y_g$ gives

$$\phi_{\ell a}(\pi, z, \varepsilon) = \frac{\sum_{g:\, g_\ell = a} s_g y_g - \pi_{\ell a} \langle s \rangle_y}{1 + \varepsilon \langle s \rangle_y}, \qquad y = p^{\mathrm{LE}}(\pi) + z.$$

Now set $z = 0$ and $\varepsilon = 0$, so that $y = p^{\mathrm{LE}}(\pi)$. Then $\langle s \rangle_{p^{\mathrm{LE}}(\pi)} = \bar{s}(\pi)$. For $g_\ell = a$, the entry $p^{\mathrm{LE}}(\pi)_g$ is $\pi_{\ell a} \prod_{m \neq \ell} \pi_{mg_m}$, so $\sum_{g:\, g_\ell = a} s_g p^{\mathrm{LE}}(\pi)_g = \pi_{\ell a} \bar{s}_\ell(a)$. Hence

$$\phi_{\ell a}(\pi, 0, 0) = \pi_{\ell a} \bigl( \bar{s}_\ell(a) - \bar{s}(\pi) \bigr) = \mathcal{V}_{\ell a}(\pi).$$

*The disequilibrium* $z'$*.* By definition, $\psi = z' = U(y) - p^{\mathrm{LE}}(\pi')$. At $\varepsilon = 0$, $U = R$ and $\pi' = \pi$, so $\psi(\pi, z, 0) = R(p^{\mathrm{LE}}(\pi) + z) - p^{\mathrm{LE}}(\pi)$. Recombination leaves a state in linkage equilibrium unchanged, so $\psi(\pi, 0, 0) = 0$ for all $\pi$. Both $\phi$ and $\psi$ are rational functions whose denominators are powers of $1 + \varepsilon \langle s \rangle_y$, which is positive near $(\pi^*, 0, 0)$, so they are smooth there.

Let $D_z \psi^0 = D_z \psi(\pi^*, 0, 0)$, which is the derivative of $R$ at $p^{\mathrm{LE}}(\pi^*)$ in the directions $z$ that change linkage disequilibrium but not allele frequencies. Since recombination separates every pair of loci with positive probability, all eigenvalues of $D_z \psi^0$ have modulus less than one (Nagylaki et al., 1999, Sect. 3).

*The derivative.* Below, $D_\pi \phi$, $D_z \phi$, $D_\pi \psi$ and $D_z \psi$ are evaluated at $(\pi^*_\varepsilon, z_\varepsilon, \varepsilon)$. Differentiating $\pi' = \pi + \varepsilon \phi$ and $z' = \psi$, the derivative of $U$ at $y_\varepsilon$ is

$$DU = \begin{pmatrix} I + \varepsilon D_\pi \phi & \varepsilon D_z \phi \\ D_\pi \psi & D_z \psi \end{pmatrix}.$$

As $\varepsilon \to 0$, the evaluation point tends to $(\pi^*, 0, 0)$, and $\phi, \psi$ are smooth. Since $\phi(\pi, 0, 0) = \mathcal{V}(\pi)$ and $\psi(\pi, 0, 0) = 0$ for all $\pi$, this gives $D_\pi \phi \to D\mathcal{V}(\pi^*)$, $D_\pi \psi \to 0$, $D_z \psi \to D_z \psi^0$, and $D_z \phi$ stays bounded.

*A multiplier of modulus greater than one.* By Lemma S11.1 and the block form in the proof of Lemma S11.2, $D\mathcal{V}(\pi^*)$ has an eigenvalue $\nu > 0$. Let $K$ be a closed disk in the complex plane with center $\nu$ and radius less than $\frac{1}{2}\nu$, small enough that $K$ contains no other eigenvalue of $D\mathcal{V}(\pi^*)$. Every complex number $\mu \in K$ then has $\operatorname{Re}\mu > \frac{1}{2}\nu$. For $\mu \in K$, put $\lambda = 1 + \varepsilon\mu$.

We first show that $\lambda I - D_z\psi$ is invertible, with a bounded inverse. Since all eigenvalues of $D_z\psi^0$ have modulus less than one, 1 is not one of them, so $I - D_z\psi^0$ is invertible. Write

$$\lambda I - D_z\psi = (I - D_z\psi^0) + E, \qquad E = \varepsilon\mu I - (D_z\psi - D_z\psi^0).$$

Every $\mu \in K$ has $|\mu| < \frac{3}{2}\nu$, and $D_z\psi \to D_z\psi^0$. Hence there is an $\varepsilon_1 > 0$ such that $\|(I - D_z\psi^0)^{-1}E\| \leq \frac{1}{2}$ for all $\varepsilon < \varepsilon_1$ and all $\mu \in K$. Then $\lambda I - D_z\psi = (I - D_z\psi^0)\bigl(I + (I - D_z\psi^0)^{-1}E\bigr)$. The geometric series $\sum_{j \geq 0}\bigl(-(I - D_z\psi^0)^{-1}E\bigr)^j$ converges and inverts the second factor, with norm at most 2. So $\lambda I - D_z\psi$ is invertible and $\|(\lambda I - D_z\psi)^{-1}\| \leq 2\|(I - D_z\psi^0)^{-1}\|$ for all $\varepsilon < \varepsilon_1$ and all $\mu \in K$.

Since $\lambda - 1 = \varepsilon\mu$,

$$\lambda I - DU = \begin{pmatrix} \varepsilon(\mu I - D_\pi\phi) & -\varepsilon D_z\phi \\ -D_\pi\psi & \lambda I - D_z\psi \end{pmatrix}.$$

Since $\lambda I - D_z\psi$ is invertible, the Schur complement formula for the determinant of a block matrix gives

$$\det(\lambda I - DU) = \det(\lambda I - D_z\psi)\,\varepsilon^k\,d_\varepsilon(\mu), \qquad d_\varepsilon(\mu) = \det\bigl[\mu I - D_\pi\phi - D_z\phi(\lambda I - D_z\psi)^{-1}D_\pi\psi\bigr],$$

where $k = \sum_\ell(|\mathcal{A}_\ell| - 1)$ is the number of entries of $\pi$. So $\lambda$ is a multiplier of $U$ whenever $d_\varepsilon(\mu) = 0$. As $\varepsilon \to 0$, $d_\varepsilon$ converges uniformly on $K$ to $\det[\mu I - D\mathcal{V}(\pi^*)]$, because $D_\pi\phi \to D\mathcal{V}(\pi^*)$ and $D_\pi\psi \to 0$. The limit has the zero $\nu$ in $K$ and no zero on the boundary of $K$. By Rouché's theorem, there is a number $\varepsilon(\pi^*) > 0$ such that for $\varepsilon < \varepsilon(\pi^*)$ the function $d_\varepsilon$ has a zero $\mu$ in $K$. Then $\lambda = 1 + \varepsilon\mu$ is a multiplier of $U$ at $y_\varepsilon$, and $|\lambda| \geq \operatorname{Re}\lambda \geq 1 + \frac{1}{2}\varepsilon\nu > 1$.

*Instability.* By Lemma S10.4, $y_\varepsilon$ has a neighborhood $\mathcal{O}$ such that the states whose orbits stay in $\mathcal{O}$ form a null set. Every neighborhood of $y_\varepsilon$ in $\Delta$ has positive measure, so it contains states whose orbits leave $\mathcal{O}$. So $y_\varepsilon$ is unstable, also when it lies on the boundary of $\Delta$.

The flow has finitely many equilibria $\pi^*$ (Lemma S11.2). Let $\varepsilon_0$ be the smallest of the numbers $\varepsilon(\pi^*)$. Then, for $\varepsilon < \varepsilon_0$, every equilibrium of $U$ other than a monomorphism is unstable.

*(iii) Almost every population converges to a monomorphism.* Now repeat the proof of Theorem 2(iii) with $U$ in place of $T^{\mathrm{LE}}$ and the haplotype frequencies $y$ in place of $\pi$. That proof used three properties. First, every orbit converges to an equilibrium: here this is part (i). Second, the points at which the determinant of the derivative is zero form a null set: we show this below. Third, there are finitely many equilibria, and every equilibrium other than a monomorphism has a multiplier of modulus greater than one: here this is Proposition S11.3(b) and part (ii).

For the second property, fix one haplotype $g_0$. We use the frequencies $y_g$ with $g \neq g_0$ as coordinates; then $y_{g_0} = 1 - \sum_{g \neq g_0} y_g$. By the chain rule, $DU(y) = DR(S_w(y)) \circ DS_w(y)$, so $\det DU(y) = \det DR(S_w(y)) \det DS_w(y)$. The second factor is never zero, because $S_w$ is a smooth bijection with smooth inverse (Section S2). So $\det DU(y)$ is zero exactly when $\det DR$ is zero at the state $S_w(y)$. We first show that $\det DR$ is zero only on a null set $Z$, and then that the $y$ with $S_w(y) \in Z$ also form a null set.

The recombination map $R$ is a polynomial in $y$, so $\det DR$ is a polynomial. It is not identically zero, because it is positive at every vertex $e_g$. To see this, we use Proposition 5, which gives the multipliers of the generation map at $e_g$. The map $R$ does not involve the viabilities, and when all viabilities equal one the generation map is $R$ itself. So, by Proposition 5, the multipliers of $R$ at $e_g$ are the numbers $\kappa(\mathcal{D}(h))$, $h \neq g$. Here $\mathcal{D}(h)$ is the set of loci at which $h$ differs from $g$, and $\kappa(\mathcal{D}(h))$ is the probability that the alleles at these loci are transmitted together (Section S2). Each of these numbers is at least $c_\emptyset > 0$, the probability that the whole haplotype comes from one parent. The determinant $\det DR(e_g)$ is the product of the multipliers, so it is positive.

Since $\det DR$ is a polynomial that is not identically zero, the set $Z$ of states at which it is zero is null (Fact S3.8(e)). The $y$ with $S_w(y) \in Z$ form the set $S_w^{-1}(Z)$, which is null because the smooth map $S_w^{-1}$ maps null sets to null sets (Fact S3.8(b)). So $\det DU$ is zero only on a null set.

So, as in Theorem 2(iii), the initial states whose orbits converge to an equilibrium with a multiplier of modulus greater than one form a null set (Lemma S10.4). Almost every orbit therefore converges to an equilibrium without such multipliers, which by (ii) is a monomorphism. $\square$

### S12 Attainable haplotypes

**Statement.** The main text states: (a) under linkage equilibrium with viabilities satisfying **(G)** (Definition S10.1), the stable monomorphisms are exactly the strict local peaks of the fitness landscape, and almost every population fixes a strict local peak whose fitness exceeds its initial mean fitness; (b) under weak selection, with the assumptions of Theorem 3, the stable monomorphisms are again exactly the strict local peaks of the fitness landscape, because $w_g > w_h$ when $s_g > s_h$, and almost every population fixes one of them. In both cases, if there is a single strict local peak, almost every population fixes the fittest haplotype. Recall that $g$ is a strict local peak if $w_g > w_h$ for every neighbor $h$, a haplotype that differs from $g$ at exactly one locus (Section S2).

**Idea.** By Theorems 2 and 3, almost every population converges to a monomorphism without multipliers of modulus greater than one. It remains to compute the multipliers at a monomorphism $g$ and to see when all of them are below one.

*Proof of (a). Multipliers at a monomorphism under linkage equilibrium.* Let $g$ be a haplotype, and let $\pi^g$ be the monomorphism in which only $g$ is present, that is, $\pi^g_{\ell g_\ell} = 1$ at every locus $\ell$. Near $\pi^g$, we use the frequencies $\pi_{\ell b}$ of the alleles $b \neq g_\ell$ as coordinates. The frequency of $g_\ell$ is then $\pi_{\ell g_\ell} = 1 - \sum_{b \neq g_\ell} \pi_{\ell b}$. All of them are zero at $\pi^g$. By the product rule, the derivative of $T^{\mathrm{LE}}_{\ell b} = \pi_{\ell b} \dfrac{\bar{w}_\ell(b)}{\bar{w}}$ with respect to a coordinate $\pi_{mc}$ is

$$\left. \frac{\partial T^{\mathrm{LE}}_{\ell b}}{\partial \pi_{mc}} \right|_{\pi = \pi^g} = \left. \left( \frac{\partial \pi_{\ell b}}{\partial \pi_{mc}} \frac{\bar{w}_\ell(b)}{\bar{w}} + \pi_{\ell b} \frac{\partial}{\partial \pi_{mc}} \frac{\bar{w}_\ell(b)}{\bar{w}} \right) \right|_{\pi = \pi^g} = \left. \frac{\partial \pi_{\ell b}}{\partial \pi_{mc}} \frac{\bar{w}_\ell(b)}{\bar{w}} \right|_{\pi = \pi^g},$$

because $\pi_{\ell b} = 0$ at $\pi^g$. Here $\dfrac{\partial \pi_{\ell b}}{\partial \pi_{mc}}$ is one if $(m, c) = (\ell, b)$ and zero otherwise. So the matrix of these derivatives is diagonal, and its diagonal entries, the multipliers, are the values of $\dfrac{\bar{w}_\ell(b)}{\bar{w}}$ at $\pi^g$.

We compute these values. Let $h$ be the neighbor of $g$ that carries $b$ at locus $\ell$. At $\pi^g$, the product $\prod_m \pi_{m g'_m}$ is one for $g' = g$ and zero otherwise, and $\prod_{m \neq \ell} \pi_{m g'_m}$ is one for the $g'$ that agree with $g$ outside locus $\ell$ and zero otherwise. So, by equations (S2) and (S11),

$$\bar{w}\big|_{\pi = \pi^g} = \sum_{g'} w_{g'} \prod_m \pi^g_{m g'_m} = w_g, \qquad \bar{w}_\ell(b)\big|_{\pi = \pi^g} = \sum_{g' :\, g'_\ell = b} w_{g'} \prod_{m \neq \ell} \pi^g_{m g'_m} = w_h.$$

So the multipliers at $\pi^g$ are the ratios $\dfrac{w_h}{w_g}$, one for each neighbor $h$ of $g$.

*Stable monomorphisms.* If $g$ is a strict local peak, every multiplier is less than one, so $\pi^g$ is a sink, which is stable (Fact S3.13). If $g$ is not a strict local peak, some neighbor has $w_h \geq w_g$. By **(G)**(a), $w_h \neq w_g$, so $w_h > w_g$. Then $\pi^g$ has the multiplier $\dfrac{w_h}{w_g} > 1$ and is unstable (Fact S3.13). So the stable monomorphisms are exactly the strict local peaks.

*Almost every population fixes at a strict local peak.* Let $\pi_0$ be the initial state and $\pi_t$ the state in generation $t$. By the proof of Theorem 2(iii), for almost every $\pi_0$ the orbit converges to a monomorphism without multipliers of modulus greater than one. By the previous step, this monomorphism is $\pi^g$ for a strict local peak $g$.

*The peak is fitter than the initial mean fitness.* Suppose that $\pi_0$ is not an equilibrium. Mean fitness then increases strictly in the first generation and does not decrease afterwards (Fact S3.11). Since $\bar{w}$ is continuous and $\pi_t \to \pi^g$,

$$\bar{w}(\pi_0) < \bar{w}(\pi_1) \leq \lim_{t \to \infty} \bar{w}(\pi_t) = \bar{w}(\pi^g) = w_g.$$

So the peak reached is fitter than the initial mean fitness.

*A single peak.* The fittest haplotype is a strict local peak, because by **(G)**(a) its neighbors are strictly less fit. So if there is only one strict local peak, it is the fittest haplotype, and almost every population fixes it. □

*Proof of (b). Multipliers at a monomorphism under weak selection.* Let $g$ be a haplotype and $e_g$ the monomorphism in which only $g$ is present. Recall that $\mathcal{D}(h)$ is the set of loci at which $h$ differs from $g$, and $\kappa(\mathcal{D})$ the probability that the alleles at the loci in $\mathcal{D}$ are transmitted together (Section S2). By Proposition 5, the multipliers of the generation map at $e_g$ are

$$\frac{1+\varepsilon s_h}{1+\varepsilon s_g} \quad \text{for the neighbors } h \text{ of } g, \qquad \kappa(\mathcal{D}(h))\,\frac{1+\varepsilon s_h}{1+\varepsilon s_g} \quad \text{for the other } h \neq g.$$

The two census conventions have the same multipliers (Section S2), so these are also the multipliers of $U$.

*The multipliers of the second kind are below one.* Let $h$ differ from $g$ at two or more loci. By assumption, recombination separates some pair of these loci with positive probability, so $\kappa(\mathcal{D}(h)) < 1$. As $\varepsilon \to 0$, the ratio $\dfrac{1+\varepsilon s_h}{1+\varepsilon s_g}$ tends to one. So $\kappa(\mathcal{D}(h))\dfrac{1+\varepsilon s_h}{1+\varepsilon s_g} < 1$ for $\varepsilon$ small enough. There are finitely many pairs $g, h$, so one bound on $\varepsilon$ works for all of them. In words: under weak selection, a haplotype that differs from $g$ at several loci is broken up by recombination faster than selection can favor it.

*Stable monomorphisms.* For a neighbor $h$, the multiplier $\dfrac{1+\varepsilon s_h}{1+\varepsilon s_g}$ is less than one exactly when $s_h < s_g$. So, if $g$ is a strict local peak of $s$, every multiplier at $e_g$ is less than one, and $e_g$ is stable (Fact S3.13). If $g$ is not, some neighbor has $s_h \geq s_g$. By Lemma S11.2, $s_h \neq s_g$, so $s_h > s_g$. Then $e_g$ has a multiplier greater than one and is unstable (Fact S3.13).

*Almost every population fixes a strict local peak.* By the proof of Theorem 3(iii), almost every population converges to a monomorphism without multipliers of modulus greater than one. By the previous step, this monomorphism is $e_g$ for a strict local peak $g$ of $s$.

*A single peak.* As in (a), the haplotype with the largest $s$ is a strict local peak, because by Lemma S11.2 its neighbors have strictly smaller $s$. So if there is only one strict local peak, almost every population fixes this haplotype. □

### S13 Proof of Theorem 4

**Idea.** On every genetic background $g_{-\ell}$, compare the frequency of the haplotype carrying the dominated allele $b$ with that of the haplotype carrying $a$. Recombination mixes backgrounds but treats $a$ and $b$ symmetrically, so it cannot increase the largest of these ratios; selection multiplies every ratio by at most a fixed factor below one. Hence the largest ratio decays geometrically.

*Proof of Theorem 4.* For a haplotype $g$, write $g_{-\ell}$ for the combination of its alleles at the loci other than $\ell$, its background, and $(i, g_{-\ell})$ for the haplotype that carries allele $i$ at locus $\ell$ and has this background. Its viability is $w_{(i,g_{-\ell})}$, and for $p = (p_g)$ (Section S2) its frequency is $p_{(i,g_{-\ell})}$. Let allele $a$ dominate allele $b$ at locus $\ell$, that is, $w_{(a,g_{-\ell})} > w_{(b,g_{-\ell})}$ for every background $g_{-\ell}$, and suppose that the initial state $p_0$ has $(p_0)_{(a,g_{-\ell})} > 0$ for every $g_{-\ell}$. For a state $p$ with $p_{(a,g_{-\ell})} > 0$ for every $g_{-\ell}$, let

$$M(p) = \max_{g_{-\ell}} \frac{p_{(b,g_{-\ell})}}{p_{(a,g_{-\ell})}}, \qquad \theta = \max_{g_{-\ell}} \frac{w_{(b,g_{-\ell})}}{w_{(a,g_{-\ell})}} < 1.$$

*Recombination does not increase $M$.* Let $p$ be a state with $p_{(a,g_{-\ell})} > 0$ for every $g_{-\ell}$. Recall that $R(p)$ is the state after recombination, a vector with one entry $R(p)_g$ for each haplotype $g$ (Section S2). We show that $R(p)_{(b,g_{-\ell})} \leq M(p)\, R(p)_{(a,g_{-\ell})}$ for every background $g_{-\ell}$. In each decomposition $\{C, C^c\}$, let $C$ be the side that contains locus $\ell$. By equation (S1), the frequency of $(i, g_{-\ell})$ after recombination is

$$R(p)_{(i,g_{-\ell})} = \sum_{\{C,C^c\}} c_C\, p_C(i, g_{C\setminus\{\ell\}})\, p_{C^c}(g_{C^c}).$$

The offspring $(i, g_{-\ell})$ receives the loci of $C$ from one parent and those of $C^c$ from the other. The factor $p_{C^c}(g_{C^c})$ is the probability that the second parent carries the alleles of $g_{-\ell}$ at the loci of $C^c$; it does not depend on $i$. The factor $p_C(i, g_{C\setminus\{\ell\}})$ is the probability that the first parent carries $i$ at locus $\ell$ and the alleles of $g_{-\ell}$ at the other loci of $C$. At the loci of $C^c$, which it does not transmit, this parent can carry any combination $j$ of alleles. So its haplotype is $(i, g_{C\setminus\{\ell\}}, j)$, and

$$p_C(i, g_{C\setminus\{\ell\}}) = \sum_j p_{(i,g_{C\setminus\{\ell\}},j)}.$$

The background of the haplotype $(i, g_{C\setminus\{\ell\}}, j)$ is $(g_{C\setminus\{\ell\}}, j)$. By the definition of $M$, applied to this background,

$$p_{(b,g_{C\setminus\{\ell\}},j)} \leq M(p)\, p_{(a,g_{C\setminus\{\ell\}},j)}.$$

Summing over $j$ gives

$$p_C(b, g_{C\setminus\{\ell\}}) \leq M(p)\, p_C(a, g_{C\setminus\{\ell\}}).$$

Inserting this into the formula for $R(p)_{(b,g_{-\ell})}$ gives

$$R(p)_{(b,g_{-\ell})} \leq M(p) \sum_{\{C,C^c\}} c_C\, p_C(a, g_{C\setminus\{\ell\}})\, p_{C^c}(g_{C^c}) = M(p)\, R(p)_{(a,g_{-\ell})}.$$

Moreover $R(p)_{(a,g_{-\ell})} > 0$. Indeed, every factor $p_C(a, g_{C\setminus\{\ell\}})$ and $p_{C^c}(g_{C^c})$ is a sum that contains a positive frequency of a haplotype that carries $a$, and some $c_C$ is positive.

*Selection contracts $M$.* Let $y$ be a state with $y_{(a,g_{-\ell})} > 0$ for every $g_{-\ell}$. We show that $M(S_w(y)) \leq \theta M(y)$. Recall that selection takes $y$ to $S_w(y)_g = \dfrac{w_g y_g}{\langle w, y \rangle}$ (Section S2). In the ratio of two such frequencies the mean fitness $\langle w, y \rangle$ cancels:

$$\frac{S_w(y)_{(b,g_{-\ell})}}{S_w(y)_{(a,g_{-\ell})}} = \frac{w_{(b,g_{-\ell})}\, y_{(b,g_{-\ell})}}{w_{(a,g_{-\ell})}\, y_{(a,g_{-\ell})}} = \frac{w_{(b,g_{-\ell})}}{w_{(a,g_{-\ell})}} \cdot \frac{y_{(b,g_{-\ell})}}{y_{(a,g_{-\ell})}}.$$

Recall that $\theta = \max_{g_{-\ell}} \dfrac{w_{(b,g_{-\ell})}}{w_{(a,g_{-\ell})}} < 1$ is the largest ratio of the viabilities of $b$ and $a$ on a common background. So the first factor is at most $\theta$, and by the definition of $M$ the second is at most $M(y)$. So the ratio is at most $\theta M(y)$ for every $g_{-\ell}$, that is, $M(S_w(y)) \leq \theta M(y)$.

*$M$ decays geometrically.* Let $p$ be a state with $p_{(a,g_{-\ell})} > 0$ for every $g_{-\ell}$, and let $p' = S_w(R(p))$ be the next generation. By the first step, $R(p)_{(a,g_{-\ell})} > 0$ and $R(p)_{(b,g_{-\ell})} \leq M(p)\, R(p)_{(a,g_{-\ell})}$ for every $g_{-\ell}$. Dividing by $R(p)_{(a,g_{-\ell})}$ gives $\dfrac{R(p)_{(b,g_{-\ell})}}{R(p)_{(a,g_{-\ell})}} \leq M(p)$ for every $g_{-\ell}$. By the definition of $M$, applied to the state $R(p)$, the largest of these ratios is $M(R(p))$. So

$$M(R(p)) = \max_{g_{-\ell}} \frac{R(p)_{(b,g_{-\ell})}}{R(p)_{(a,g_{-\ell})}} \leq M(p).$$

Since $R(p)_{(a,g_{-\ell})} > 0$ for every $g_{-\ell}$, the second step applies with $y = R(p)$. It gives the first inequality below, and $M(R(p)) \leq M(p)$ gives the second:

$$M(p') = M\big(S_w(R(p))\big) \leq \theta M(R(p)) \leq \theta M(p).$$

Moreover $p'_{(a,g_{-\ell})} > 0$ for every $g_{-\ell}$, because selection keeps positive frequencies positive. So $p'$ satisfies the same assumption as $p$, and the argument applies again in the next generation. Let $p_t$ be the state in generation $t$. Applying the argument in each of the first $t$ generations gives

$$M(p_t) \leq \theta M(p_{t-1}) \leq \theta^2 M(p_{t-2}) \leq \cdots \leq \theta^t M(p_0).$$

The frequency of allele $b$ at locus $\ell$ is $\sum_{g_{-\ell}} (p_t)_{(b,g_{-\ell})}$, and that of allele $a$ is $\sum_{g_{-\ell}} (p_t)_{(a,g_{-\ell})}$. The latter is at most one; it is less than one when other alleles are present at locus $\ell$. By the definition of $M$, $(p_t)_{(b,g_{-\ell})} \leq M(p_t)\, (p_t)_{(a,g_{-\ell})}$ for every $g_{-\ell}$, so

$$\sum_{g_{-\ell}} (p_t)_{(b,g_{-\ell})} \leq M(p_t) \sum_{g_{-\ell}} (p_t)_{(a,g_{-\ell})} \leq M(p_t) \leq \theta^t M(p_0),$$

so it tends to zero geometrically. $\square$

*Proof of the statement on dominating alleles at every locus.* Let $a^*_\ell$ dominate every other allele at locus $\ell$, and apply Theorem 4 to every pair $(a^*_\ell, b)$ with $b \neq a^*_\ell$. Let $M_{\ell b}$ and $\theta_{\ell b}$ be $M$ and $\theta$ for this pair. By Theorem 4, the frequency of allele $b$ at locus $\ell$ in generation $t$ is at most $\theta^t_{\ell b} M_{\ell b}(p_0)$.

We show that the haplotype $a^* = (a^*_1, \ldots, a^*_L)$ becomes fixed. As above, $(b, g_{-\ell})$ is the haplotype with $b$ at locus $\ell$ and background $g_{-\ell}$, so the frequency of allele $b$ at locus $\ell$ is $\sum_{g_{-\ell}} (p_t)_{(b,g_{-\ell})}$. Every other haplotype $g \neq a^*$ differs from $a^*$ at some locus $\ell$, that is, it carries an allele $b = g_\ell \neq a^*_\ell$ there. So $(p_t)_g$ is one of the terms in the frequency of this allele $b$ at locus $\ell$. Adding up these allele frequencies over all loci $\ell$ and all $b \neq a^*_\ell$ therefore counts every haplotype other than $a^*$ at least once, so

$$1 - (p_t)_{a^*} = \sum_{g \neq a^*} (p_t)_g \leq \sum_{\ell} \sum_{b \neq a^*_\ell} \sum_{g_{-\ell}} (p_t)_{(b,g_{-\ell})} \leq \sum_{\ell} \sum_{b \neq a^*_\ell} \theta^t_{\ell b} M_{\ell b}(p_0).$$

The right side tends to zero geometrically, so the frequency of $a^*$ tends to one. $\square$

### S14 A long-period oscillation at three loci

This section documents the numerical observation mentioned in the Discussion: the equilibrium of Table 1's example can lose stability to an oscillation. The oscillation has a period of about $10^4$ generations and is not proposed as a biologically relevant phenomenon. Nothing in this section is used elsewhere.

**Family.** Keep the equilibrium $p^*$ and $r_{12} = \frac{1}{100}$ of case (i) of the example, set $d = r_{12}r_{23}$ (no interference), and let $r_{23}$ vary. For each $r_{23}$, recompute the viabilities as $w_g = \dfrac{p_g^*}{R(p^*)_g}$, so that $p^*$ remains an equilibrium. Let $B$ be the derivative of the generation map at $p^*$, in the coordinates $p_0, \ldots, p_6$ with $p_7 = 1 - \sum_{i<7} p_i$: a $7 \times 7$ matrix whose eigenvalues are the multipliers of $p^*$. It depends on $r_{23}$, and its entries are rational when $r_{23}$ is.

**Exact crossing.** For rational $r_{23}$, the number of multipliers outside the unit circle can be counted exactly. By the formula in Fact S3.5(a), a multiplier $\mu$ has $|\mu| > 1$ exactly when $\dfrac{\mu - 1}{\mu + 1}$ has positive real part. So the count equals the number of eigenvalues with positive real part of the Cayley transform $(B - I)(B + I)^{-1}$. The Routh table of its characteristic polynomial counts these eigenvalues (Gantmacher, 1959). If the table has no zero entries, no eigenvalue has zero real part, so no multiplier lies on the unit circle. The number of real multipliers of modulus greater than one is counted exactly by Sturm sequences of $\det(\lambda I - B)$ on $(1, \infty)$ and $(-\infty, -1)$. In exact arithmetic:

| $r_{23}$ | 0.27 | 0.2986 | 0.2987 | 0.30 | 0.31 |
| --- | --- | --- | --- | --- | --- |
| Multipliers outside the unit circle | 0 | 0 | 2 | 2 | 2 |
| Real multipliers outside the unit circle | 0 | 0 | 0 | 0 | 0 |

So the equilibrium $p^*$ loses stability somewhere between $r_{23} = 0.2986$ and $0.2987$. The computation below locates a crossing by a pair of complex conjugate multipliers.

**Neimark–Sacker point.** Let $\mu$ be the multiplier of largest modulus, one of the complex pair. Bisection on $|\mu| - 1$, with $B$ and its eigenvalues computed in 60-digit arithmetic, gives $r_{23}^* = 0.298677315617727$, inside the exact interval above. There $B$ has the simple eigenvalues $e^{\pm i\theta}$ with $\theta = 5.77474287082 \times 10^{-4}$; the other five multipliers have moduli 0.99983, 0.97009, 0.69612, 0.68583, and 0.54660. The non-resonance conditions $e^{ik\theta} \neq 1$, $k = 1, \ldots, 4$, hold, and the pair crosses the unit circle with speed $\dfrac{d|\mu|}{dr_{23}} = 9.318 \times 10^{-4} > 0$.

**First Lyapunov coefficient.** Let $\zeta_1$ and $\zeta_2$ be eigenvectors with $B\zeta_1 = e^{i\theta}\zeta_1$, $B^\top\zeta_2 = e^{-i\theta}\zeta_2$, and $\langle \zeta_2, \zeta_1 \rangle = 1$, where $\langle u, v \rangle = \bar{u}^\top v$. Let $D^2T$ and $D^3T$ be the second and third derivatives of the generation map $T$ at $p^*$, in the same coordinates, as symmetric multilinear forms. The first Lyapunov coefficient of the Neimark–Sacker bifurcation is (Kuznetsov, 2004, Sect. 5.4)

$$
\begin{aligned}
l_1 = \tfrac{1}{2} \operatorname{Re}\Big\{ e^{-i\theta} \big[ &\langle \zeta_2, D^3T(\zeta_1, \zeta_1, \bar{\zeta}_1) \rangle + 2\langle \zeta_2, D^2T(\zeta_1, (I - B)^{-1} D^2T(\zeta_1, \bar{\zeta}_1)) \rangle \\
&+ \langle \zeta_2, D^2T(\bar{\zeta}_1, (e^{2i\theta} I - B)^{-1} D^2T(\zeta_1, \zeta_1)) \rangle \big] \Big\}.
\end{aligned}
$$

Evaluating $D^2T$ and $D^3T$ by central differences in 60- and 90-digit arithmetic gives $l_1 = -0.793301258683206$ at both precisions. The value of $l_1$ depends on how $\zeta_1$ is scaled; we used $\|\zeta_1\| = 1.15803$, and the amplitude prediction below uses the same scaling. Since $l_1 < 0$, the bifurcation is supercritical (Fact S3.16): for $r_{23}$ slightly above $r_{23}^*$, the equilibrium is unstable and is surrounded by an attracting invariant closed curve.

**Iterating the generation map.** Close to $r_{23}^*$, the amplitude of the curve agrees with the prediction $\sqrt{\dfrac{|\mu| - 1}{-l_1}}$ of Fact S3.16 to within 0.4%–3.4% for $|\mu| - 1$ between $10^{-8}$ and $1.5 \times 10^{-6}$. For $r_{23}$ between 0.302 and 0.337, the curve persists and all eight haplotypes remain present, with minimum frequency at least $3.0 \times 10^{-5}$. The rotation number, the fraction of a full turn around the equilibrium completed per generation, increases from $9.25 \times 10^{-5}$ to $9.73 \times 10^{-5}$, so one turn takes 10,270–10,820 generations (Figure S2). At $r_{23} = 0.31$, populations started at distance $10^{-6}$, $10^{-3}$ or $10^{-2}$ from $p^*$, measured by $\max_g |\sqrt{p_g} - \sqrt{p_g^*}|$, all approached the same curve; populations started at distance 0.03 or more approached a monomorphism. In haploid Wright–Fisher simulations started on the curve at $r_{23} = 0.31$ (100 replicates, $3 \times 10^6$ generations), the oscillation persisted in 99% of replicates with $N = 10^9$, in all with $N \geq 10^{9.5}$, and in at most 4% with $N \leq 10^{8.5}$.

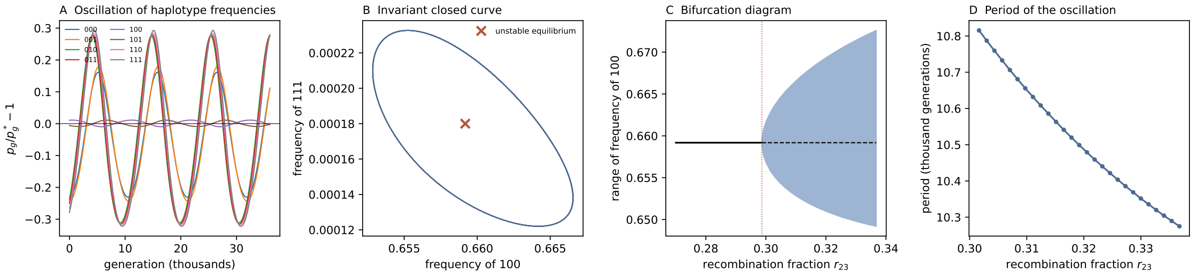


Figure S2: **The long-period oscillation.** (A) Haplotype frequencies relative to the unstable equilibrium on the attracting invariant curve, $r_{23} = 0.31$. (B) The curve projected on the frequencies of 100 and 111; the cross marks the unstable equilibrium. (C) Frequency of 100 at the equilibrium (solid, stable; dashed, unstable) and its range on the curve (shaded); the dotted line marks $r_{23}^*$. (D) Period, the inverse of the rotation number.
